# Glycogen and sucrose-cycle deletions in cyanobacteria shift photosynthetic constraint and production potential

**DOI:** 10.64898/2026.12.11.773175

**Authors:** Tomáš Zavřel, Jacob Sebesta, Hakyung Lee, Tomáš Zlámal, Terezie Danišová, Roman Sándor, Martin Černý, Miroslav Berka, Martin Lukeš, Rune Höper, Ralf Steuer, Jan Červený, Jianping Yu

## Abstract

Removing native carbon sinks is a common strategy for improving heterologous production in cyanobacteria, yet storage pathways and ATP-consuming futile cycles are rarely distinguished despite their different metabolic effects. Here, we compared wild-type *Synechocystis* sp. PCC 6803 with a glycogen-deficient strain (*ΔglgC*) and a strain lacking sucrose-phosphate synthase (*Δsps*). We evaluated growth rate, chlorophyll fluorescence, macromolecular composition, and proteomic and extracellular metabolite profiles across a light intensity range 35–300 µmol photons m^−2^ s^−1^. Both deletion strains accelerated growth under light limitation and both reduced growth under high light, however, activating different routes. The two strains differed in where photosynthesis was constrained: in *ΔglgC*, electron transfer from the plastoquinone pool towards the terminal PSI acceptors became progressively less efficient, whereas *Δsps* sustained electron transport at or above the WT level throughout the chain. *ΔglgC* exported TCA-cycle acids, reduced its PSII antenna, and lost growth steeply between 100 and 200 µmol photons m^−2^ s^−1^. *Δsps* did not export glycolysis or TCA-cycle metabolites, maintained high capacity of electron transport rate, and increased Flv1 abundance at the irradiance where growth began to decline. At intermediate light, metabolic reconstruction predicted distinct metabolic surpluses: carbon accumulation at TCA-cycle branch points in *ΔglgC*, and reducing-power accumulation at the PSI acceptor side in *Δsps*. Flux balance analysis (FBA) identified a stoichiometric advantage for *Δsps*, predicting a lower growth penalty for the production of 28 products simulated in all three backgrounds, consistent with an approximately 21% lower ATP demand for biomass synthesis in *Δsps*. This advantage did not demonstrate increased production capacity: carbon overflow in *ΔglgC* may provide additional carbon for product formation, but its use depends on whether the product pathway can access and consume it. Production backgrounds should therefore be selected according to product-specific metabolic requirements and operating irradiance, rather than assuming that removal of a native sink is inherently beneficial.

## 1. Introduction

Cyanobacteria can convert CO_2_ into chemical products using light as their energy source, yet reported yields remain far below what the photosynthetic apparatus could in principle supply. One explanation is sink limitation: photosynthesis operates below capacity because downstream metabolism cannot consume fixed carbon and the reducing power as rapidly as the light reactions supply them [1,2]. Heterologous carbon sinks can relieve this limitation by diverting carbon into products [2,3]. Alternatively, electron sinks can couple an oxidoreductase directly to the light reactions, bypassing the Calvin–Benson–Bassham (CBB) cycle [4]. Both strategies aim to increase product formation by redirecting photosynthetic activity, but neither establishes how native metabolism uses the fixed carbon and energy or which endogenous pathways an introduced product pathway must compete with.

Deleting competing native sinks is another common strategy for improving heterologous production [5]. However, native sinks differ in their metabolic functions and in the consequences of their removal. Storage pathways, including glycogen, polyhydroxybutyrate (PHB) and cyanophycin synthesis, consume resources to build reserves that can be used later, for example during nitrogen fixation at night [6]. By contrast, the sucrose and polyphosphate cycles can consume ATP through continuous synthesis and degradation without net accumulation of their products, thereby operating as futile cycles. For sucrose, this applies under non-saline conditions; under hyperosmotic stress, sucrose accumulates as a compatible solute and becomes a net carbon sink [7]. Removing a storage pathway therefore changes carbon partitioning and eliminates a reserve, whereas removing a futile cycle reduces ATP consumption without directly affecting storage capacity. These interventions have been compared directly only in terms of growth rate and cellular energy charge [5]; their effects on photosynthetic function and metabolic organisation across an irradiance gradient remain unresolved.

The two strategies can be experimentally compared in *Synechocystis* sp. PCC 6803 (*Synechocystis* hereafter), where glycogen synthesis and the sucrose cycle are interrupted by single gene deletions. Glycogen, synthesized from ADP-glucose by glucose-1-phosphate adenylyltransferase (GlgC), is the dominant carbon and energy store, and its degradation through the oxidative pentose-phosphate pathway restarts photosynthesis after darkness [8]. Cells lacking *glgC* cannot accumulate glycogen and instead secrete organic acids, such as 2-oxoglutarate (2-OG) and pyruvate, with amounts increasing with irradiance [9–11]. By contrast, under non-saline conditions, sucrose is synthesized by sucrose-phosphate synthase and degraded by invertase at a similar rate, creating an ATP-consuming cycle without net carbon accumulation [7]. Deletion of either gene has been reported to increase growth rate and cellular energy charge [5], indicating that both carbon and ATP no longer committed to either route can be used for biomass production.

The consequences of both deletions go beyond carbon partitioning, as photosynthetic electron transport must balance ATP and NADPH supply. Linear electron transport delivers ATP and NADPH in a ratio of approximately 1.28, below the 1.5 required by the CBB cycle and well below the ratio required for biomass synthesis. A contribution from cyclic or pseudo-cyclic electron flow is therefore necessary even during growth alone [12–14]. ATP consumption can consequently affect the energy and redox balance available for heterologous product formation; accordingly, the ATP:NADPH ratio has been identified as a determinant of attainable product flux in *Synechocystis* [15,16]. Engineering strategies illustrate the complexity of this balance. Deletion of the flavodiiron protein Flv3 redirects electrons from O_2_ towards sucrose, PHB and glycogen synthesis, but lowers photosynthetic capacity under fluctuating light [17–19], whereas engineering NADPH supply towards a heterologous reductase doubled its activity [20]. Stoichiometric modelling further suggests that strain designs combining growth with high product yield can benefit from a lower ATP:NADPH ratio in the electron supply, allowing product formation to consume excess reductant<u>s</u>. Under this scenario, moderately increased ATP turnover, for example through an ATP-consuming futile cycle, may be beneficial rather than something to eliminate [21]. Whether deleting an ATP-consuming cycle improves production therefore depends on the balance between photon supply, carbon partitioning and product-specific energetic requirements. This possibility has not been tested experimentally.

Both *ΔglgC* and *Δsps* have been characterized mainly in terms of growth and cellular energy status. Their responses to saturating and photoinhibitory irradiances, where excess absorbed light is more likely to exceed the capacity for its use, have not been compared. This matters for strain design, because a cell that absorbs more light than its metabolism can use must dissipate the surplus. Responses include changes in antenna size, state transitions, alternative electron flow (AEF), intracellular storage and metabolite excretion, each with different capacities and energetic consequences. Because *ΔglgC* cannot store surplus carbon whereas *Δsps* still can, the two strains should not rely on the same disposal routes. This raises three questions: which mechanisms accommodate excess light in each strain, and at what irradiance do they become insufficient; whether ATP-saving and carbon-releasing deletions favour different heterologous products; and whether the stoichiometric advantages of each background persist across the irradiance range that supports efficient production.

Here, we compared wild-type *Synechocystis* with *ΔglgC* and *Δsps* across limiting, saturating and inhibitory irradiances. We analyzed growth, pigment and macromolecular composition, chlorophyll fluorescence, quantitative proteomics and extracellular metabolites to determine how each deletion affects photosynthetic performance and metabolic constraints. These measurements were integrated with flux balance analysis of 29 candidate products, 28 of which can be formed in all three backgrounds, to compare their ATP, NADPH and photon requirements per unit of fixed carbon and to evaluate the two mutant backgrounds as production chassis. Together, these approaches distinguish the physiological consequences of removing a carbon-storage pathway from those of eliminating an ATP-consuming cycle and relate these consequences to product-specific stoichiometric requirements and the irradiance range in which each background remains viable.

## 2. Material and Methods

The experiments reported here were part of a single experimental series that also produced the data of the accompanying study, in which the WT and *ΔglgC* strains are reported in the context of ethylene production and *Δsps* is not included [22]. The two studies differ in question and in strain panel. The accompanying study includes the ethylene-forming enzyme (EFE)-expressing strain and the strain with attenuated glycogen synthesis. The present study compares the two native carbon sinks with each other in strains carrying no heterologous pathway and asks where each deletion shifts the photosynthetic constraint and what surplus it leaves; it therefore includes *Δsps* and omits the strains carrying *efe*. All WT and *ΔglgC* data shown here are the same biological replicates as in the accompanying study, acquired alongside the *Δsps* samples; the *Δsps* results are reported here for the first time. Because the two studies analyze different strain panels, the within-irradiance post-hoc groupings reported for WT and *ΔglgC* need not be identical.

### 2.1 Strains generation

This work was carried out with the use of glucose-tolerant wild type (WT) of *Synechocystis* sp. PCC 6803 and two single-deletion mutants described previously, one affecting native carbon storage and one the sucrose cycle. The glycogen-deficient strain (*ΔglgC*) was generated by deletion of the *glgC* locus (*slr1176*), encoding glucose-1-phosphate adenylyltransferase, resulting in a strain incapable of glycogen accumulation and carrying a gentamicin-resistance cassette [10]. The sucrose-deficient strain (*Δsps*) was generated by complete replacement of the sucrose-phosphate synthase (*sps*) coding region with a kanamycin-resistance cassette [5]. Both strains were maintained with the respective antibiotics at 50 µg mL^−1^. Genotypes were verified by colony PCR.

### 2.2 Cultivation and growth rate determination

The strains were cultivated photoautotrophically in BG-11 medium supplemented with 18.3 mM TES buffer and 100 mM sodium bicarbonate [23] in 250 mL Erlenmeyer flasks containing approximately 150 mL of culture, which were agitated at 150 rpm on a shaker placed inside a Percival growth chamber. The temperature was maintained at 30 °C, and the CO_2_ concentration in the atmosphere was set to 5% (v/v). Cultures were illuminated with warm-white fluorescent lamps at irradiances 35 or 100 µmol photons m^−2^ s^−1^ (referred to as low light hereafter), 200 µmol photons m^−2^ s^−1^ (intermediate light) and 300 µmol photons m^−2^ s^−1^ (high light). Prior to sampling, cultures were diluted to an optical density at 720 nm (OD_720_) of 0.02-0.05 and acclimated to the respective irradiance for 1-2 days. Growth was monitored by measuring the increase of OD_720_ in 96-well plates using a Tecan Infinite M2000 Pro microplate reader. Specific growth rates were calculated as the slope of ln(OD_720_) over time during exponential growth. The strains differ in cell volume and dry weight per cell (Supplementary Figure S1), so the same OD_720_ corresponded to different biomass concentrations. Although the relationship between OD_720_ and biomass concentration differs among strains, this does not affect the calculated specific growth rates. During exponential growth, OD_720_ is proportional to biomass concentration, and the strain-specific proportionality factor contributes only a constant offset to ln(OD_720_). Consequently, it does not affect the slope of ln(OD_720_) over time. OD_720_ was measured between 0.02 and 0.55, a range in which optical density scales linearly with biomass, and cultures were sampled in exponential growth only, so that cellular composition can be taken as constant at a given growth rate [24]. Quantities expressed per unit dry weight were calculated using dry weight determined gravimetrically for each strain and irradiance rather than estimated from OD_720_.

### 2.3 Chlorophyll fluorescence

Chlorophyll *a* fluorescence was measured using an AquaPen fluorometer (Photon Systems Instruments, Czechia). Three protocols were run consecutively for each sample: fast induction kinetics (OJIP), non-photochemical quenching (NPQ3), and rapid light curves (LC3). Common instrument settings were a measuring light at 630 nm, flash and saturating pulses at 50% intensity, with the latter corresponding to approximately 2 000 µmol photons m^−2^ s^−1^, and actinic light at 100 µmol photons m^−2^ s^−1^. All other parameters were kept at the factory-default settings. Before measurement, samples were diluted with fresh BG-11 to obtain a dark-adapted minimal fluorescence (F_O_) of 20 000-60 000 instrument units and subsequently dark-adapted for 15 min. During the NPQ3 and LC3 measurements, samples were continuously stirred at 300 rpm using a 5 × 3 mm magnetic stir bar. Rapid light curves comprised irradiance steps from 10 to 1 000 µmol photons m^−2^ s^−1^.

Maximum quantum yield of PSII photochemistry was taken from the saturating pulse applied to dark-acclimated cells as *F_v_/F_M_ = (F_M_ − F_O_) / F_M_*. Under actinic illumination, the relative electron transport rate (rETR) and non-photochemical quenching (NPQ) were calculated from the steady-state and maximal fluorescence yields reached after full acclimation according to Eq. 1-3 (designated Lss by the instrument software):

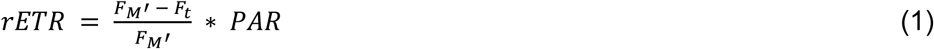

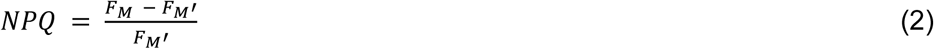

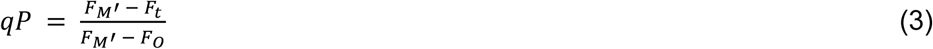

where F_O_ and F_M_ denote minimal and maximal fluorescence in the dark-acclimated state and F_t_ and F_M_′ their counterparts under actinic light, and PAR denotes photosynthetically active radiation. rETR as defined in Eq. 1 is a relative parameter and is not normalized to absorbed light, so comparisons of rETR, rETR_max_ and *α* between strains differing in pigment content and apparent PSII antenna size are indicative rather than quantitative. The extent and direction of state transitions were estimated from the relative shift in maximal fluorescence between the first saturating pulse after actinic light onset (L1) and the fully acclimated state (Lss) according to Eq. 4:

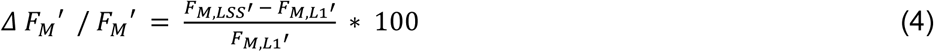

with positive values indicating a State 2→1 and negative values a State 1→2 transition. The parameter reports the change in maximal fluorescence during light acclimation and does not separate state transitions from other processes that lower F_M_′, including OCP-mediated quenching, so it is used here as a proxy rather than as a specific measure of phycobilisome redistribution. Rapid light curves were fitted with the photoinhibition-containing model of Platt [25], yielding the initial slope (α), the terminal slope (β), and the maximum realized relative electron transport rate (rETR_max_) [26]. Dark-acclimated OJIP transients were evaluated using the JIP-test, with the J and I steps fluorescence values recorded at 2 ms and 30 ms, respectively. The relative variable fluorescence at these steps (V_J_ and V_I_) and the initial slope of the fluorescence rise (M_0_) were calculated according to Eq. 5-7 [27]:

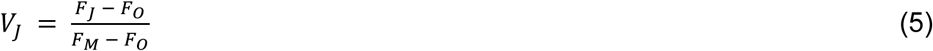

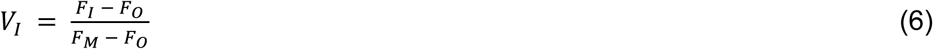

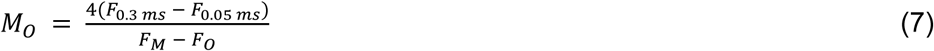

These parameters were used to calculate three successive efficiencies of electron transport according to Eq. 8-10: the maximum quantum yield of primary photochemistry (φP_0_), the efficiency of electron transfer from Q_A_⁻ to the plastoquinone pool (ψE_0_), and the efficiency of electron transfer from the plastoquinone pool to the terminal electron acceptors of PSI (δR_0_):

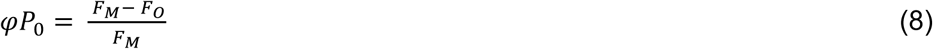

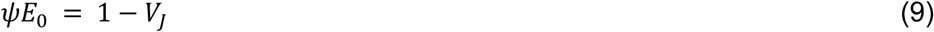

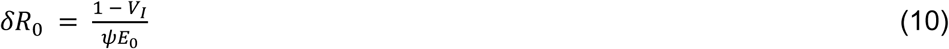

The apparent antenna size per active PSII reaction center (ABS/RC) was calculated according to Eq. 11:

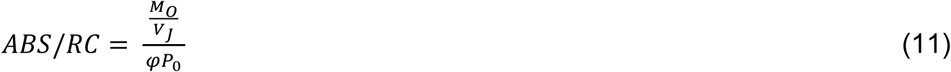

The parameter φP_0_ is formally equivalent to F_V_/F_M_; however, the two parameters are reported separately because they were derived from the OJIP and NPQ3 protocols, respectively. Raw fluorescence traces were processed with the analysis pipeline available at https://www.cyano.tools/ [28].

### 2.4 Pigments, cellular composition and cell parameters

Chlorophyll *a* and total carotenoids were extracted and quantified spectrophotometrically following previous protocol [29]. Pellets remaining after pigment extraction were assayed for storage polysaccharide by the phenol–sulfuric acid method [30] and are reported as glucose equivalents per unit dry weight. The assay quantifies total acid-hydrolysable carbohydrate rather than glycogen specifically, so a residual signal is detected in strains unable to synthesize glycogen. Biomass dry weight was obtained gravimetrically from lyophilized material, cell counting was performed using Cellometer Auto X4 counter (Nexcelom Bioscience), and cell volume was determined by Multisizer 4e Coulter Counter (Beckman Coulter) after fixation in 2% formaldehyde. Macromolecular composition was determined from the same lyophilized material by Fourier-transform infrared (FTIR) spectroscopy on a Nicolet iS10 instrument (Thermo Fisher Scientific), following established protocols [6,31]. Absorbance maxima near 1 735, 1 652 and 1 152 cm^−1^ were taken to report lipid, protein and carbohydrate, respectively. Absolute band amplitudes depend on the amount of material deposited on the measuring window, so all spectra were scaled to the protein (amide I) band, following the protocols cited above. The FTIR-derived lipid and carbohydrate signals are therefore expressed relative to protein and report changes in the composition of the biomass rather than absolute contents per cell or per unit dry weight. Acyl-chain length was inferred from the ratio of asymmetric CH_2_ to CH_3_ stretching amplitudes (approximately 2 925 and 2 960 cm^−1^) and the degree of unsaturation from the olefinic =C–H band near 3 010 cm^−1^.

### 2.5 Quantitative proteomics

Proteins were extracted from approximately 10 mg of lyophilized biomass following the procedure described previously [22,32]. The biomass was first washed with methyl *tert*-butyl ether/methanol (3:1, v/v), followed by phenol extraction in a buffer containing 2% (w/v) SDS, 30% (w/v) sucrose, 5% (v/v) β-mercaptoethanol, 5 mM EDTA, and 100 mM Tris-HCl (pH 8.0). Proteins were precipitated overnight at −20 °C using ice-cold methanolic ammonium acetate (100 mM), washed with 80% (v/v) acetone, and solubilized in 100 mM NH_4_HCO_3_ containing 8 M urea and 10 mM DTT. Aliquots containing 10 µg of protein were carbamidomethylated with iodoacetamide, diluted to 2 M urea, and digested overnight with trypsin. The resulting peptides were loaded onto EvoTips and separated on an Evosep One system using the 30-samples-per-day gradient on an EV1137 Performance column (Evosep Biosystems). The column was coupled to an Orbitrap Fusion Lumos Tribrid mass spectrometer equipped with a FAIMS Pro interface (Thermo Fisher Scientific), with data acquired at compensation voltages of −40 and −55 V. Tandem mass spectra were searched against the *Synechocystis* sp. PCC 6803 UniProt reference proteome (UP000001425, release 14 March 2026) supplemented with a common-contaminant database, using Proteome Discoverer 2.5 with the Sequest HT, MS Amanda 2.0, and MSFragger search algorithms [33,34]. Proteins were retained if supported by at least two unique peptides or by one unique peptide together with at least 10 peptides in total. Label-free quantification was performed in Proteome Discoverer (v2.5) using the Minora Feature Detector with match-between-runs enabled. Precursor-ion abundances were normalized across runs based on Total Peptide Amount. Protein abundances were calculated by summing the intensities of the top 3 most abundant peptides per protein. Missing values for undetected proteins were imputed post-analysis with a fixed constant of 0.01 prior to fold-change calculation, resulting in defined finite fold changes for one-sided detections. Four biological replicates per strain were analyzed at irradiances of 200 and 300 µmol photons m^−2^ s^−1^. Raw mass-spectrometry files and search results have been deposited in the ProteomeXchange Consortium via the PRIDE repository under accession number PXD076169 [35], together with proteomic dataset used in the accompanying study [22].

### 2.6 Extracellular overflow metabolites

Spent culture medium from cultures grown at irradiances of 100–300 µmol photons m^−2^ s^−1^ was analyzed for extracellularly released organic compounds using a Q Exactive GC Orbitrap GC-MS/MS system (Thermo Fisher Scientific) coupled to a Trace 1300 gas chromatograph (Thermo Fisher Scientific) equipped with a Zebron ZB-5MSplus GC column (Phenomenex; 30 m × 0.25 mm × 0.25 μm; 10 m guard column; [22]). Samples were taken during exponential growth rather than at a fixed time or density; because the strains grew at different rates, cultivation times varied between 24 and 66 h and OD_720_ at sampling between 0.1 and 0.5. The values are ratios to an internal standard and are not normalised to biomass, so they report relative differences between strains under this sampling regime rather than specific secretion rates. Ribitol was added to each sample as an internal standard at a final concentration of 0.1 ng µL^−1^. Aliquots of 50 µL were dried under vacuum and derivatized [36]. Derivatized extracts (0.4 µL) were injected in split mode (5:1) at 250 °C onto a Zebron ZB-5MSplus column, with helium as the carrier gas at a flow rate of 1.2 mL min^−1^. The oven temperature was initially held at 70 °C for 5 min, increased at 10 °C min^−1^ to 220 °C, then at 40 °C min^−1^ to 320 °C, and held for an additional 5 min. Compounds were ionized by electron impact at 70 eV and 50 µA. Peak detection was performed using Compound Discoverer 3.3 with a mass tolerance of 5 ppm, a total ion chromatogram intensity threshold of 25 000, and a signal-to-noise ratio threshold of 3. Compound identities were assigned by comparison with the NIST 2023, GC-Orbitrap, and in-house spectral libraries, requiring a spectral match score >90 and a retention-index deviation <0.5%. Identifications were further inspected in Skyline 19.1 [37] using extracted-ion chromatograms. Glucose was excluded from the analysis because it co-eluted with constituents of the culture medium. Unresolved carbohydrate-like features that could not be confidently assigned to a single molecular structure were grouped and reported collectively.

### 2.7 Flux Balance Analysis (FBA) of *Synechocystis* metabolism

Flux balance analysis (FBA) was based on the genome-scale reconstruction iRH783 of *Synechocystis* [14]. Invertase (SUCR) was made irreversible to prevent sucrose formation in the absence of sucrose-phosphate synthase, and heterologous reactions were added for products not formed by the native network (Supplementary Table S2). For ethylene, the two 2-oxoglutarate-dependent reactions of EFE were represented by a single lumped reaction using the 7:3 partition ratio measured for the wild-type enzyme [38], with arginine and its products recycled through the native network, as in the accompanying study [22]. Bicarbonate uptake was restricted to the sodium-dependent transporters by deleting BCT1 (*BCT1_syn*), a high-affinity system induced under inorganic-carbon limitation but not expressed at the CO_2_ concentration used here [39]. The solution permitting both transporters is provided in Supplementary Table S3 and differs only for D-lactate, ethanol, laurate and 3-hydroxypropionate. Two auxiliary boundary reactions were required: a phosphate source, because 3-phosphoglycerate is reported as a reference product and carries phosphate out of the network, and a source of the cyanophycin precursor. Both are listed in Supplementary Table S2 The biomass equation and growth-associated maintenance were retained unchanged from Höper et al. (2024), without additional non-growth-associated maintenance, photodamage or photorespiration terms.

Biosynthetic costs (Table 1) were calculated by constraining each product demand reaction to 1 mmol gDW^−1^ h^−1^ and minimizing photon uptake. ATP production was calculated as the sum of the ATP synthase fluxes (*ATPSu*, *ATPS4rpp_1*). Reductant demand was expressed as NAD(P)H equivalents of two electrons, calculated from net O_2_ release (four electrons per O_2_, counting only electrons retained in the product) or from water oxidation (*PR0043*), which additionally includes electrons returned to O_2_ and O_2_ consumed by oxygenases. NADPH reduction at ferredoxin:NADP^+^ oxidoreductase (FNR) was reported as a range obtained by flux variability analysis at 100% of the photon optimum without constraining the total flux sum, since reduced ferredoxin and other carriers can replace NADPH in several reactions.

**Table 1.** Biosynthetic cost and simulated growth penalty of 29 products in *Synechocystis* sp. PCC 6803 predicted by flux balance analysis [14]. Product costs were obtained with a product demand reaction (1 mmol gDW^−1^ h⁻¹) without biomass formation, minimizing photon uptake and without the ATP-dependent bicarbonate transporter BCT1. The costs of product synthesis are therefore strain-independent and are given per mol of product C unless stated otherwise. Glycogen and 3-phosphoglycerate (3-PG), the common precursor of all products, and serve as references. ATP represents the ATP synthase flux; since ATP is regenerated within the cell, both net and gross values are identical. Organic acids are given as free acids, and glycogen, PHB and cyanophycin as repeat units. Branch node: the last metabolite shared with native metabolism (routes in Supplementary Table S2). ^a^Growth without production, per mol CO_2_ fixed, at 200 µmol photons m^−2^ s^−1^. ^b^In NAD(P)H equivalents (2 e^−^). Net: from net O_2_ release, counting only electrons required for the product; gross: from water oxidation, additionally including electrons returned to O_2_ and O_2_ consumed by oxygenases. ^c^Share of net reductant supplied by ferredoxin (Fd) to Fd-dependent enzymes without passing through NADPH, as a range over alternative optimal solutions; it reflects freedom within the model, not biological variability. ^d^ATP − 1.29 × net reductant, where 1.29 mol ATP per NAD(P)H-eq is supplied by linear electron flow. Positive values must be covered by cyclic, pseudocyclic or respiratory flow; negative values denote an ATP surplus that growth or maintenance must consume. ^e^Biomass rows per mol C fixed. H_2_ carries no carbon, so the per-carbon columns do not apply. Values for *ΔglgC* and for 100 µmol photons m^−2^ s^−1^ are in Supplementary Table S4, NADPH formed by FNR and photon costs in Supplementary Table S2, yields and carbon partitioning in Fig. 8. –, not applicable or not producible. Abbreviations: ACP, acyl carrier protein; DHAP, dihydroxyacetone phosphate; DMAPP, dimethylallyl diphosphate; Fd, ferredoxin; FNR, ferredoxin:NADP⁺ oxidoreductase; FPP, farnesyl diphosphate; G1P, glucose-1-phosphate; GABA, γ-aminobutyric acid; Glu, glutamate; GPP, geranyl diphosphate; Hexose-P, hexose phosphate; L-Arg, L-arginine; OAA, oxaloacetate; Phe, phenylalanine; SSA, succinic semialdehyde; Tyr, tyrosine; 2-OG, 2-oxoglutarate.

| **Product** | **Branch node** | **C atoms** | **Cost of synthesis (host-independent)** |  |  |  |  |  | **Growth penalty (%)** |  |
|  |  |  | **ATP** | **Reductant demand** |  | **ATP : net reductant** | **Fd-supplied reductant<sup>c</sup> (min–max)** | **Extra ATP beyond linear flow<sup>d</sup>** | **WT** | **Δsps** |
|  |  |  |  | **Net** | **Gross** |  |  |  |  |  |
|  |  |  | (mol mol C<sup>−1</sup>) | (mol mol C<sup>−1</sup>)<sup>b</sup> |  | (mol mol<sup>−1</sup>) | (% of net) | (mol mol product<sup>−1</sup>)<sup>e</sup> |  |  |
|---|---|---|---|---|---|---|---|---|---|---|
| *Biomass (no production)<sup>a</sup>* |  |  |  |  |  |  |  |  |  |  |
| WT |  |  | 5.8 | 3 | – | 2 | 0–27 | 2 | – | – |
| ΔglgC |  |  | 5.8 | 3 | – | 1.9 | 0–29 | 1.9 | – | – |
| Δsps |  |  | 4.6 | 3 | – | 1.6 | 13–27 | 0.8 | – | – |
| *Reference metabolites (storage product and common precursor)* |  |  |  |  |  |  |  |  |  |  |
| Glycogen | G1P | 6 | 3 | 2 | 2.1 | 1.5 | 0 | 2.6 | 36 | 33 |
| 3-Phospho-D-glycerate (3-PG) | – | 3 | 2.7 | 1.7 | 2 | 1.6 | 0 | 1.6 | 31 | 28 |
| *Triose-phosphate-derived products* |  |  |  |  |  |  |  |  |  |  |
| Glycerol | DHAP | 3 | 2.7 | 2.3 | 2.3 | 1.1 | 0–14 | −1.0 | 38 | 34 |
| 1,2-Propanediol | DHAP | 3 | 3 | 2.7 | 2.7 | 1.1 | 0–41 | −1.3 | 40 | 37 |
| *Hexose-phosphate-derived products* |  |  |  |  |  |  |  |  |  |  |
| Sucrose | Hexose-P | 12 | 3 | 2 | 2.3 | 1.5 | 0 | 5.1 | 35 |  |
| Glucosylglycerol | Hexose-P | 9 | 3 | 2.1 | 2.1 | 1.4 | 0 | 2.6 | 37 | 34 |
| *Shikimate-derived products* |  |  |  |  |  |  |  |  |  |  |
| p-Coumaric acid | Tyr | 9 | 3.2 | 2.1 | 2.4 | 1.5 | 0 | 4.6 | 39 | 35 |
| 2-Phenylethanol | Phe | 8 | 3.6 | 2.5 | 2.7 | 1.5 | 0 | 3.3 | 45 | 40 |
| *Pyruvate-derived products* |  |  |  |  |  |  |  |  |  |  |
| Pyruvate | Pyruvate | 3 | 2.3 | 1.7 | 1.8 | 1.4 | 0 | 0.6 | 30 | 27 |
| D-Lactate | Pyruvate | 3 | 2.3 | 2 | 2 | 1.2 | 0–12 | −0.7 | 33 | 30 |
| Ethanol | Pyruvate | 2 | 3 | 3 | 3 | 1 | 0–45 | −1.7 | 44 | 42 |
| Isobutanol | 2-Ketoisovalerate | 4 | 3.5 | 3 | 3 | 1.2 | 0–12 | −1.4 | 49 | 44 |
| 3-Methyl-1-butanol | 2-Ketoisocaproate | 5 | 4 | 3 | 3 | 1.3 | 0 | 0.7 | 52 | 47 |
| *Acetyl-CoA-derived products* |  |  |  |  |  |  |  |  |  |  |
| Free fatty acid C12 (laurate) | Acetyl-CoA | 12 | 3.4 | 2.8 | 2.8 | 1.2 | 0–8 | −2.7 | 47 | 43 |
| Alkane C15 (pentadecane) | Acyl-ACP | 15 | 3.7 | 3.1 | 3.2 | 1.2 | 0–8 | −4.1 | 53 | 48 |
| Fatty alcohol C16 (hexadecanol) | Acyl-ACP | 16 | 3.5 | 3 | 3 | 1.2 | 0–12 | −5.7 | 49 | 44 |
| Polyhydroxybutyrate (PHB) | Acetyl-CoA | 4 | 3 | 2.3 | 2.3 | 1.3 | 0 | 0.4 | 39 | 35 |
| *Malonyl-CoA-derived products* |  |  |  |  |  |  |  |  |  |  |
| 3-Hydroxypropionate | Malonyl-CoA | 3 | 2.3 | 2 | 2 | 1.2 | 0–12 | −0.7 | 33 | 30 |
| *TCA-derived products* |  |  |  |  |  |  |  |  |  |  |
| Succinate | 2-OG / SSA | 4 | 3.5 | 1.8 | 2.1 | 2 | 0 | 5 | 36 | 33 |
| Citrate | Acetyl-CoA + OAA | 6 | 2.3 | 1.5 | 1.7 | 1.6 | 0 | 2.4 | 28 | 25 |
| 2-Oxoglutarate | 2-OG | 5 | 2.8 | 1.6 | 2 | 1.8 | 0 | 3.7 | 31 | 28 |
| Fumarate | OAA | 4 | 2 | 1.5 | 1.6 | 1.3 | 0 | 0.3 | 26 | 24 |
| Malate | OAA | 4 | 2 | 1.5 | 1.6 | 1.3 | 0 | 0.3 | 26 | 24 |
| *2-OG- and arginine-derived products* |  |  |  |  |  |  |  |  |  |  |
| Ethylene | 2-OG + L-Arg | 2 | 9.1 | 3 | 6.3 | 3 | 0 | 10.6 | 93 | 84 |
| Cyanophycin | 2-OG + OAA | 10 | 3.8 | 3.7 | 3.7 | 1 | 51–94 | −9.6 | 56 | 54 |
| *Terpenoid (MEP pathway) products* |  |  |  |  |  |  |  |  |  |  |
| Isoprene | DMAPP | 5 | 3.4 | 2.8 | 2.8 | 1.2 | 7–14 | −1.0 | 47 | 42 |
| Limonene | GPP | 10 | 3.4 | 2.8 | 2.8 | 1.2 | 7–14 | −2.0 | 47 | 42 |
| Bisabolene (C15) | FPP | 15 | 3.4 | 2.8 | 2.8 | 1.2 | 7–14 | −3.0 | 47 | 42 |
| *Amino-acid-derived products* |  |  |  |  |  |  |  |  |  |  |
| GABA | Glu | 4 | 3.8 | 3.3 | 3.3 | 1.2 | 23–46 | −1.7 | 53 | 48 |
| *Reductant sink (no carbon demand)* |  |  |  |  |  |  |  |  |  |  |
| H<sub>2</sub> | Reduced Fd / NADPH | 0 |  |  |  | 0.9 |  | −0.4 | 11 | 10 |

For strain comparison, photon uptake was fixed at the values reproducing the measured growth rates of *Δsps*: 24.452 and 26.070 mmol gDW^−1^ h^−1^ at 100 and 200 µmol photons m^−2^ s^−1^, respectively. Sucrose cycling in WT and *ΔglgC* was represented by a fixed sucrose-phosphate synthase flux of 1.1 mmol gDW^−1^ h^−1^, fitted to the WT growth rate at 100 µmol photons m^−2^ s^−1^ and applied unchanged at 200 µmol photons m^−2^ s^−1^, where refitting was not possible because *Δsps* grew more slowly than WT. Sensitivity to this fitted value was assessed by varying the flux between zero and twice its initial value (Supplementary Figure S8). *Δsps* was simulated by deleting *sps* and setting this flux to zero, whereas *ΔglgC* was simulated by deleting *glgC* and removing glycogen from the biomass composition (10.4%), with the remaining components rescaled. The latter deletion also prevents glucosylglycerol formation because its synthesis requires ADP-glucose.

Growth was maximized without and with a fixed production flux of 1 mmol C gDW^−1^ h^−1^ (1 mmol gDW^−1^ h^−1^ for H_2_). ATP synthase flux, net O_2_ release, the FNR range and net CO_2_ uptake were recorded, and ATP and reductant demands per mole of fixed carbon were calculated relative to net CO_2_ uptake. The photon cost of each product was determined by fixing growth at the rate reached during production, removing the production constraint, re-minimizing photon uptake and calculating the difference between the two photon requirements. No constraint was imposed on the cellular ATP:reductant ratio.

All simulations were performed in COBRApy 0.31.1 using the GLPK solver. The base reconstruction is available at https://github.com/krotlkpt/syn6803, and the modified model, constraints and scripts generating respective tables and figures are available at https://github.com/krotlkpt/D_sps_FBA (DOI: 10.5281/zenodo.24689245). The accompanying study [22] used the same reconstruction and flux-variability treatment of alternative optima; both studies predict a requirement of 44 mol photons per mol ethylene. They differ in the reporting of reductant (net O_2_-derived electron pairs here versus NADPH formation at FNR), inclusion of the ATP-dependent bicarbonate transporter, and photon uptake constraint (measured *Δsps* versus WT growth). The accompanying study additionally imposed a cofactor-matching criterion not used here.

### 2.8 Statistical analysis

Physiological and fluorescence data were analyzed in R v4.5.2 (α = 0.05). The independent biological unit throughout was the individual culture, with three to four biological replicates per strain and irradiance as stated in the figure legends; technical and within-recording measurements were never treated as biological replicates. Statistical comparisons were restricted to differences between strains within each irradiance, as the study focused on strain performance under identical cultivation conditions rather than on differences between irradiances. For each response variable, a model including strain, irradiance and their interaction was fitted to the complete dataset, and strain differences at individual irradiances were assessed using simple-effects contrasts derived from these models, allowing residual variance to be estimated across all irradiance conditions rather than separately within each one. Parameters derived from multi-point instrument recordings (LC3, NPQ3 and OJIP) combine many individual measurements per replicate and were therefore treated as approximately normally distributed; these were analyzed by ANOVA followed by Tukey-adjusted pairwise comparisons between strains within each irradiance. The remaining variables were analyzed by aligned rank transform (ART) ANOVA using ARTool [40,41],, followed by pairwise ART-C contrasts [42] with Holm correction. Compact letter displays reported in the figures refer to within-irradiance comparisons throughout; omnibus main and interaction effects were not interpreted, as the corresponding comparisons were outside the scope of the study. Extracellular metabolites and protein-group log_2_ fold changes were compared separately at each irradiance using Kruskal–Wallis tests followed by Dunn’s post-hoc tests with Benjamini–Hochberg (BH) correction. Principal component analysis of the proteome was performed on label-free intensities of the proteins quantified in every retained sample. Intensities were log_2_-transformed, centered and scaled protein-wise to unit variance (autoscaling), so that each protein contributes equally regardless of its abundance, and the resulting matrix was decomposed by singular value decomposition. The two irradiances were analyzed jointly, so the variance explained by each component refers to the whole dataset.

## 3. Results

### 3.1 Both carbon-sink deletions accelerate growth under light limitation but reveal strain-specific constraints under high light

The three tested strains were cultivated across an irradiance range of 35–300 µmol photons m^−2^ s^−1^. At 35 µmol photons m^−2^ s^−1^, both deletion strains grew faster than WT by approximately 15-18%, although the differences were not significant (Fig. 1). At 100 µmol photons m^−2^ s^−1^, both deletion strains grew significantly faster than WT, by about 10–12%, consistent with the previously reported benefit attributed to ATP savings [5,22]. At 200 µmol photons m^−2^ s^−1^, *ΔglgC* already grew significantly slower than both WT and *Δsps*, by 13% and 9%, respectively. At 300 µmol photons m^−2^ s^−1^, both *ΔglgC* and *Δsps* grew slower compared to 200 µmol photons m^−2^ s^−1^ (by 53% and 24%, respectively), whereas WT grew about 10% faster; irradiances were not compared statistically, so these are descriptive differences.

**Fig. 1.**
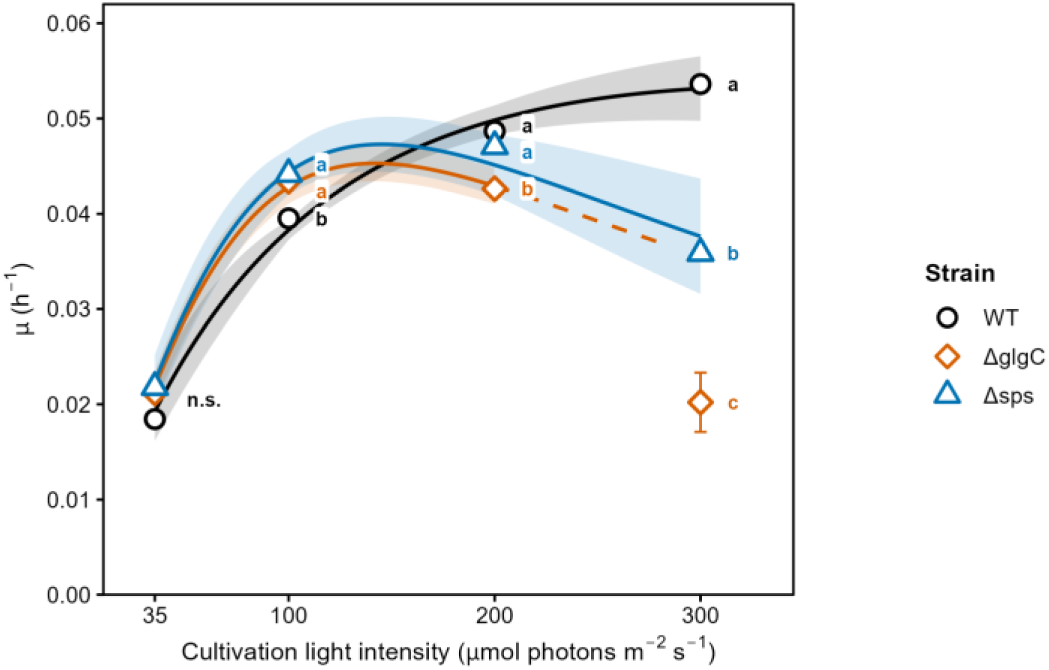
Specific growth rate of wild-type, *ΔglgC* and *Δsps* strains of *Synechocystis* sp. PCC 6803 cultivated under 35–300 µmol photons m^−2^ s^−1^. Growth-rate data were fitted with the Platt model [25] to obtain comparable light-response parameters across strains; the model does not reproduce the abrupt growth suppression observed in *ΔglgC* at the highest irradiance (dashed line). Symbols show mean values and ribbons the corresponding standard deviations. Letters indicate significant differences between strains within a single light intensity and do not test whether a difference between strains changes with irradiance; n.s., no significant pairwise differences at the indicated light intensity; n = 4.

Thus, the transition from growth advantage to growth penalty occurred between 100 and 200 µmol photons m^−2^ s^−1^ in *ΔglgC* but between 200 and 300 µmol photons m^−2^ s^−1^ in *Δsps*. This points to better light tolerance in *Δsps*. The two strains also differed in the shape of the photoinhibition growth rate decline. In *Δsps*, gradual growth rate decline above 200 µmol photons m^−2^ s^−1^ can be well described by conventional photoinhibition Platt model ([25]; Fig. 1, solid line). In *ΔglgC*, growth declined above 200 µmol photons m^−2^ s^−1^ much more steeply than predicted by the Platt model, which consequently failed to capture the strong growth suppression at 300 µmol photons m^−2^ s^−1^; however, with only four irradiances, a threshold response cannot be distinguished from a steep but continuous decline (Fig. 1, dashed line). The model was nevertheless applied to both strains to obtain comparable light-response parameters.

### 3.2 Glycogen removal drives extracellular carbon overflow, whereas sucrose removal favors intracellular carbon utilization

Carbohydrate partitioning between the intracellular and extracellular compartments clearly separated *Δsps* from *ΔglgC* (Fig. 2). Intracellular carbohydrate, determined by FTIR relative to cellular protein, increased progressively with irradiance in *Δsps* and was the highest of all strains at 300 µmol photons m^−2^ s^−1^ (Fig. 2A). Extracellular carbohydrate showed the inverse pattern: at the highest irradiance *ΔglgC* secreted significantly more than the other two strains, by approximately 2.3-2.8-fold (Fig. 2B). Published studies of *ΔglgC* mutants have described overflow of organic acids and amino acids but not carbohydrate-like compounds, so this phenotype appears not to have been described in this background, except the accompanying study [22]. The comparison is necessarily indirect, since both carbohydrates are non-specific and are quantified in relative units. Increased exopolysaccharide content has been described in a glycogen-deficient *Synechococcus elongatus* PCC 7942, however, that strain also expressed a heterologous ethanol pathway, so the contribution of the two interventions could not be separated [43]. The identical carbohydrate secretion patterns in *Δsps* and WT identify this phenomenon as specific to the loss of glycogen synthesis rather than to carbon-sink removal in general.

**Fig. 2.**
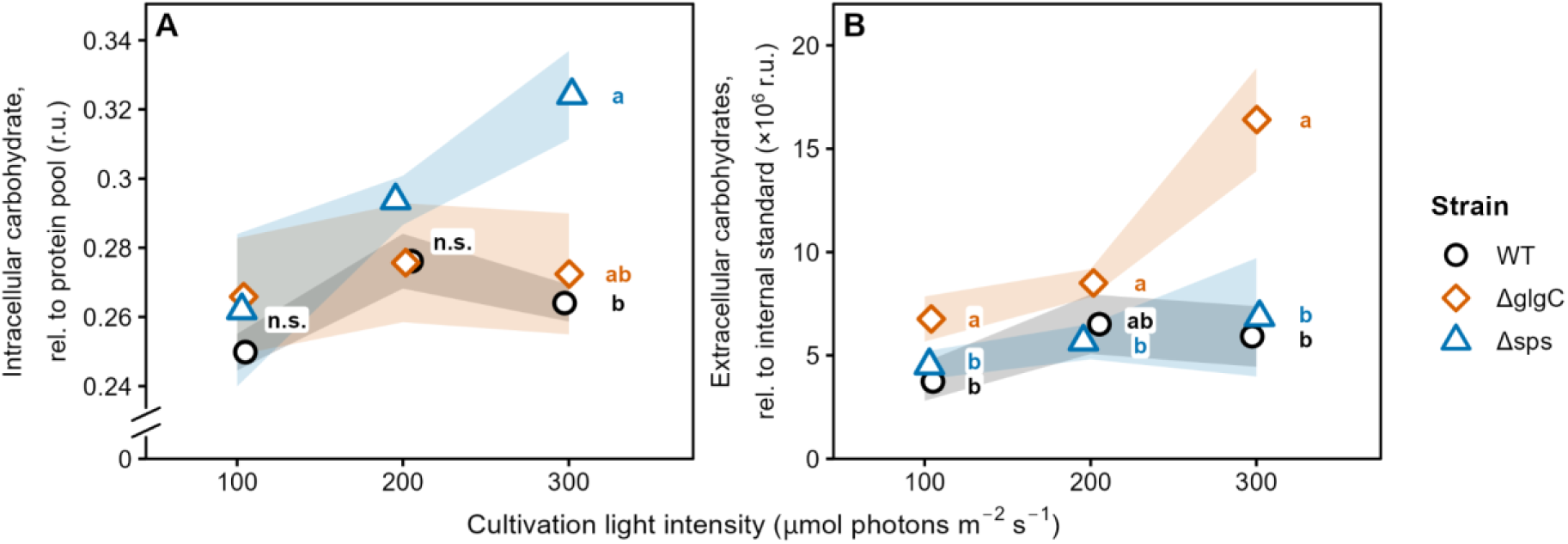
Intracellular and extracellular carbohydrate content of the three tested strains of *Synechocystis* sp. PCC 6803 cultivated at 100–300 µmol photons m^−2^ s^−1^. (A) Intracellular carbohydrate determined by FTIR spectroscopy from the band amplitude at approximately 1152 cm^−1^, expressed relative to total protein pool at approximately 1652 cm^−1^. (B) Extracellular carbohydrates in the cultivation medium, measured by GC-MS and expressed relative to the ribitol internal standard. The signal derives from compounds whose mass spectra were consistent with derivatized carbohydrates but could not be assigned to specific structures and is therefore reported collectively rather than for any identified sugar; glucose is not included, as it co-eluted with components of the cultivation medium. Symbols show mean values and ribbons the corresponding standard deviations. Letters indicate significant differences between strains within a single light intensity; n.s., no significant pairwise differences at the indicated light intensity; n = 3–4.

Secretion of organic acids followed the same pattern (Fig. 3). *ΔglgC* excreted succinate, fumarate, malate and 2-OG to a greater extent than both WT and *Δsps* at every irradiance. Pyruvate and citrate behaved differently. Pyruvate release was lowest in *ΔglgC* at 100 and 200 µmol photons m^−2^ s^−1^, where it was significantly below WT and *Δsps*, and increased only at 300 µmol photons m^−2^ s^−1^, where replicate variability was too large for the difference to be significant (Fig. 3A). Citrate behaved in the opposite way to all other acids: it was excreted the most in *Δsps* at 100 µmol photons m^−2^ s^−1^ (exceeding the WT level approximately 11-fold), and was decreasing at higher light intensities; irradiances were not compared statistically.

**Fig. 3.**
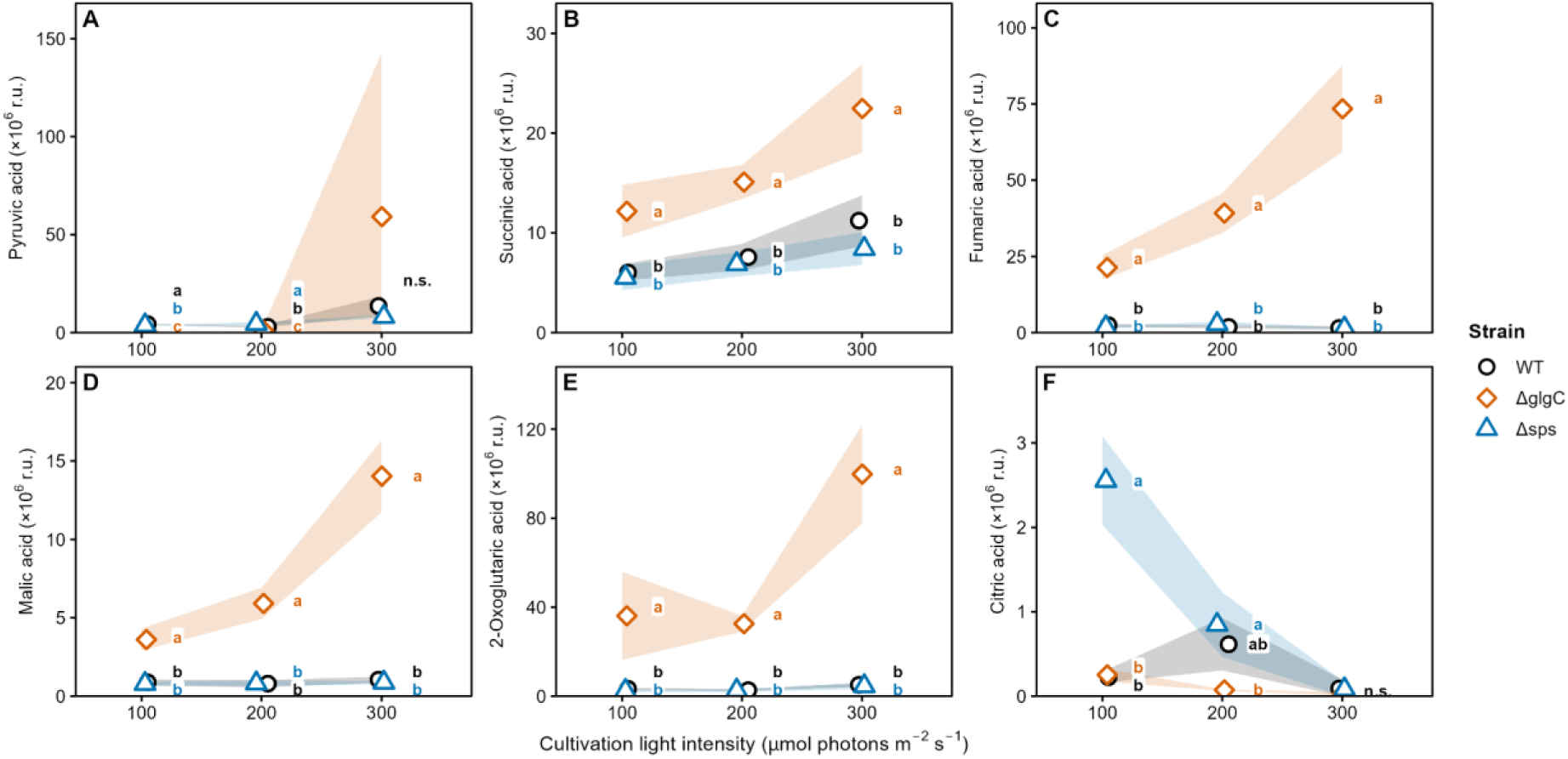
Organic acids detected in the cultivation medium of the three tested strains of *Synechocystis* sp. PCC 6803 cultivated at 100–300 µmol photons m^−2^ s^−1^. (A) pyruvic acid, (B) succinic acid, (C) fumaric acid, (D) malic acid, (E) 2-oxoglutaric acid and (F) citric acid. Values are expressed relative to ribitol as internal standard. Symbols show mean values and ribbons the corresponding standard deviations. Letters indicate significant differences between strains within a single light intensity; n.s., no significant pairwise differences at the indicated light intensity; n = 3–4. Note that the y-axis scale differs between panels.

The sucrose synthesis block in the *Δsps* strain was confirmed at the protein level: sucrose-phosphate synthase (SPS) was not detected in *Δsps*, whereas sucrose-phosphate phosphatase remained detectable, indicating that the pathway is interrupted at its committed step rather than dismantled (Supplementary Table S1). Carbon that would otherwise enter sucrose therefore remains available to competing routes, including storage polysaccharide. At 200 µmol photons m^−2^ s^−1^, the polysaccharide content of *Δsps* was lower than in WT on average but did not differ with significance and was about fivefold higher than in *ΔglgC* (Supplementary Figure S1). These values are glucose equivalents determined by a method that does not distinguish glycogen from other cellular polysaccharides and serve as qualitative confirmation of the intended phenotypes rather than as a quantification of glycogen content. Carbon that was neither exported nor converted into new cells accumulated within the existing cells: at 100 and 200 µmol photons m^−2^ s^−1^, *Δsps* was the heaviest and the densest of all strains, and it contained the highest amount of chlorophyll *a* at every irradiance (Supplementary Figure S1).

Interestingly, the polysaccharide pool in *Δsps*, which did not differ significantly from WT at 200 µmol photons m^−2^ s^−1^ (the only irradiance measured), is not explained by the abundance of glycogen-metabolizing enzymes. Alpha-1,4-glucan phosphorylase and glycogen synthase 2 were strongly reduced at 200 µmol photons m^−2^ s^−1^, in both *Δsps* and *ΔglgC*, and this downregulation largely disappeared at 300 µmol photons m^−2^ s^−1^ (Supplementary Table S1). The abundance of these enzymes therefore followed cultivation irradiance rather than the size of the glycogen pool. The polysaccharide pool was more likely set by the supply of substrate and by metabolite-level control of GlgC, the committed step of glycogen synthesis, which responds to 3-phosphoglycerate, inorganic phosphate and fructose-6-phosphate [5,44,45]. Because sucrose and glycogen synthesis draw on the same hexose-phosphate pool [5], removing sucrose synthesis could alter the substrate and effector concentrations at GlgC and sustain glycogen synthesis without any change in protein abundance [46,47]. These pools were not measured here. Glucosylglycerol synthase was unchanged in *Δsps* at both irradiances, so the compatible-solute route does not account for the carbon retained in polysaccharide (Supplementary Table S1).

The two deletions further differed from WT in lipid content and composition. Relative lipid content was significantly lower in both *ΔglgC* and *Δsps* compared to WT at 300 µmol photons m^−2^ s^−1^ (Supplementary Figure S1). On the other hand, the relative content of *cis* unsaturated bonds was higher than in WT in both deletion strains, and *ΔglgC* additionally showed the longest acyl chains of all strains at the highest irradiance (based on FTIR estimations; Supplementary Figure S1). Both strains therefore reduced their lipid pool while increasing its degree of unsaturation, and *ΔglgC* further altered fatty acid chain length.

The two deletions therefore differ in the fate of surplus carbon. *ΔglgC*, which cannot synthesize glycogen, releases carbon to the medium, whereas *Δsps*, in which glycogen synthesis is intact, retains carbon in the cells. Despite this difference, both deletions altered cell composition in a similar way at the highest irradiance, with lower relative lipid content, a higher degree of lipid unsaturation and larger cells than WT. The following sections examine how these differences in carbon handling are interconnected with photosynthetic capacity and electron transport.

### 3.3 *Δsps* keeps greater photosynthetic capacity than *ΔglgC* across the light gradient

*Δsps* sustained electron transport over a wider range of irradiances before reaching saturation, whereas *ΔglgC* had a lower capacity for maximum electron transport. rETR_max_, derived from rapid light curves (Fig. 4A-C), increased with cultivation irradiance in *Δsps*, in contrast to *ΔglgC* where it plateaued between 200 and 300 µmol photons m^−2^ s^−1^. In *ΔglgC*, rETR_max_ was consistently lower than in the other strains (Fig. 4F). The light-saturation index (I_k_) showed the same ordering, with the highest values in *Δsps* and the lowest in *ΔglgC* (Supplementary Figure S2). Because rETR is not normalized to absorbed light (Section 2.3) and the strains differ in chlorophyll *a* content and apparent PSII antenna size (Supplementary Figures S1 and S3), these between-strain comparisons are indicative rather than quantitative; the same ordering is nevertheless supported by δR_0_ and by the abundance of photosynthetic electron-transport proteins (Sections 3.4 and 3.6).

**Fig. 4.**
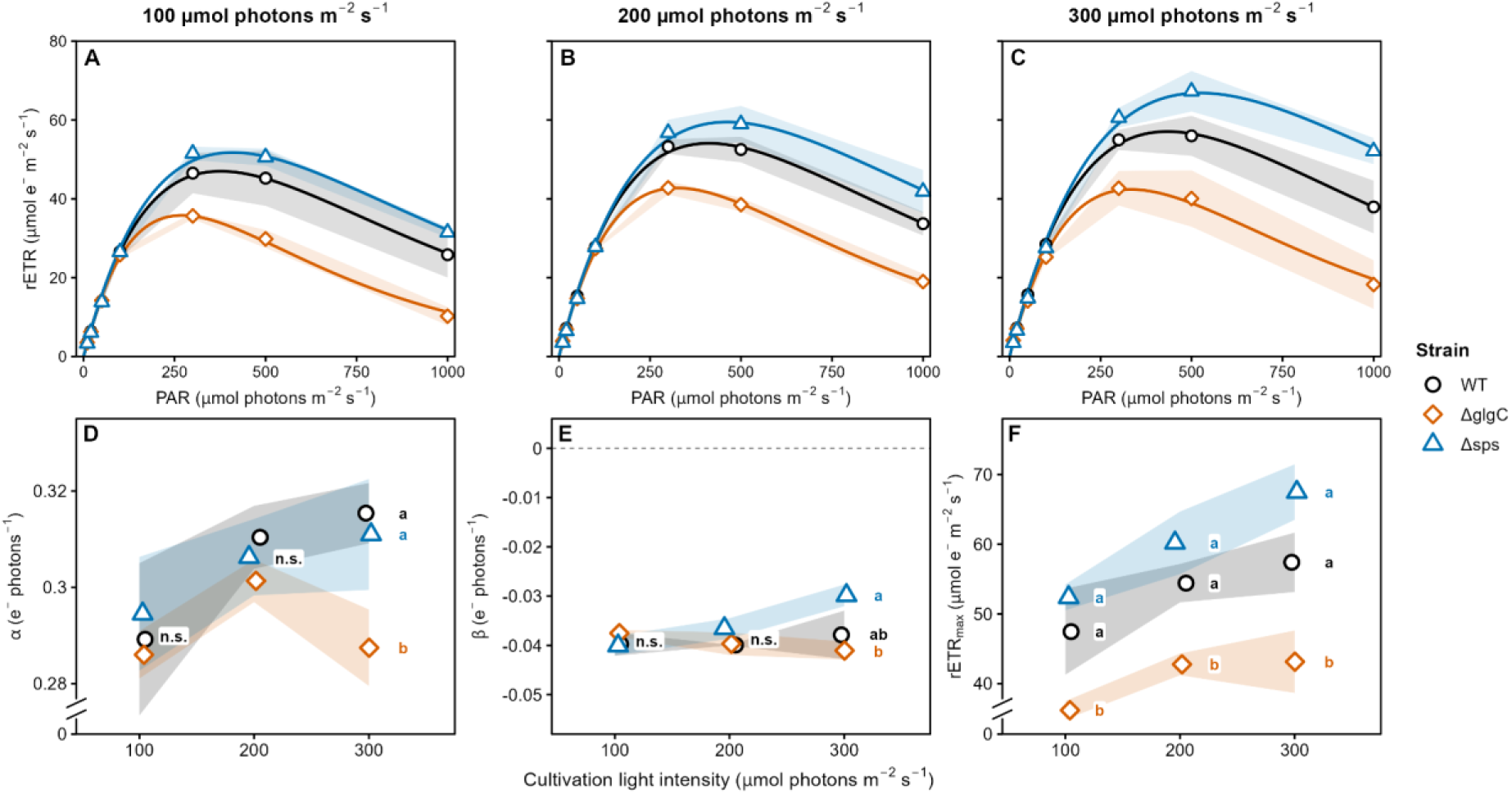
Rapid light curves and derived parameters in the three tested strains of *Synechocystis* sp. PCC 6803 cultivated at 100-300 µmol photons m^−2^ s^−1^. (A–C) Relative electron transport rate as a function of actinic irradiance for cells cultivated at 100 (A), 200 (B) and 300 µmol photons m^−2^ s^−1^ (C), fitted with the photoinhibition model of [25]. (D–F) Initial slope α (D), photoinhibition slope β (E) and maximum measured relative electron transport rate rETR_max_ (F) as a function of cultivation irradiance. Note the broken y-axis in (D) and (F). Symbols show mean values and ribbons the corresponding standard deviations. Letters indicate significant differences between strains within a single light intensity; n.s., no significant pairwise differences at the indicated light intensity; n = 4. Further parameters are provided in Supplementary Figure S2.

The initial slope of rapid light curves α, reflecting the apparent quantum efficiency of photosynthesis [26], and the photoinhibition slope β did not differ between strains at 100-200 µmol photons m^−2^ s^−1^. After cultivation at 300 µmol photons m^−2^ s^−1^, α was lower in *ΔglgC* than in both other strains, and β was less negative in *Δsps* than in *ΔglgC* (Fig. 4D-E). Apparent light-use efficiency under light-limiting conditions was therefore comparable in all strains except *ΔglgC* grown at the highest irradiance, and the strains otherwise differed mainly in the maximum electron transport rate they sustained.

The lower electron transport in *ΔglgC* is consistent with sink limitation: cyanobacterial photosynthesis operates below its maximal capacity, and electron transport depends on how quickly downstream metabolism can use the fixed carbon and reductant [1,2]. Removing glycogen synthesis, the main route for storing surplus carbon, would therefore be expected to lower electron transport, as observed here and as reported previously for glycogen-deficient strains [11,48]. The response of *Δsps* is different in kind, because the cycled sucrose pool is not a net carbon sink. Sucrose becomes an effective sink in two situations: transiently during salt acclimation, when it accumulates as a compatible solute until it is replaced by glucosylglycerol [7], and when carbon is exported, as in engineered sucrose secretion in *Synechococcus elongatus*, which enhanced photochemistry in proportion to the export rate and relieved PSI acceptor-side limitation [3]. Neither applies here, since the cultures were grown without added salt and the strains carry no sucrose export route. Accordingly, *Δsps* maintained glycogen synthesis and electron transport capacity at the WT level, whereas *ΔglgC* reduced maximum electron transport rate. Further consequences for the electron transport chain are examined in Sections 3.4, 3.5 and 3.8.

### 3.4 The photosynthetic constraint in *ΔglgC* lies downstream of the plastoquinone pool, whereas *Δsps* sustains electron transport throughout the chain

To locate the constraint within the electron transport chain, dark-acclimated OJIP transients were measured and evaluated by the JIP test, which qualitatively resolves electron transfer from PSII photochemistry to the terminal PSI acceptors (Fig. 5A-C). Differences between strains were minor at the lowest irradiance and became larger with increasing irradiance. The efficiency of electron transfer from Q_A_^⁻^ to the plastoquinone pool, ψE_0_, did not differ between strains at 100 and 300 µmol photons m^−2^ s^−1^, and was reduced in *ΔglgC* only at 200 µmol photons m^−2^ s^−1^ (Fig. 5D). The redox state of the plastoquinone pool, probed by relative fluorescence at the J point of the OJIP curve (V_J_; [49]) was more reduced in *ΔglgC* only at 200 µmol photons m^−2^ s^−1^, and it did not differ between the strains otherwise (Supplementary Figure S3). Further downstream, the efficiency of electron transfer from plastoquinol to the terminal PSI acceptors, δR_0_, declined in *ΔglgC* and increased in *Δsps* with increasing irradiance, where it was largest in *Δsps* and smallest in *ΔglgC* (Fig. 5E). The apparent antenna size of active PSII, ABS/RC, followed the same trend, although the strains differed significantly only at the highest irradiance (Fig. 5F). The two deletions therefore diverged beyond the plastoquinone pool rather than at PSII or at the pool itself.

**Fig. 5.**
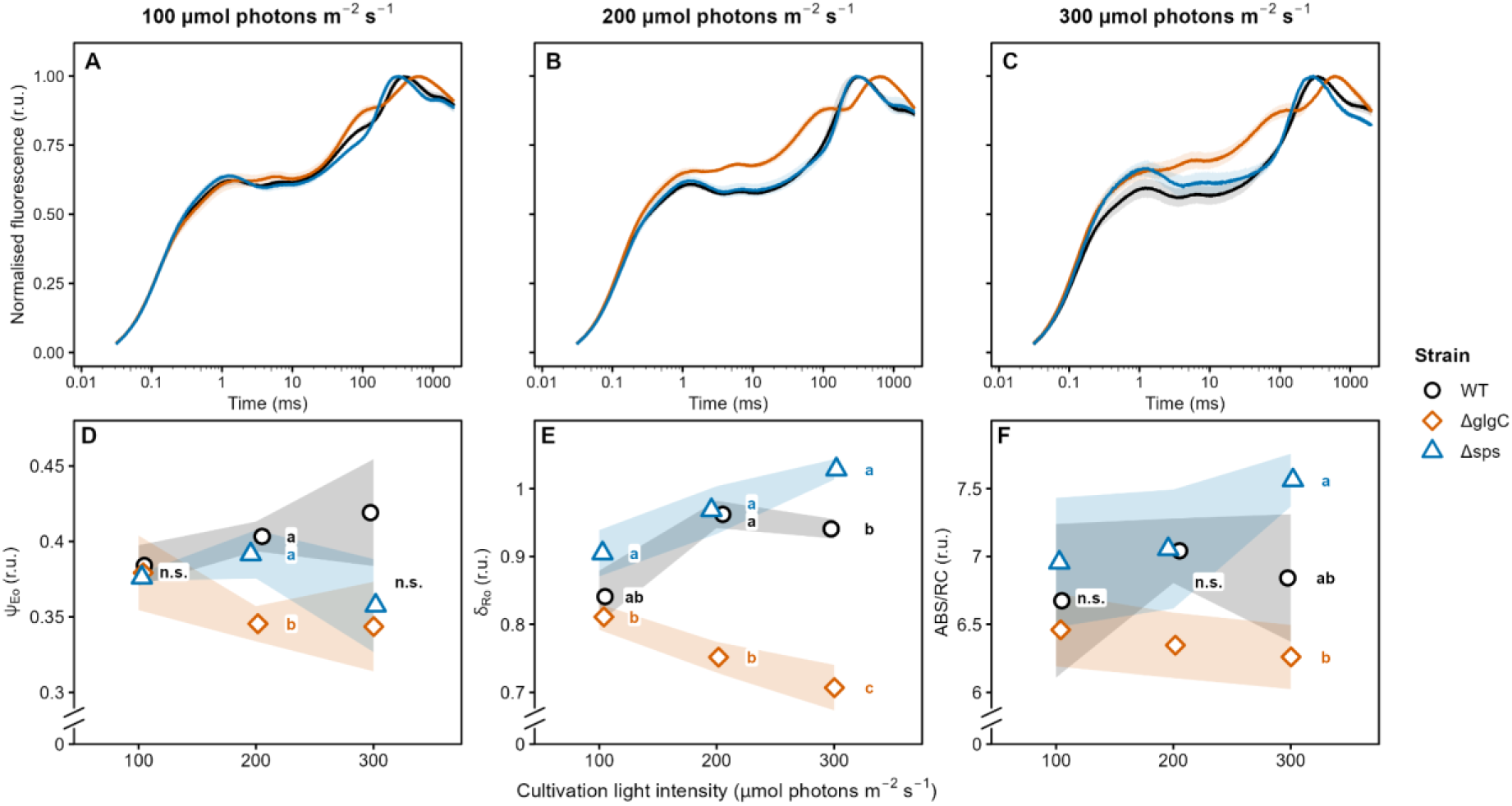
Fast fluorescence-induction kinetics (OJIP transients) of the three tested strains of *Synechocystis* sp. PCC 6803 cultivated at 100-300 µmol photons m^−2^ s^−1^ (A–C), and derived JIP-test parameters (D–F). Transients were measured after 15 min of dark acclimation and normalized to the F_M_–F_O_ amplitude; note the logarithmic time axis in (A–C). ψE_0_ (D) and δR_0_ (E) represent the efficiencies of electron transfer from Q_A_⁻ to the plastoquinone pool and from plastoquinol to the terminal PSI acceptors, respectively, and ABS/RC (F) represents the apparent antenna size of an active PSII reaction center (Eqs. 9–11) [52]. Note the broken y-axes in (D–F). Symbols show mean values and ribbons the corresponding standard deviations. Letters indicate significant differences between strains within a single light intensity; n.s., no significant pairwise differences at the indicated light intensity; n = 4. Further parameters are provided in Supplementary Figure S3.

Three further parameters of the OJIP transients separated *ΔglgC* from the other strains. The relative fluorescence at the I point of the OJIP curve (V_I_) increased with cultivation irradiance in *ΔglgC* and decreased in the other two strains (Supplementary Figure S3). The IP phase was weak in *ΔglgC* (Fig. 5A-C), which has been associated with restricted electron flow beyond PSI [50]. The P point of the transient (FP) was reached about twice as late in *ΔglgC* (636-653 ms) as in WT and *Δsps* (290-436 ms) at every cultivation irradiance (Supplementary Figure S3). Because FP is reached when the downstream chain can no longer accept electrons, a late FP indicates that a larger pool of acceptors has to be filled rather than that the chain is blocked; a pool that is large but reduced slowly accounts for both the late FP and the low IP amplitude. This is consistent with the enlarged pool of soluble electron carriers found in this strain by proteomics (Section 3.6). Since ferredoxin–NADP^+^ reductase (FNR) and Calvin–Benson–Bassham (CBB) cycle enzymes are inactivated during dark acclimation in *Synechocystis* [51], the weak IP phase in *ΔglgC* is also consistent with the reduced cyclic electron flow reported for glycogen-deficient cells [11]. These measurements do not, however, address PSI limitation directly, as no readout such as the quantum yield of PSI acceptor-side limitation, Y(NA), was obtained.

PSII photochemistry followed the opposite ordering: under high light, *ΔglgC* maintained the highest maximum quantum yield of PSII photochemistry (φP_0_), and the lowest dissipation per active reaction center of all strains, whereas WT and *Δsps* did not differ in either parameter (Supplementary Figure S3). In *ΔglgC*, PSII photochemistry was therefore preserved, and in some respects enhanced, while the antenna was downsized and electron transfer beyond the plastoquinone pool declined. Read together with the sink limitation described in Section 3.3, the constraint on photosynthetic electron transport (PSET) in *ΔglgC* lies downstream of the plastoquinone pool. *Δsps* showed no corresponding constraint: it matched or exceeded WT at every point of the chain measured here.

### 3.5 Cells acclimated to high light redistribute excitation through state transitions in *ΔglgC* and increase Flv1 abundance in *Δsps*

To examine how each strain handled excitation under illumination, cells acclimated to 100-300 µmol photons m^−2^ s^−1^ were probed at a common actinic irradiance of 100 µmol photons m^−2^ s^−1^ (Fig. 6A-C). Differences between strains therefore reflect their acclimation state rather than an immediate response to excess light. The relative electron transport rate under full light acclimation was reduced only in *ΔglgC* strain (Fig. 6D), in agreement with the rapid-light-curve data (Fig. 4F). Photochemical quenching, q_P_, followed the same ordering: it was lower in *ΔglgC* than in *Δsps* at every irradiance and lower than in WT at 200 and 300 µmol photons m^−2^ s^−1^ (Supplementary Figure S4). A smaller fraction of open PSII reaction centers in *ΔglgC*, and the largest fraction in *Δsps*, places the excitation pressure on *ΔglgC* rather than on *Δsps*. Non-photochemical quenching remained negligible in all three strains (Fig. 6E), consistent with no shift in orange carotenoid protein (OCP; Fig. 7B). *ΔglgC* nevertheless accumulated the highest carotenoid content of any strain at the highest irradiance (Supplementary Figure S1), separating carotenoid accumulation from photoprotective quenching and indicating that the increased carotenoid pool served antioxidant or structural rather than OCP-mediated functions [53].

**Fig. 6.**
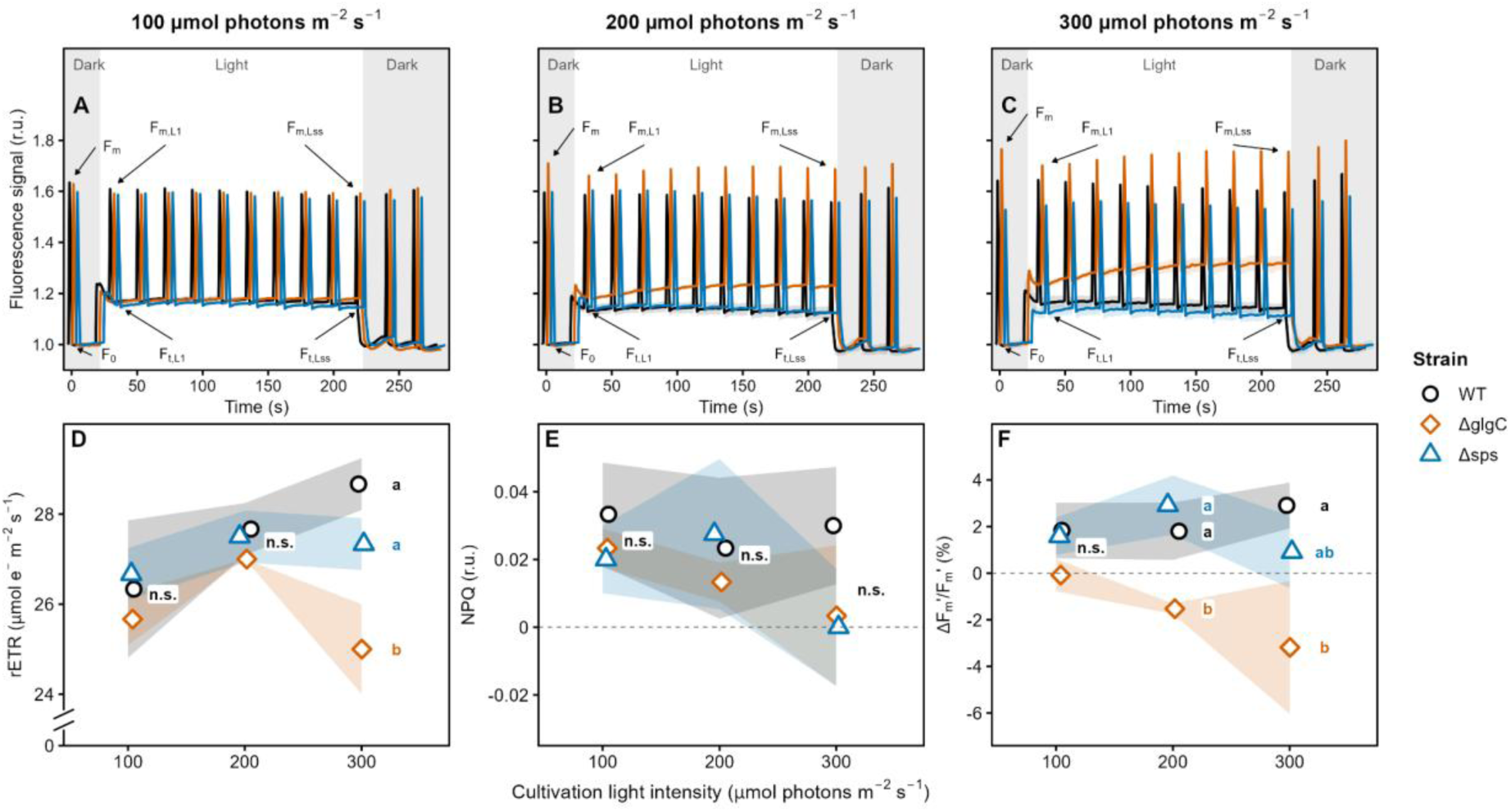
Slow (Kautsky) chlorophyll ***a***-fluorescence induction kinetics of the three tested strains of *Synechocystis* sp. PCC 6803 cultivated at 100–300 µmol photons m^−2^ s^−1^ (A–C), and derived parameters (D–F). Fluorescence is expressed relative to the dark-acclimated minimal fluorescence F_O_; shaded areas mark dark and actinic-light phases, with saturating pulses applied throughout. Relative electron transport rate (rETR; D) and non-photochemical quenching (NPQ; E) were calculated from maximal and steady-state fluorescence reached after full light acclimation together with F_O_, according to Eqs. 1-2. The relative change in maximal fluorescence during light acclimation (ΔF_M_′/F_M_′; Eq. 4; panel F) was used as a proxy for the extent and direction of state transitions [54,58], with positive values indicating a State 2→1 and negative values a State 1→2 transition; the dashed line marks no net transition. Note the broken y-axis in (D). Intensity of actinic light was set to at 100 µmol photons m^−2^ s^−1^. Symbols show mean values and ribbons the corresponding standard deviations. Letters indicate significant differences between strains within a single light intensity; n.s., no significant pairwise differences at the indicated light intensity; n = 4. Results of the further derived parameter q_P_ are provided in Supplementary Figure S4.

**Fig. 7.**
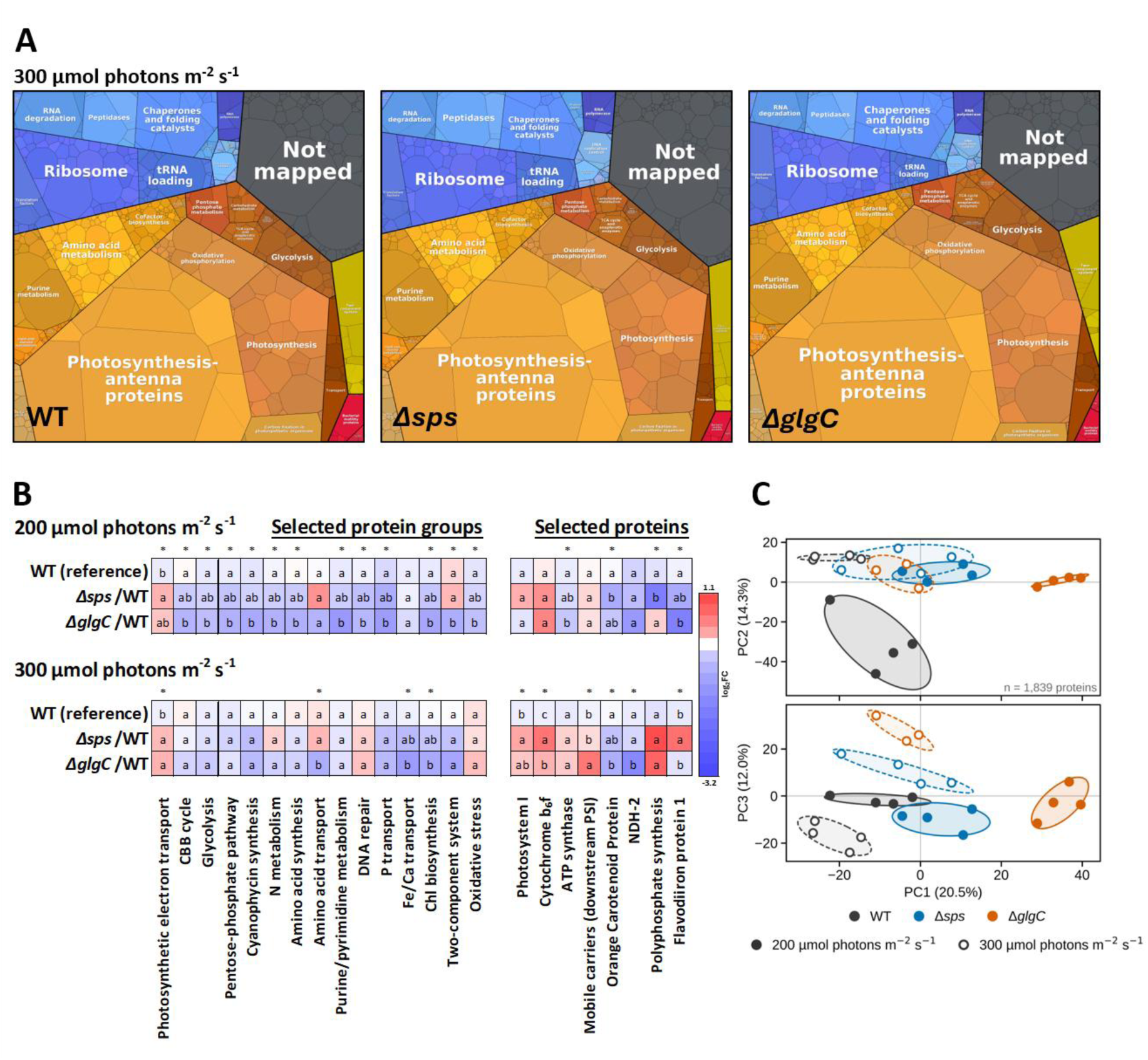
Proteomic analysis of the three tested strains of *Synechocystis* sp. PCC 6803 cultivated at 200 and 300 µmol photons m^−2^ s^−1^. Relative distribution of quantified proteins according to KEGG annotation, visualized using Proteomaps [65] (A). Proteins assigned to a subset of the predefined functional categories, and individual proteins of interest, expressed relative to WT (B; the complete set of categories is given in Supplementary Table S1). Category-level log_2_FC was calculated for each biological replicate as log_2_(replicate intensity / mean WT intensity) and summarized as the median across all proteins within a category; the two irradiances were normalized independently. WT-noise values represent within-WT replicate variability and provide the baseline against which the deletion strains are compared. Letters indicate post-hoc groupings within each category; asterisks mark categories with a significant overall test (*p* < 0.05). Principal component analysis of the whole proteome (C), shown as PC1 vs PC2 (top) and PC1 vs PC3 (bottom), based on log_2_-transformed per-replicate intensities of the 1 839 proteins quantified in all samples, scaled to unit variance. Filled symbols and solid ellipses: 200 µmol photons m^−2^ s^−1^; open symbols and dashed ellipses: 300 µmol photons m^−2^ s^−1^. Ellipses enclose 68% of a bivariate normal distribution fitted to the replicate scores of each group; the percentage of total variance explained by each component is given in the axis labels. Data are from n = 4 biological replicates per strain and irradiance; in C, one *ΔglgC* replicate at 300 µmol photons m^−2^ s^−1^ was excluded after replicate quality control (n = 3). The top 50 proteins showing the largest changes relative to WT are provided in Supplementary Figure S5, volcano plots of the complete dataset in Supplementary Figure S6, and the overlap of significantly changed proteins between strains and irradiances in Supplementary Figure S7.

The difference between deletion strains was in how excitation and the electron flow were redistributed. In cells acclimated to 200 and 300 µmol photons m^−2^ s^−1^, *ΔglgC* performed a State 1→2 transition, corresponding to phycobilisome de-coupling from PSII, whereas WT and *Δsps* both performed opposite State 2→1 transition; after acclimation to 100 µmol photons m^−2^ s^−1^ the strains did not differ (Fig. 6F). Because NPQ remained negligible in all three strains (Fig. 6E) and OCP abundance was not elevated in either strain (Fig. 7B), OCP-related quenching cannot account for these differences in ΔF_M_′/F_M_′, which are therefore attributable to state transitions. State transitions redirect rather than dissipate absorbed excitation and are energetically inexpensive [54], making them a preferred primary response when downstream PSET capacity is constrained. This agrees with earlier observations that dark-acclimated glycogen-deficient cells retain WT-like PSII electron flow but lose quantum yield under illumination [11,48].

The proteomic analysis identified a complementary, strain-specific electron valve. At 300 µmol photons m^−2^ s^−1^, *ΔglgC* reduced type II NADH dehydrogenase (NDH-2), an enzyme family that contributes to cyclic electron flow [19] and has also been implicated in the regulation of carbon allocation between storage and biosynthesis [55] (Fig. 7B). This is consistent with the weak IP phase in the same strain (Section 3.4; Supplementary Figure S3) and with the reduced cyclic electron flow reported for glycogen-deficient cells [11]. Flavodiiron protein Flv1 was reduced in both deletion strains at 200 µmol photons m^−2^ s^−1^ and increased specifically in *Δsps* at 300 µmol photons m^−2^ s^−1^, while in *ΔglgC* it remained at WT level (Fig. 7B). Flv3 remained at WT level in both strains at both irradiances (Supplementary Table S1), so the Flv1/Flv3 heterodimer that catalyzes O_2_ photoreduction [56] could still form. The increase in Flv1 in *Δsps* therefore points to recruitment of Mehler-like flow, although abundance data alone cannot confirm the flux. Flv2 and Flv4 were not detected, as expected under the elevated CO_2_ conditions [57]. Both responses thus prevent electrons from accumulating in the PSET chain, but at opposite ends: *ΔglgC* lowers the input by redirecting excitation away from PSII, whereas *Δsps* drains the output by returning electrons to O_2_ through Flv1.

### 3.6 *ΔglgC* remodels central carbon metabolism towards export, whereas

### *Δsps* preserves nitrogen and amino-acid metabolism

The individual proteins described above come from quantitative proteomics at 200 and 300 µmol photons m^−2^ s^−1^, which also shows that the two deletion strains differed in the scale and the direction of proteome remodeling as a whole. *ΔglgC* changed roughly twice as many proteins as *Δsps* at each irradiance, mostly by reducing their abundance. *Δsps* changed fewer proteins overall, with similar numbers increased and decreased in abundance at 200 µmol photons m^−2^ s^−1^ and mostly decreased at 300 µmol photons m^−2^ s^−1^ (Supplementary Table S1). Most proteins changed in *Δsps* at 200 µmol photons m^−2^ s^−1^ were also changed in *ΔglgC*, and the two responses diverged mainly at the higher irradiance, where each strain had passed the irradiance at which its growth began to decline (Fig. 1).

Proteins of PSET increased at both irradiances in both deletion strains (Fig. 7), but each strain invested in different parts of the chain. At 300 µmol photons m^−2^ s^−1^ the investment was strongest in *Δsps*, which had the highest abundance of cytochrome *b*_6_*f* and PSI, consistent with the sustained electron transport capacity (Fig. 4-5). *ΔglgC* instead increased mobile electron carriers downstream of PSI at the same irradiance (Fig. 7), while *Δsps* decreased them. This involved minor ferredoxin isoforms rather than the terminal reductase FNR or the major ferredoxin Fd1 (Supplementary Table S1); the *Synechocystis* electron-carrier network contains at least nine ferredoxins, which differ in surface charge and redox potential and therefore in their preferred partners [59]. Together with the reduced abundance of NDH-2 in the same strain (Section 3.5), this indicates that *Δsps* invested in the complexes that carry linear electron transport, and *ΔglgC* in the soluble carriers that distribute electrons after PSI. A larger carrier pool in *ΔglgC* is not in conflict with the lower electron transport rates and δR_0_ values measured in the same strain (Sections 3.3-3.4), because protein abundance reports how much carrier is present, whereas δR_0_ and rETR report how efficiently electrons pass through the chain. This result is also consistent with the delayed FP in this strain (Section 3.4), which indicates a larger pool of acceptors to be filled. The physiological implications are further discussed in Section 4.2.

At 200 µmol photons m^−2^ s^−1^, *ΔglgC* reduced protein abundance across most biosynthetic and housekeeping categories, including the CBB cycle, glycolysis, nitrogen metabolism and amino-acid biosynthesis (Fig. 7). This coordination was lost at 300 µmol photons m^−2^ s^−1^, where *ΔglgC* only reduced iron and calcium transport, amino-acid transport and chlorophyll biosynthesis proteins, however, without induction of IsiA or other markers of iron starvation [11,60].

Nitrogen and amino-acid metabolism showed the largest divergence between the two strains, and both changes acted on the acceptor side of PSI. At 200 µmol photons m^−2^ s^−1^, nitrogen metabolism declined in *ΔglgC* together with the ABC-type nitrate/nitrite transporter NrtABCD, the main route of nitrate uptake in *Synechocystis* [61], and at 300 µmol photons m^−2^ s^−1^ amino-acid transport proteins also decreased in *ΔglgC* while remained at the WT level in *Δsps*. Nitrate and nitrite reduction by NarB and NirA draw their electrons from reduced ferredoxin [62], and nitrate reduction is a major electron sink in *Synechocystis*, consuming 16-20% of the electrons supplied by PSII in addition to those required for carbon fixation [1]. These shifts are consistent with the fluorescence measurements described above. All three changes are consistent with the PSET limitation identified downstream of the plastoquinone pool in *ΔglgC* (Fig. 5): fewer electrons drawn off by nitrate reduction, a larger pool of soluble ferredoxins to hold them, and less NDH-2 to return them to the plastoquinone pool (Fig. 7B). *Δsps* showed none of these and maintained nitrogen assimilation. The stoichiometric analysis below puts these shifts on a per-product basis (see Table 1 for details).

At 300 µmol photons m^−2^ s^−1^, the abundance of several enzymes in *ΔglgC* corresponded to the profile of organic acids secreted by this strain (Fig. 3; Supplementary Table S1). Isocitrate dehydrogenase which produces 2-OG, and malate dehydrogenase interconverting oxaloacetate and malate, were both more abundant in *ΔglgC* than in WT - and both 2-OG and malate were among the acids most strongly secreted by *ΔglgC*. NADP-specific glutamate dehydrogenase, which interconverts 2-OG and glutamate, was likewise more abundant, although protein abundance does not indicate in which direction it operated. *ΔglgC* also reduced the granule-associated phasin PhaP and the polyhydroxybutyrate polymerase subunit PhaE (Supplementary Table S1), indicating that its remaining native carbon store was not used as an alternative destination for the surplus carbon.

In *Δsps*, isocitrate dehydrogenase was instead less abundant at both irradiances, while citrate synthase and aconitase remained close to WT levels (Supplementary Table S1). Citrate synthesis and its interconversion with isocitrate were therefore unaffected, while the subsequent conversion to 2-OG was reduced. As the citrate–isocitrate equilibrium favors citrate, carbon held at this point is released as citrate rather than as 2-OG (Fig. 3F; Section 3.2). Both isocitrate dehydrogenase abundance and citrate secretion declined between 200 and 300 µmol photons m^−2^ s^−1^. Citrate secretion was nevertheless highest at 100 µmol photons m^−2^ s^−1^, where the proteome was not measured, so the proposed interruption point is supported only over the upper part of the light gradient.

Two further routes that could absorb surplus electrons or ATP were reduced rather than expanded. HoxH, the large subunit carrying the active site of the bidirectional NiFe-hydrogenase HoxEFUYH, was significantly less abundant in both deletion strains at 200 µmol photons m^−2^ s^−1^ (Supplementary Table S1). The diaphorase module of this enzyme accepts electrons from NAD(P)H, ferredoxin and flavodoxin [63] and can act as a valve for low-potential electrons that the Calvin–Benson–Bassham cycle cannot accept [64], so its lowered abundance removes capacity at one of the routes available to the reduced ferredoxin in both strains. Polyphosphate-synthesis proteins were likewise reduced in *Δsps* at 200 µmol photons m^−2^ s^−1^ while remaining at WT level in *ΔglgC* (Fig. 7B, Supplementary Table S1), in contrast to their induction in the ethylene-producing *ΔglgC* background [22]. Polyphosphate synthesis consumes ATP, so its reduction in *Δsps* is consistent with the lower ATP demand of this background (Section 3.8).

One limitation applies to the proteomic comparison as a whole. At 300 µmol photons m^−2^ s^−1^ both deletion strains grew slower than WT (Fig. 1), and proteome allocation in cyanobacteria changes systematically with growth rate [24], so part of the remodeling described above may reflect the slower growth rather than the effect of either deletion itself. Two observations argue against growth rate as the sole explanation: several of the changes were already present at 200 µmol photons m^−2^ s^−1^, where the growth deviations from WT were smaller (*Δsps*) or none (*ΔglgC*), and proteins of several categories changed in opposite directions in the two deletion strains under the highest irradiance.

The proteome therefore reflects the two outcomes described above: export of surplus carbon in *ΔglgC*, retention in *Δsps*. Whether either outcome is useful for production depends on what a product pathway costs, which is addressed in the following sections.

### 3.7 The organic acids released by *ΔglgC* are among the cheapest products per fixed carbon

To compare the two deletion strains as production chassis, the biosynthetic cost of 29 products was first calculated with the genome-scale metabolic reconstruction of *Synechocystis* [14]. For each product, a demand reaction was fixed at 1 mmol gDW^−1^ h^−1^ and photon uptake was minimized without biomass formation. This provided ATP, NADPH and photon requirements that are independent of the host background (Table 1). The products included glycogen as the native carbon sink and sucrose as native futile cycle, as well as the common precursor 3-phosphoglycerate. Reductant demand is reported in NAD(P)H equivalents, both as the net amount required for the product synthesis and as the gross amount drawn from water oxidation. Share of that reductant supplied directly by ferredoxin is given as a range, as the flux through FNR is not uniquely determined at the photon optimum. The calculated photon cost is reported as a single value, since photon uptake was the minimized objective.

Expressed per carbon, the photon cost varies from 6.2 mol photons mol C^−1^ for malate and fumarate to 22.0 mol photons mol C^−1^ for ethylene (Supplementary Table S2). Glycogen required 8.5 mol photons, 3.0 mol ATP and 2.0 mol NAD(P)H-eq per carbon, and provides reference against which the remaining products can be compared. The least expensive products include partially oxidized organic acids of the TCA cycle and of pyruvate metabolism: fumarate, malate (both 6.2 mol photons mol C^−1^), citrate (6.6), pyruvate (7.0) and 2-oxoglutarate (7.4). These compounds also require less reductant per carbon than glycogen: 1.5-1.7 against 2.0 mol NAD(P)H-eq mol C^−1^. On the contrary, the most expensive products require more reductant, lose carbon as CO_2_, or need a co-substrate to be regenerated [66]: alcohols, fatty acids and alkanes require 11–13 mol photons mol C^−1^, γ-aminobutyric acid (GABA) 13.0, cyanophycin 14.8, and ethylene 22.0. Chain length does not necessarily increase the per-carbon cost: isoprene, limonene and bisabolene all cost 11.2 mol photons mol C^−1^.

Ethylene is a stoichiometric outlier for a specific reason: the 2-OG-dependent EFE releases three CO_2_ for every ethylene formed, so only two of the five 2-OG carbons reach the product. In parallel, the same enzyme runs an arginine-oxidizing side reaction at an ethylene-to-succinate ratio of approximately 7:3 [38], which degrades arginine to guanidine and pyrroline-5-carboxylate rather than returning it to the network [67,68]. Both the carbon loss and the arginine regeneration are charged to the product, placing its ATP demand of 9.1 mol ATP mol C^−1^ above that of biomass itself (3.0 mol NAD(P)H-eq and 5.8 mol ATP per fixed carbon in WT; Table 1).

The energetically cheap products are the compounds that *ΔglgC* released under high light. 2-Oxoglutarate, fumarate and malate (Fig. 3) are all among the seven lowest per-carbon costs in the set, indicating that overflow proceeds through energetically inexpensive routes. Succinate is the exception: with 3.5 mol ATP mol C^−1^ and 8.6 mol photons mol C^−1^ it had a modest reductant cost but a comparatively high ATP cost. A similar set of acids, dominated by pyruvate and 2-oxoglutarate, is excreted when glycogen synthesis is blocked under nitrogen limitation [69]. Because these acids are less reduced than glycogen, their excretion is consistent with disposal of surplus carbon at low reductant cost rather than with dissipation of electrons. Whether this carbon can be used for production, however, depends on whether a product pathway branches at one of these nodes.

### 3.8 Most products demand less ATP per reductant than biomass

Beyond the total cost, products differ in the proportion in which they require ATP and reductant (Fig. 8A). Growth requires 2.0 mol ATP per NAD(P)H-eq in WT, 1.9 in *ΔglgC* and 1.6 in *Δsps* (Table 1), in line with the experimentally estimated ATP:NADPH range in WT (1.7-3.1, depending on light quality; [70]). All three values exceed the approximately 1.29 mol ATP per NAD(P)H-eq supplied by linear electron transport, indicating that cyclic or pseudocyclic flow is required even for growth alone [14]. Expressed as a lumped sum of cyclic flow, water–water cycle, NDH and respiration, the ATP that must be supplied beyond linear flow amounts to 2.0 (WT), 1.9 (*ΔglgC*) and 0.8 (*Δsps*) mol ATP mol C^−1^ (Table 1).

**Fig. 8.**
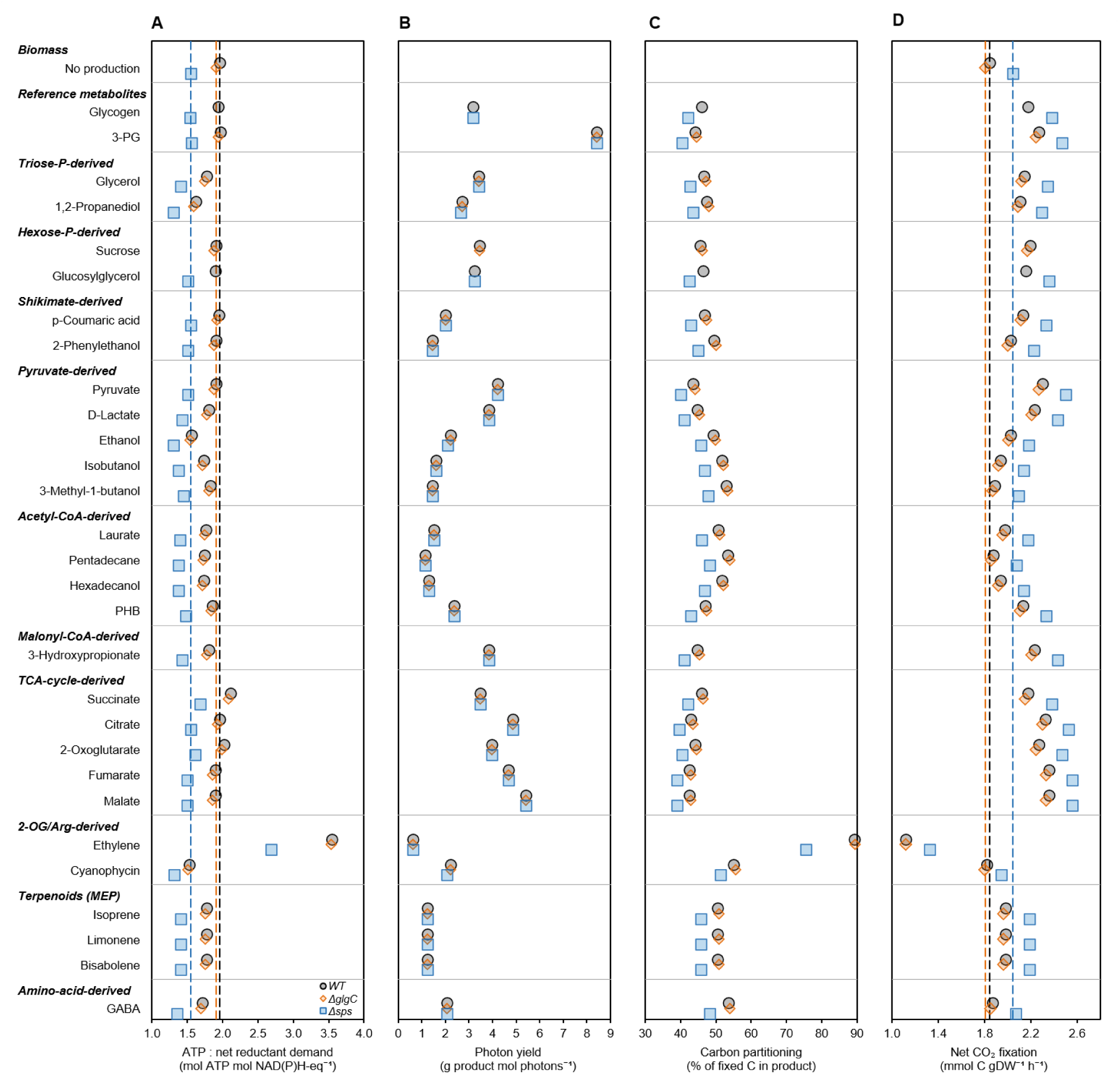
Energy requirements, yields and carbon partitioning of product synthesis in *Synechocystis* sp. PCC 6803 WT (black circles), *ΔglgC* (orange diamonds) and *Δsps* (blue squares), predicted by flux balance analysis at the photon uptake corresponding to 200 µmol photons m^−2^ s^−1^ (26.07 mmol absorbed photons gDW^−1^ h^−1^). Product formation was fixed at 1 mmol C gDW^−1^ h^−1^ and growth was maximised; the values are single optimal solutions, so no replication applies. Products are grouped by branch node as in Table 1. The top row of each panel shows growth without production, and 3-phosphoglycerate (3-PG), the common precursor of all listed products, is listed as a reference. (A) ATP required per net reductant demand (mol ATP mol NAD(P)H-eq^−1^), calculated from ATP synthase flux and net O_2_ release (1 NAD(P)H-eq = 2 electrons, regardless of the carrier). Dashed lines mark each strain without production. Points to the right indicate that the product raises the cell’s ATP requirement relative to its reductant requirement; points to the left indicate that it lowers it. Removing sucrose cycling in *Δsps* lowers the ATP demand of biomass by about 21% at unchanged reductant demand, which shifts the whole *Δsps* series to lower values (Table 1). (B) Photon yield (g product mol photons⁻¹). (C) Carbon partitioning (% of fixed C recovered in the product); as the product flux is identical in all three strains, a strain fixing more carbon in total allocates a smaller portion of fixed C to the product. (D) Net CO_2_ fixation (mmol C gDW^−1^ h^−1^). Dashed lines mark each strain without production; points to the right indicate that production stimulates CO_2_ fixation; points to the left indicate that product carbon is partly withdrawn from biomass. Overlapping symbols indicate identical values. Glycogen and glucosylglycerol cannot be produced in *ΔglgC*, and sucrose cannot be produced in *Δsps*. H_2_ is listed in Table 1 but not shown here, as the per-carbon axes do not apply to it. Results at 100 µmol photons m^−2^ s^−1^ are provided in Supplementary Table S4.

Every tested product except ethylene and succinate requires less ATP per reductant than WT biomass (Table 1; Fig. 8A) [21,66]. Fumarate, malate, PHB and 3-methyl-1-butanol have the ATP per NAD(P)H-eq ratios close to that supplied by linear electron transport (approximately 1.3). D-lactate, 3-hydroxypropionate, isobutanol, hexadecanol and GABA have lower ratios (approximately 1.2), and even lower ratios are required for glycerol, 1,2-propanediol (1.1), cyanophycin and ethanol synthesis (1.0). For 15 of the 29 products, the linear electron flow that supplies their reductant also generates more ATP than their synthesis consumes, so growth or maintenance has to take up the difference; this surplus is largest for cyanophycin (9.6 mol ATP per mol product), hexadecanol (5.7) and pentadecane (4.1).

Cyanophycin is a special case. Its ATP per NAD(P)H-eq ratio of 1.0 does not reflect a small ATP requirement (in fact, it is the second highest in the entire set after ethylene); the ratio is low because cyanophycin also has the highest reductant demand of all products. Of that reductant, 51-94% is delivered by ferredoxin directly to nitrogen assimilation rather than through FNR and NADPH (Table 1). Because a NAD(P)H equivalent is two electrons regardless of the carrier, the total requirement is unaffected. What the range shows is how much of the demand is obliged to bypass NADPH, the minimum being set by the ferredoxin-specific enzymes of nitrate assimilation. A product relying on reduced ferredoxin competes for electrons at the PSI acceptor side, with cyclic flow and with flavodiiron-mediated reduction of O_2_; products relying on NADPH use electrons further downstream, competing with carbon fixation and biosynthesis. For cyanophycin the reductant delivered by ferredoxin is the largest obligatory share in the set. Direct ferredoxin supply also contributes to GABA (23–46%) and MEP-pathway terpenoids (7–14%), and is minor or absent for most other products (Table 1). H_2_ is the opposite extreme, consuming reductant without requiring any carbon. Ethylene, however, stands apart in its absolute demand: it requires 10.6 mol ATP per mol ethylene, or 5.3 mol ATP mol C^−1^, beyond what linear electron flow supplies (Table 1).

Product selection should therefore consider the balance between ATP and reductant demand alongside the absolute cost of synthesis. Products with a low ATP:reductant ratio can consume the reductant surplus generated by linear electron transport, reducing the need for cyclic flow, as exploited in strain designs that couple product formation to this surplus [21]. The same principle applies to the deletions themselves. Removing the sucrose cycle lowers the ATP demand of biomass and brings its ATP:reductant ratio closer to the ratio supplied by linear flow; *Δsps* may therefore have a relative surplus of reductant rather than of ATP, consistent with the induction of Flv1 at the irradiance where growth begins to decline (Fig. 7). A reduced product (ethanol, glycerol and the C12-C16 fatty acids and alcohols) could consume this surplus, whereas partially oxidized organic acids, despite their low absolute synthesis costs, would be a less effective sink for this surplus. The product with the lowest cost per fixed carbon thus need not be the best match for the cofactor surplus in a given background. The following section compares the three backgrounds directly, in terms of the growth penalty that product formation imposes in each strain.

### 3.9 Removing the sucrose cycle lowers the ATP demand of biomass and reduces the growth penalty of product formation

To assess how each background affects the growth penalty of product formation, photon uptake was fixed at the value corresponding to the measured growth of each strain, product formation was constrained to 1 mmol C gDW^−1^ h^−1^, and growth was maximized (Section 2.7). Across the 28 products that both WT and *Δsps* can form, *Δsps* had a lower growth penalty than WT, by 1-9%, whereas *ΔglgC* matched WT (Table 1, Supplementary Table S4). This equivalence follows from how the two deletions enter the model: *Δsps* removes an explicit ATP-consuming flux, whereas *ΔglgC* changes only the biomass composition, which leaves the ATP economy of growth almost unaltered (see the last paragraph in this section for further details). The relative ranking of products by growth penalty was unchanged in all three backgrounds, indicating that the advantage of *Δsps* reflects a shift in the overall growth–production trade-off rather than a selective benefit for particular biosynthetic pathways. This advantage is attributable to an approximately 21% lower ATP demand for biomass in *Δsps*, with the reductant demand unchanged at 3.0 mol NAD(P)H-eq mol C^−1^; the ATP demand of *ΔglgC* remained at the WT level (Table 1). The advantage of *Δsps* persisted at both simulated irradiances and across the full range of assumed sucrose-phosphate synthase fluxes, indicating that it is not specific to either of these values (Supplementary Table S4, Supplementary Figure S8). At the lower photon budget the difference became qualitative for the most demanding product ethylene, for which the imposed flux was infeasible in WT and *ΔglgC* but remained attainable in *Δsps* (Supplementary Table S4).

The differences between backgrounds were also reflected in the carbon and CO_2_ balances (Fig. 8B–D). Simulated net CO_2_ fixation during product formation was higher in *Δsps* than in either WT or *ΔglgC* for every product, and exceeded the corresponding no-production reference for most products. Under the imposed constraints, product formation was therefore generally accompanied by increased net carbon fixation rather than by redirecting carbon away from biomass. The cell can meet the imposed product demand by fixing more CO_2_ as long as the photon budget covers the photon cost of the product, and in *Δsps* more of the budget is available for carboxylation, because less of it is spent on the ATP demand of biomass. Ethylene, the most photon-expensive product in the set (Section 3.7), was the one case where the budget did not cover it, falling well below the reference in all three backgrounds (Fig. 8D), whereas cyanophycin and, in *Δsps*, GABA remained close to it. The fraction of fixed carbon allocated to the product was correspondingly lower in *Δsps* (Fig. 8C), as the product flux was fixed in all strains while total carbon fixation was higher. At the other extreme, H_2_ consumes reducing power without requiring fixed carbon and incurred a growth penalty of only 10-11%, the smallest of any product in all three backgrounds (Table 1, Supplementary Table S4).

The equivalence of *ΔglgC* and WT across the FBA simulations originates in the model representation: removing glycogen from the biomass composition changes the ATP and NADPH requirements of growth by less than 1% and in the same proportion, so the ATP:reductant ratio and the photon requirement of biomass are essentially unchanged relative to WT. Flux predictions in genome-scale models are generally sensitive to macromolecular composition [71], but growth-associated maintenance, which is independent of composition, accounts for much of the ATP demand per fixed carbon (Section 2.7). The absence of a predicted advantage therefore reflects the limitations of the model representation rather than demonstrating physiological equivalence between the two backgrounds, and each omission has a specific origin. Energetically inexpensive carbon release (Fig. 2-3) lowers growth and therefore never appears in a growth-maximizing solution unless imposed as a constraint. The enlarged pool of soluble electron carriers and the reduced nitrogen assimilation machinery in *ΔglgC* (Fig. 7) are abundances rather than fluxes, and the model resolves only fluxes. The narrower range of tolerated irradiance (Fig. 1) has no representation in the model, because irradiance enters only as a bound on photon uptake, with no term for photodamage or dissipation. The simulations therefore identify *Δsps* as the background with the greater stoichiometric capacity to sustain growth alongside product formation, for reasons independent of the product chosen. For *ΔglgC*, stoichiometry is informative in a different way. The organic acids this strain exports (Fig. 3) are the cheapest products in the whole panel (Table 1), so the carbon *ΔglgC* releases is the carbon it can produce at the lowest energetic cost. This is an advantage that the growth-penalty comparison cannot express (Section 4.3).

## 4. Discussion

### 4.1 Both deletions narrow the usable irradiance range, but only *ΔglgC* constrains photosynthetic electron transport

Both *Δsps* and *ΔglgC* strains grew significantly faster than WT at 100 µmol photons m^−2^ s^−1^ and more slowly at the highest irradiance (Fig. 1), although the underlying mechanisms were qualitatively different. *ΔglgC* released surplus carbon to the medium (Fig. 2-3), reduced excitation delivery to PSII through a State 1→2 transition (Fig. 6), and showed PSET limitation beyond the plastoquinone pool (Fig. 5) while preserving PSII photochemical efficiency (Supplementary Figure S3). *Δsps* preserved intracellular carbon at near-WT levels (Fig. 2-3), maintained electron transport capacity (Fig. 4) and showed the highest efficiency of electron transfer towards the terminal PSI acceptors (Fig. 5), while its PSII photochemistry matched WT (Supplementary Figure S3-S4). Its growth loss at the highest irradiance therefore occurred without any detectable constraint within the electron transport chain (Fig. 9).

**Fig. 9.**
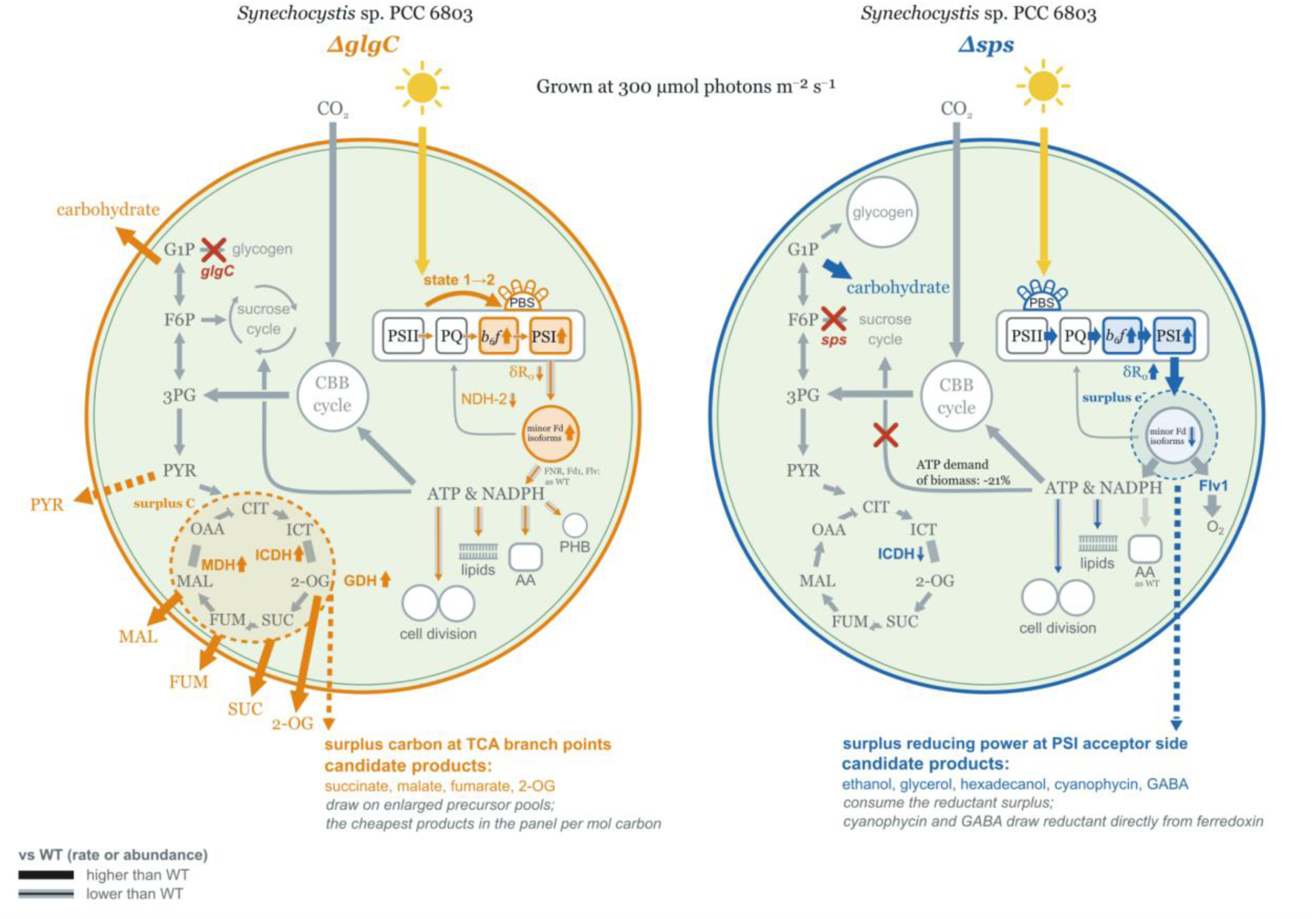
Proposed allocation of carbon and reducing power in *Synechocystis* sp. PCC 6803 Δ*glgC* (left, orange) and Δ*sps* (right, blue) after cultivation at 300 µmol photons m^−2^ s^−1^; each deletion is marked by a red cross. Carbon fixed in the Calvin–Benson–Bassham (CBB) cycle enters at 3-phosphoglycerate (3PG) and is partitioned upwards towards glucose-1-phosphate (G1P) and downwards through lower glycolysis into the TCA cycle. Line thickness denotes the difference from the wild type (WT), whether of a process, a flow or a protein abundance: thick lines are higher, thin lines on a pale WT reference band are lower; upward and downward arrowheads beside labels denote protein abundance, reporting how much enzyme or carrier is present but not the flux through it. Δ*glgC* cannot store carbon as glycogen, releases unidentified carbohydrates, and excretes malate (MAL), fumarate (FUM), succinate (SUC) and 2-oxoglutarate (2-OG); the dashed pyruvate (PYR) arrow indicates highly variable excretion that did not differ significantly from WT (Fig. 3). Isocitrate dehydrogenase (ICDH), malate dehydrogenase (MDH) and NADP-specific glutamate dehydrogenase (GDH) were more abundant in Δ*glgC*. Δ*sps* synthesizes glycogen, excretes no organic acids and reduces ICDH. In the photosynthetic electron transport chain (PSET) both strains increased cytochrome *b*_6_*f* and photosystem I (PSI). Δ*sps* increased PSET proteins more strongly, which also raised δR_0_, the efficiency of electron transfer from plastoquinol to the terminal PSI acceptors. Δ*glgC* lowered δR_0_, shifted excitation away from PSII through a State 1→2 transition, and reduced NDH-2. The strains further diverged downstream of PSI: Δ*glgC* accumulated the minor ferredoxin (Fd) isoforms while the major isoform Fd1, FNR and the flavodiiron proteins (Flv) remained at the WT level, so the carrier pool grew without its consumers. In Δ*sps* the same minor isoforms were less abundant but Flv1, directing electrons to O_2_, was upregulated. Removing the ATP-consuming sucrose cycle in Δ*sps* (crossed arrow from ATP & NADPH) lowers the ATP demand of biomass by approximately 21% at unchanged reductant demand (FBA; Table 1). Both strains reduced cell division (growth) and relative lipid content. Amino acids (AA), reduced in Δ*glgC* and at the WT level in Δ*sps*, denote amino-acid transport proteins. Polyhydroxybutyrate (PHB) synthesis proteins were reduced in Δ*glgC*. Dashed rings mark the predicted metabolic surpluses: carbon at TCA branch points and electrons (reducing power) at the PSI acceptor side; dashed arrows link each surplus to the candidate products listed below the corresponding cell. Arrow length and position reflect network topology, not biosynthetic cost; product costs are provided in Table 1. Intracellular pools of hexose phosphates, sucrose, TCA-cycle intermediates and adenylates, and the redox state of the Fd pool, were not measured here. Abbreviations: CIT, citrate; F6P, fructose-6-phosphate; FNR, ferredoxin:NADP⁺ oxidoreductase; GABA, γ-aminobutyric acid; ICT, isocitrate; OAA, oxaloacetate; PBS, phycobilisome; PQ, plastoquinone; PSI/PSII, photosystem I/II; TCA, tricarboxylic acid.

The *ΔglgC* phenotype is consistent with previous reports on glycogen-deficient cyanobacteria, including growth saturation at a lower light intensity than WT, reduced tolerance to environmental stress, and only a narrow window of light intensities between optimal and light-inhibited growth [72–74]. This steep growth suppression has now been observed in several glycogen-deficient strains, however, it is condition-dependent: *Synechocystis ΔglgC* grows comparably to WT under continuous illumination at moderate irradiance [69], and the sensitivity reported by Hofer et al. emerged under diurnal rather than constant light [74]. On the other hand, for *Δsps*, no comparable photophysiological characterization has been reported up to date. The strain has been described in terms of growth rate, sucrose content and cellular energy charge in the absence of salt [5], and in terms of salt tolerance under hyperosmotic conditions [75,76], but its photosynthetic performance across a light gradient is reported here for the first time. The beneficial irradiance range was about 100 µmol photons m^−2^ s^−1^ narrower in *ΔglgC* than in *Δsps* (Fig. 1).

This points to the central role of glycogen as one of the main routes buffering surplus carbon and energy. In nutrient-replete *Synechocystis*, glycogen represents up to 25% of cellular dry weight [24] whereas unicellular diazotrophs accumulate far larger pools over each diel cycle [77–79]. Without glycogen synthesis, that carbon and energy must be allocated elsewhere, and could in principle be directed into heterologous products. In practice, the gain is narrow. In the accompanying study, a *ΔglgC* strain expressing EFE produced more ethylene than the same enzyme in WT at 200 µmol photons m^−2^ s^−1^, and not at 100 or 300, while its growth was compromised across the upper part of the light gradient [22]. Comparing the two backgrounds under identical conditions, as done here, therefore provides a basis for assessing the condition-dependent effects of carbon-sink perturbations and for identifying metabolic trade-offs relevant to strain design.

### 4.2 An enlarged ferredoxin pool in *ΔglgC* and increased Flv1 abundance in *Δsps* indicate different routes for the surplus reducing power

Neither strain increased any carbon sink sufficiently to stabilize growth above its irradiance threshold. OCP-dependent quenching remained negligible in both strains (Fig. 6-7), the lipid pool downregulated rather than expanded (Supplementary Figure S1), PHB synthesis proteins declined in *ΔglgC*, and the bidirectional NiFe-hydrogenase HoxH, a valve for low-potential electrons that the Calvin–Benson–Bassham cycle cannot accept, was reduced in both strains (Supplementary Table S1). Yet each strain still lost growth above its threshold (Fig. 1). suggesting that the remaining sinks did not absorb the surplus. These sinks also differ in how much reductant they consume per carbon: 2.8 mol NAD(P)H-eq for a C12 fatty acid, 2.0 for glycogen and sucrose, and 1.8 for succinate (Table 1). *ΔglgC* exported TCA-cycle acids (Fig. 3), which consume the least reductant per carbon, and neither strain increased lipid synthesis, which consumes the most. Even an engineered sink need not take up all the spare capacity of the electron transport chain: in *Synechococcus elongatus*, a sucrose pathway and a cytochrome P450 each improved photosynthesis, and their effects added together, showing that the first sink had not consumed everything the chain could supply [80].

Which alternative sink absorbs the surplus appears to depend on nutrient status. Lipid synthesis, proposed as an intracellular sink for surplus reductant [81], was used by neither deletion strain. Both reduced their lipid pool under high light while increasing unsaturation (Supplementary Figure S1), consistent with membrane acclimation to high light [82] rather than with reductant disposal. That pattern is not specific to cyanobacteria. Blocking starch synthesis in *Chlamydomonas reinhardtii* redirects carbon into triacylglycerol only under nitrogen deprivation [83]; with nutrients replete, the starchless *sta6* mutant upregulated neither lipid nor protein and lost electron transport above a threshold irradiance [84]. PHB behaves similarly: a *ΔglgC* mutant of *Synechocystis* redirected carbon into PHB under nitrogen starvation [85], whereas in nitrogen-replete cultures studied here PhaP and PhaE proteins declined (Supplementary Table S1). Across these previous studies, an alternative sink thus absorbed the carbon and energy surplus only when the cells were nutrient limited.

The two strains then diverge in where the surplus accumulates and how it is handled. In *ΔglgC*, the constraint is visible throughout the chain below the plastoquinone pool (Section 3.4), and only one result appears to contradict it - PSII photochemical efficiency was the highest of all strains (Supplementary Figure S3) However, the two parameters report different things: φP_0_ is measured after dark acclimation and reports potential electron flow, whereas under growth irradiance the input to PSII was limited upstream by the State 1→2 transition (Fig. 6). A similar effect has been shown previously [58,86,87]. *ΔglgC* also accumulated more soluble electron carriers downstream PSI, without upregulating the enzymes that consume reduced ferredoxin (FNR, Fd1, NDH-2 or flavodiiron proteins; Fig. 7), and despite reduced rETR under actinic illumination and the lowest fraction of open PSII reaction centers of all strains (Fig. 6, Supplementary Figure S4). We therefore propose a buffering role for ferredoxin: with glycogen synthesis absent, a larger pool of soluble carriers can hold and re-route more electrons, relieving limitation at the PSI acceptor side. Such a buffer is also required for the continuous excretion of organic acids, which consumes reducing power even at the lowest electron transport rate. This is an interpretation of protein abundance; neither the ferredoxin redox state nor the flux through these carriers was measured here.

*Δsps* presents the opposite situation. Its electron transport chain performed at or above the WT level at every point measured (Figs. 4-5, Supplementary Figures S2-S4), yet it still lost growth above 200 µmol photons m^−2^ s^−1^ (Fig. 1), so electrons continued to flow without reaching biomass. The proteome suggests where these electrons were directed: *Δsps* upregulated cytochrome *b_6_f*, PSI and Flv1 (Fig. 7). Flv1/Flv3 are dispensable in *Synechocystis* under constant illumination and become critical only under fluctuating light [17], so Flv1 induction here is consistent with a redox imbalance specific to this strain, although protein abundance does not establish the flux. Removing the ATP-consuming sucrose cycle lowers the cellular ATP demand relative to NADPH [5], and Flv1-mediated pseudocyclic flow consumes reductant without producing NADPH, which helps to maintain that balance [13,14].

The two deletions therefore leave distinct metabolic surpluses: carbon at TCA-cycle branch points in *ΔglgC* and reducing power at the PSI acceptor side in *Δsps*. Whether either can be captured by a product pathway is examined in the following section.

### 4.3 *Δsps* offers a stoichiometric advantage for production, *ΔglgC* a kinetic one

The two backgrounds are supported by different kinds of evidence. For *Δsps*, model and physiology agree on every point the stoichiometric argument requires: the deletion released ATP rather than carbon, electron transport capacity was retained, and the predicted cofactor imbalance appeared as Flv1 induction (Section 4.2). Reduced products are therefore the ones that would consume this flow productively instead of venting it to O_2_.

Three considerations limit this agreement. First, the sucrose-cycle flux in the model was fitted to reproduce the measured growth advantage at low light, so the predictions and the measurements are not fully independent. Second, the simulations were run at 100 and 200 µmol photons m^−2^ s^−1^, both below the irradiance at which *Δsps* loses growth. Third, carboxylation in the model is bounded only by the photon budget, so the predicted increase in CO₂ fixation during production assumes that neither Rubisco nor the carbon-concentrating mechanism is itself limiting. More generally, the model has no means of representing what limits *Δsps* at 300 µmol photons m^−2^ s^−1^. Its electron transport chain performed at or above the WT level at every point measured, so the growth loss is not explained by a PSET constraint. The diversion of absorbed light to Flv1-mediated flow to O_2_ (Fig. 7), which contributes to neither growth nor product formation, remains the most plausible explanation, but the model contains no term for it.

For *ΔglgC*, the argument is different in kind. The model finds no advantage for this background because it accounts only for pathway stoichiometry, which the *glgC* deletion barely changes (Section 3.9). What distinguishes the strain is that its surplus carbon accumulates as specific metabolites rather than as a storage polymer, and that several of those metabolites are substrates of heterologous pathways. Higher substrate concentrations drive higher flux, so a pathway introduced at one of these nodes would operate from an enlarged pool. This is a kinetic effect, and a model that assumes every pathway runs at its stoichiometric optimum regardless of metabolite concentrations cannot represent it.

### 4.4 Product, cultivation conditions and design objective decide which background is advantageous

Whether the enlarged substrate pools translate into product formation varies by pathway and by condition. Improved yields in glycogen-deficient backgrounds have been reported for lactate [88], isobutanol [89], ethanol in a *ΔglgCΔphaCE* strain [85], or organic acids themselves [90]. In *Synechococcus* sp. PCC 7002, by contrast, terpenoid yield per unit biomass was the same in the *ΔglgC* background as in the wild type, and the excreted organic acids were not detectably routed into terpenoid metabolism [91]. Likewise, lauric acid production in the same background was not improved [72]. The products that benefited were drawn from central metabolism by pathways that export their product continuously, whereas the terpenoid and fatty-acid routes draw on pools under tighter regulatory control. An enlarged substrate pool therefore raises flux only where the pathway is able to accept it.

Cultivation conditions matter as much as the pathway. In the companion study, ethylene production in a *ΔglgC+EFE* strain exceeded that of the *EFE* strain at 200 µmol photons m^−2^ s^−1^, but the two strains were equivalent at both 100 and 300 µmol photons m^−2^ s^−1^ [22]. Under nitrogen limitation the same combination produced less ethylene than *EFE*, despite elevated intracellular 2-oxoglutarate [92]. The advantage of the *ΔglgC* background is therefore bounded on both sides: irradiance must be high enough that fixed carbon exceeds what the remaining native sinks consume, yet low enough that the strain has not entered the steep growth suppression characteristic of this background (Fig. 1).

The two deletions also illustrate that the direction of a useful intervention depends on what is being optimized. Removing the sucrose cycle frees ATP, improving both efficiency and the growth attainable alongside production. The same change, however, brings the ATP demand of biomass closer to what linear electron transport supplies, and thereby weakens the imbalance that would otherwise force reductant into the product rather than into biomass. Deletion of *flv3* lowered the intracellular ATP:NADPH ratio and shifted carbon partitioning accordingly [18]. Removing the sucrose cycle shifts the same ratio, but by lowering ATP demand rather than by altering electron partitioning. In a *Δsps* strain carrying a reduced product, limiting flavodiiron-mediated flow would therefore be expected to leave more of the reductant surplus available to the product. Flv1 increased, however, at the irradiance where growth began to decline, so this route was recruited precisely where the surplus was largest; restricting it could deepen the constraint rather than relieve it. This combination has not been tested.

Removing the sucrose cycle is in this sense the opposite of the intervention proposed by Erdrich et al. (2014). The authors argued that increased ATP turnover, for example through an ATP-consuming futile cycle, should be a target in designs for maximum yield, because lowering the ATP:NADPH ratio delivered by electron transport forces the product to act as a sink for the excess reductant. The two approaches optimize different quantities and are therefore compatible: the deletion raises the growth attainable alongside production, whereas added ATP turnover raises yield per unit of reductant. Whether removing the cycle is beneficial depends on the design objective rather than on the strain alone.

Three limitations should be noted. First, the quantities on which the mechanistic interpretation relies were not measured here: the intracellular pools of sucrose, hexose phosphates, citrate, isocitrate and 2-oxoglutarate, the adenylate pools and energy charge, and the redox state of the ferredoxin pool. The sucrose and energy-charge phenotype of *Δsps* has been established previously [5], but the interpretations offered above relies on protein abundances, extracellular metabolite profiles and fluorescence proxies rather than on measured pools or fluxes. Second, no heterologous pathway was expressed in either background here, so the comparison reflects the resources each background could make available rather than production actually achieved. For *ΔglgC* this gap is partly closed by the companion study [22]. For *Δsps* it remains open, since both the predicted stoichiometric advantage and the proposed benefit of restricting flavodiiron-mediated flow rest on model predictions and protein abundances. Third, high rates of electron withdrawal have proven difficult to sustain for more than about a day, whereas slower withdrawal gives a lower conversion rate but keeps the cells stable for far longer [93]. Expressing a reduced product in the *Δsps* background, with and without restriction of flavodiiron-mediated flow, would test the predictions made here directly, and constraining the model to the measured rates of organic-acid excretion would quantify how much fixed carbon and absorbed light *ΔglgC* loses through overflow.

## 5. Conclusions

Removing a carbon store and removing an ATP-consuming cycle are both described as sink removal, but the two interventions are not equivalent. Both strains tested here accelerated growth under light limitation and lost growth under high light, but for different reasons. In *ΔglgC*, the constraint on photosynthesis was relocated rather than relieved, to the acceptor side of the plastoquinone pool; in *Δsps*, electron transport remained at or above the WT level throughout the chain, so its growth loss arises downstream of the light reactions. Each deletion therefore leaves a different kind of surplus: carbon at TCA-cycle branch points in *ΔglgC*, reducing power at the PSI acceptor side in *Δsps*. These differences define distinct opportunities for supporting product synthesis.

For *Δsps*, FBA identifies a stoichiometric advantage across every product that both backgrounds can form. Removing the sucrose cycle lowers the ATP requirement for biomass synthesis by approximately 21%, which allows *Δsps* to retain 1-9% more of its own growth rate during product formation than WT (most products fall between 3-5%). The advantage arises from the altered ATP economy of the background rather than from product-specific stoichiometry, so chassis selection is largely independent of product choice at this level of analysis. The physiological evidence defines its limit: Flv1 abundance increased exactly where growth began to decline, and because electron transport was unimpaired at that irradiance, those electrons appear to reach O_2_ rather than biomass. The opportunity in *Δsps* is therefore to direct this reductant into a product pathway able to compete with the endogenous electron valve, while retaining the wider irradiance range over which this background grows.

For *ΔglgC*, the model predicts no advantage over WT, because removing glycogen from the biomass composition leaves the ATP and reductant requirements of growth almost unchanged. Its distinguishing feature lies elsewhere: the accumulation and export of TCA-cycle intermediates that can serve as substrates for heterologous pathways. This is a kinetic rather than a stoichiometric advantage, and realizing it depends on pathway accessibility and sustained flux rather than on precursor abundance alone, consistent with the published record, in which glycogen-deficient backgrounds improved some organic acids and alcohols but not terpenoids or fatty acids. The advantage is also restricted to a narrow operating window: irradiance must be high enough to generate surplus carbon but below the threshold at which growth collapses, which the companion study places around 200 µmol photons m^−2^ s^−1^ for low-density cultures [22].

Stoichiometry quantifies what a product costs, whereas physiology shows where the surplus arises, whether it can be routed into a product, and over what range of conditions it persists. Neither deletion is therefore inherently beneficial: which background to choose follows from the product, not from the fact that a native sink has been removed. By comparing *ΔglgC* and *Δsps* side by side across an irradiance gradient, this study separates the consequences of removing a carbon store from those of removing an ATP-consuming cycle, and yields two testable predictions: that a reduced product in *Δsps* can compete with flavodiiron-mediated flow for the reductant surplus, and that a pathway branching at a TCA-cycle node in *ΔglgC* can draw on an enlarged precursor pool.

## Data availability statement

The mass spectrometry proteomics data generated in this study are available via the ProteomeXchange Consortium and the PRIDE partner repository under the dataset identifier PXD076169. The data behind every figure of this study are archived at <u>10.5281/zenodo.24759472</u>, including the per-culture values, the plotted means with standard deviations and replicate numbers, the complete statistical output with the script that regenerates it, and a notebook that redraws the figures. The chlorophyll-fluorescence analysis pipeline is archived at <u>10.5281/zenodo.21916564</u> and available for free use at https://www.cyano.tools/. The base reconstruction iRH783 is available at https://github.com/krotlkpt/syn6803, and the extended reconstruction used here, its input constraints and the scripts generating respective figures and tables are available at https://github.com/krotlkpt/D_sps_FBA and are also archived at <u>10.5281/zenodo.24689245</u>. The model can also be inspected and simulated interactively at https://www.cyano.tools/FBA. All other data are included in the article and its Supplementary Material.

## Generative AI statement

The authors declare that generative AI was used in the creation of this manuscript. Anthropic’s Claude was used to assist with data analysis and statistical evaluation and with drafting and editing of the manuscript text. All AI-assisted analyses and text were reviewed, verified against the primary data, and edited by the authors, who take full responsibility for the content of the published article.

## Author Contributions

TZa conceived and designed the study, performed the cultivation and chlorophyll fluorescence experiments, developed the analysis software, curated the data, performed the formal analysis, prepared the figures, supervised and administered the project, acquired funding and resources, and wrote the original draft. JS performed experiments, developed methodology, validated the results and provided resources. HL performed experiments, developed methodology and validated the results. TZl developed methodology, validated the results and curated the data. TD developed methodology. RSa performed the statistical analysis, developed analysis software, validated the results, curated the data and prepared figures. MČ and MB performed the quantitative proteomics and the analysis of the proteomic data. ML performed the FTIR analysis and the analysis of the corresponding data. RH and RSt performed the flux balance analysis and developed and validated the metabolic model. JČ and JY conceived the study and acquired funding. All authors contributed to revising the manuscript and read and approved the final version.

## References

1. Grund M, Jakob T, Wilhelm C, Bühler B, Schmid A. Electron balancing under different sink conditions reveals positive effects on photon efficiency and metabolic activity of sp. PCC 6803. Biotechnol Biofuels. 2019;12:43.

2. Grund M, Jakob T, Toepel J, Schmid A, Wilhelm C, Bühler B. Heterologous Lactate Synthesis in sp. Strain PCC 6803 Causes a Growth Condition-Dependent Carbon Sink Effect. Appl Environ Microbiol. 2022;88:e0006322.

3. Abramson BW, Kachel B, Kramer DM, Ducat DC. Increased Photochemical Efficiency in Cyanobacteria via an Engineered Sucrose Sink. Plant Cell Physiol. 2016;57:2451–60.

4. Hubáček M, Wey LT, Kourist R, Malihan-Yap L, Nikkanen L, Allahverdiyeva Y. Strong heterologous electron sink outcompetes alternative electron transport pathways in photosynthesis. Plant J. 2024;119:2500–13.

5. Cantrell M, Cano M, Sebesta J, Paddock T, Xiong W, Chou KJ, et al. Manipulation of glycogen and sucrose synthesis increases photosynthetic productivity in cyanobacteria. Front Microbiol. 2023;14:1124274.

6. Rabouille S, Campbell DA, Masuda T, Zavřel T, Bernát G, Polerecky L, et al. Electron & biomass dynamics of Cyanothece under interacting nitrogen & carbon limitations. Front Microbiol. Frontiers Media SA; 2021;12:617802.

7. Kirsch F, Klähn S, Hagemann M. Salt-Regulated Accumulation of the Compatible Solutes Sucrose and Glucosylglycerol in Cyanobacteria and Its Biotechnological Potential. Front Microbiol. 2019;10:2139.

8. Shinde S, Zhang X, Singapuri SP, Kalra I, Liu X, Morgan-Kiss RM, et al. Glycogen Metabolism Supports Photosynthesis Start through the Oxidative Pentose Phosphate Pathway in Cyanobacteria. Plant Physiol. 2020;182:507–17.

9. Gründel M, Scheunemann R, Lockau W, Zilliges Y. Impaired glycogen synthesis causes metabolic overflow reactions and affects stress responses in the cyanobacterium Synechocystis sp. PCC 6803. Microbiology (Reading). 2012;158:3032–43.

10. Carrieri D, Paddock T, Maness P-C, Seibert M, Yu J. Photo-catalytic conversion of carbon dioxide to organic acids by a recombinant cyanobacterium incapable of glycogen storage. Energy Environ Sci. Royal Society of Chemistry (RSC); 2012;5:9457.

11. Cano M, Holland SC, Artier J, Burnap RL, Ghirardi M, Morgan JA, et al. Glycogen Synthesis and Metabolite Overflow Contribute to Energy Balancing in Cyanobacteria. Cell Rep. 2018;23:667–72.

12. Kramer DM, Evans JR. The importance of energy balance in improving photosynthetic productivity. Plant Physiol. 2011;155:70–8.

13. Theune ML, Hildebrandt S, Steffen-Heins A, Bilger W, Gutekunst K, Appel J. In-vivo quantification of electron flow through photosystem I - Cyclic electron transport makes up about 35% in a cyanobacterium. Biochim Biophys Acta Bioenerg. 2021;1862:148353.

14. Höper R, Komkova D, Zavřel T, Steuer R. A quantitative description of light-limited cyanobacterial growth using flux balance analysis. PLoS Comput Biol. 2024;20:e1012280.

15. Nogales J, Gudmundsson S, Knight EM, Palsson BO, Thiele I. Detailing the optimality of photosynthesis in cyanobacteria through systems biology analysis. Proc Natl Acad Sci U S A. 2012;109:2678–83.

16. Kugler A, Stensjö K. Optimal energy and redox metabolism in the cyanobacterium Synechocystis sp. PCC 6803. NPJ Syst Biol Appl. 2023;9:47.

17. Allahverdiyeva Y, Mustila H, Ermakova M, Bersanini L, Richaud P, Ajlani G, et al. Flavodiiron proteins Flv1 and Flv3 enable cyanobacterial growth and photosynthesis under fluctuating light. Proc Natl Acad Sci U S A. 2013;110:4111–6.

18. Thiel K, Patrikainen P, Nagy C, Fitzpatrick D, Pope N, Aro E-M, et al. Redirecting photosynthetic electron flux in the cyanobacterium Synechocystis sp. PCC 6803 by the deletion of flavodiiron protein Flv3. Microb Cell Fact. 2019;18:189.

19. Nikkanen L, Solymosi D, Jokel M, Allahverdiyeva Y. Regulatory electron transport pathways of photosynthesis in cyanobacteria and microalgae: Recent advances and biotechnological prospects. Physiol Plant. 2021;173:514–25.

20. Assil-Companioni L, Büchsenschütz HC, Solymosi D, Dyczmons-Nowaczyk NG, Bauer KKF, Wallner S, et al. Engineering of NADPH Supply Boosts Photosynthesis-Driven Biotransformations. ACS Catal. 2020;10:11864–77.

21. Erdrich P, Knoop H, Steuer R, Klamt S. Cyanobacterial biofuels: new insights and strain design strategies revealed by computational modeling. Microb Cell Fact. 2014;13:128.

22. Zavřel T, Sebesta J, Lee H, Zlámal T, Danišová T, Sándor R, et al. Glycogen removal enhances ethylene production in *Synechocystis* sp. PCC 6803 but exposes a 2-oxoglutarate–GS-GOGAT–phosphate constraint [Internet]. bioRxiv. bioRxiv; 2026. 10.64898/2026.10.25.761650

23. Rippka R, Stanier RY, Deruelles J, Herdman M, Waterbury JB. Generic assignments, strain histories and properties of pure cultures of Cyanobacteria. Microbiology. Microbiology Society; 1979;111:1–61.

24. Zavřel T, Faizi M, Loureiro C, Poschmann G, Stühler K, Sinetova M, et al. Quantitative insights into the cyanobacterial cell economy. Elife [Internet]. 2019;8. 10.7554/eLife.42508

25. Platt T, Gallegos CL, Harrison WG. Photoinhibition of photosynthesis in natural assemblages of marine phytoplankton. 1980 [cited 2026 June 9];38. https://elischolar.library.yale.edu/journal_of_marine_research/1525. Accessed 9 June 2026

26. Ralph PJ, Gademann R. Rapid light curves: A powerful tool to assess photosynthetic activity. Aquat Bot. Elsevier BV; 2005;82:222–37.

27. Stirbet A, Lazár D, Kromdijk J, Govindjee G. Chlorophyll a fluorescence induction: Can just a one-second measurement be used to quantify abiotic stress responses? Photosynthetica. Institute of Experimental Botany; 2018;56:86–104.

28. Zavřel T. CyanoTools – a web-based toolkit for cyanobacteria, algae, and plants research [Internet]. Zenodo; 2026. 10.5281/ZENODO.21916564

29. Zavřel T, Sinetova M, Červený J. Measurement of chlorophyll a and carotenoids concentration in Cyanobacteria. Bio Protoc [Internet]. Bio-Protocol, LLC; 2015;5. 10.21769/bioprotoc.1467

30. Zavřel T, Očenášová P, Sinetova MA, Červený J. Determination of Storage (Starch/Glycogen) and Total Saccharides Content in Algae and Cyanobacteria by a Phenol-Sulfuric Acid Method. Bio Protoc. 2018;8:e2966.

31. Felcmanová K, Lukeš M, Kotabová E, Lawrenz E, Halsey KH, Prášil O. Carbon use efficiencies and allocation strategies in Prochlorococcus marinus strain PCC 9511 during nitrogen-limited growth. Photosynth Res. 2017;134:71–82.

32. Berková V, Berka M, Kuzmenko M, Koukalová Š, Bílek O, Novák J, et al. Altered cytokinin signaling drives plant drought resilience through lipid remodeling, nutrient homeostasis, cell wall reinforcement, and modulation of biotic stress-associated pathways. Plant Physiol Biochem. 2026;235:111402.

33. Dorfer V, Pichler P, Stranzl T, Stadlmann J, Taus T, Winkler S, et al. MS Amanda, a universal identification algorithm optimized for high accuracy tandem mass spectra. J Proteome Res. 2014;13:3679–84.

34. Kong AT, Leprevost FV, Avtonomov DM, Mellacheruvu D, Nesvizhskii AI. MSFragger: ultrafast and comprehensive peptide identification in mass spectrometry-based proteomics. Nat Methods. Springer Science and Business Media LLC; 2017;14:513–20.

35. Perez-Riverol Y, Bai J, Bandla C, García-Seisdedos D, Hewapathirana S, Kamatchinathan S, et al. The PRIDE database resources in 2022: a hub for mass spectrometry-based proteomics evidences. Nucleic Acids Res. 2022;50:D543–52.

36. Dufková H, Berka M, Psota V, Brzobohatý B, Černý M. Environmental impacts on barley grain composition and longevity. J Exp Bot. 2023;74:1609–28.

37. Pino LK, Searle BC, Bollinger JG, Nunn B, MacLean B, MacCoss MJ. The Skyline ecosystem: Informatics for quantitative mass spectrometry proteomics. Mass Spectrom Rev. 2020;39:229–44.

38. Copeland RA, Zhou S, Schaperdoth I, Shoda TKC, Bollinger JM Jr, Krebs C. Hybrid radical-polar pathway for excision of ethylene from 2-oxoglutarate by an iron oxygenase. Science. 2021;373:1489–93.

39. Omata T, Takahashi Y, Yamaguchi O, Nishimura T. Structure, function and regulation of the cyanobacterial high-affinity bicarbonate transporter, BCT1. Funct Plant Biol. 2002;29:151–9.

40. Wobbrock JO, Findlater L, Gergle D, Higgins JJ. The aligned rank transform for nonparametric factorial analyses using only anova procedures. Proceedings of the SIGCHI Conference on Human Factors in Computing Systems [Internet]. New York, NY, USA: ACM; 2011. 10.1145/1978942.1978963

41. Kay M, Elkin L, Higgins JJ, Wobbrock JO. mjskay/ARTool: ARTool 0.11.2 [Internet]. Zenodo; 2025. 10.5281/ZENODO.594511

42. Elkin LA, Kay M, Higgins JJ, Wobbrock JO. An Aligned Rank Transform procedure for multifactor contrast tests [Internet]. arXiv [stat.ME]. 2021. 10.48550/arXiv.2102.11824

43. Velmurugan R, Incharoensakdi A. Heterologous Expression of Ethanol Synthesis Pathway in Glycogen Deficient PCC 7942 Resulted in Enhanced Production of Ethanol and Exopolysaccharides. Front Plant Sci. 2020;11:74.

44. Ballicora MA, Iglesias AA, Preiss J. ADP-glucose pyrophosphorylase, a regulatory enzyme for bacterial glycogen synthesis. Microbiol Mol Biol Rev. 2003;67:213–25, table of contents.

45. Lee K, Doello S, Hagemann M, Forchhammer K. Deciphering the tight metabolite-level regulation of glucose-1-phosphate adenylyltransferase (GlgC) for glycogen synthesis in cyanobacteria. FEBS J. 2025;292:759–75.

46. Chubukov V, Uhr M, Le Chat L, Kleijn RJ, Jules M, Link H, et al. Transcriptional regulation is insufficient to explain substrate-induced flux changes in Bacillus subtilis. Mol Syst Biol. 2013;9:709.

47. Hackett SR, Zanotelli VRT, Xu W, Goya J, Park JO, Perlman DH, et al. Systems-level analysis of mechanisms regulating yeast metabolic flux. Science [Internet]. 2016;354. 10.1126/science.aaf2786

48. Jackson SA, Eaton-Rye JJ, Bryant DA, Posewitz MC, Davies FK. Dynamics of Photosynthesis in a Glycogen-Deficient glgC Mutant of Synechococcus sp. Strain PCC 7002. Appl Environ Microbiol. 2015;81:6210–22.

49. Tóth SZ, Schansker G, Strasser RJ. A non-invasive assay of the plastoquinone pool redox state based on the OJIP-transient. Photosynth Res. 2007;93:193–203.

50. Schansker G, Tóth SZ, Strasser RJ. Methylviologen and dibromothymoquinone treatments of pea leaves reveal the role of photosystem I in the Chl a fluorescence rise OJIP. Biochim Biophys Acta. 2005;1706:250–61.

51. Zavřel T, Pohland A-C, Pfennig T, Matuszyńska AB, Tóth SZ, Bernát G, et al. Estimating the redox state of the plastoquinone pool in algae and cyanobacteria via OJIP fluorescence: perspectives and limitations. Photosynth Res. 2026;164:6.

52. Tsimilli-Michael M. Special issue in honour of Prof. Reto J. Strasser - Revisiting JIP-test: An educative review on concepts, assumptions, approximations, definitions and terminology. Photosynthetica. Institute of Experimental Botany; 2020;58:275–92.

53. Kirilovsky D, Kerfeld CA. Cyanobacterial photoprotection by the orange carotenoid protein. Nat Plants. 2016;2:16180.

54. Calzadilla PI, Kirilovsky D. Revisiting cyanobacterial state transitions. Photochem Photobiol Sci. 2020;19:585–603.

55. Huokko T, Muth-Pawlak D, Battchikova N, Allahverdiyeva Y, Aro E-M. Role of Type 2 NAD(P)H Dehydrogenase NdbC in Redox Regulation of Carbon Allocation in. Plant Physiol. 2017;174:1863–80.

56. Helman Y, Tchernov D, Reinhold L, Shibata M, Ogawa T, Schwarz R, et al. Genes encoding A-type flavoproteins are essential for photoreduction of O2 in cyanobacteria. Curr Biol. 2003;13:230–5.

57. Zhang P, Allahverdiyeva Y, Eisenhut M, Aro E-M. Flavodiiron proteins in oxygenic photosynthetic organisms: photoprotection of photosystem II by Flv2 and Flv4 in Synechocystis sp. PCC 6803. PLoS One. 2009;4:e5331.

58. Zavřel T, Pohland A-C, Kis M, Lukeš M, Segečová A, Kovács L, et al. Metabolic cost as a determinant of light quality acclimation: a full-PAR characterization of the CA3 cyanobacterium *Nostoc* sp. CCAP 1453/38 [Internet]. bioRxiv. bioRxiv; 2026. 10.64898/2026.07.27.740936

59. Kisgeropoulos E, Bharadwaj VS, Ledinina A, Lubner CE, Mulder DW, Smolinski SL, et al. Structural and biophysical properties of a [4Fe4S] ferredoxin-like protein from Synechocystis sp. PCC 6803 with a unique two domain structure. J Inorg Biochem. 2024;251:112428.

60. Bibby TS, Nield J, Barber J. Iron deficiency induces the formation of an antenna ring around trimeric photosystem I in cyanobacteria. Nature. 2001;412:743–5.

61. Forchhammer K, Selim KA. Carbon/nitrogen homeostasis control in cyanobacteria. FEMS Microbiol Rev. 2020;44:33–53.

62. Flores E, Frías JE, Rubio LM, Herrero A. Photosynthetic nitrate assimilation in cyanobacteria. Photosynth Res. 2005;83:117–33.

63. Gutekunst K, Chen X, Schreiber K, Kaspar U, Makam S, Appel J. The bidirectional NiFe-hydrogenase in Synechocystis sp. PCC 6803 is reduced by flavodoxin and ferredoxin and is essential under mixotrophic, nitrate-limiting conditions. J Biol Chem. 2014;289:1930–7.

64. Appel J, Phunpruch S, Steinmüller K, Schulz R. The bidirectional hydrogenase of Synechocystis sp. PCC 6803 works as an electron valve during photosynthesis. Arch Microbiol. 2000;173:333–8.

65. Liebermeister W, Noor E, Flamholz A, Davidi D, Bernhardt J, Milo R. Visual account of protein investment in cellular functions. Proc Natl Acad Sci U S A. 2014;111:8488–93.

66. Knoop H, Steuer R. A computational analysis of stoichiometric constraints and trade-offs in cyanobacterial biofuel production. Front Bioeng Biotechnol. 2015;3:47.

67. Fukuda H, Ogawa T, Tazaki M, Nagahama K, Fujii T, Tanase S, et al. Two reactions are simultaneously catalyzed by a single enzyme: the arginine-dependent simultaneous formation of two products, ethylene and succinate, from 2-oxoglutarate by an enzyme from Pseudomonas syringae. Biochem Biophys Res Commun. 1992;188:483–9.

68. Zhang Z, Smart TJ, Choi H, Hardy F, Lohans CT, Abboud MI, et al. Structural and stereoelectronic insights into oxygenase-catalyzed formation of ethylene from 2-oxoglutarate. Proc Natl Acad Sci U S A. 2017;114:4667–72.

69. Alford JT, Becker NS, Rapp J, Kulik A, Kaewbai-Ngam J, Monshupanee T, et al. Controlled Carbon Loss: Threshold-Dependent Overflow Metabolism in sp. PCC 6803. Microorganisms [Internet]. 2025;13. 10.3390/microorganisms13122767

70. Yamamoto C, Toyoshima M, Kitamura S, Ueno Y, Akimoto S, Toya Y, et al. Estimation of linear and cyclic electron flows in photosynthesis based on C-metabolic flux analysis. J Biosci Bioeng. 2021;131:277–82.

71. Choi Y-M, Choi D-H, Lee YQ, Koduru L, Lewis NE, Lakshmanan M, et al. Mitigating biomass composition uncertainties in flux balance analysis using ensemble representations. Comput Struct Biotechnol J. 2023;21:3736–45.

72. Work VH, Melnicki MR, Hill EA, Davies FK, Kucek LA, Beliaev AS, et al. Lauric Acid Production in a Glycogen-Less Strain of Synechococcus sp. PCC 7002. Front Bioeng Biotechnol. 2015;3:48.

73. Chi X, Zhang S, Sun H, Duan Y, Qiao C, Luan G, et al. Adopting a Theophylline-Responsive Riboswitch for Flexible Regulation and Understanding of Glycogen Metabolism in PCC7942. Front Microbiol. 2019;10:551.

74. Hofer JM, Schulze T, Witting L, Laker B, Krueger S, Westhoff P, et al. Glycogen deficiency impairs diurnal energy metabolism and cell division in Synechocystis. Plant Physiol [Internet]. 2026;202. 10.1093/plphys/kiag560

75. Desplats P, Folco E, Salerno GL. Sucrose may play an additional role to that of an osmolyte in Synechocystis sp. PCC 6803 salt-shocked cells. Plant Physiol Biochem. 2005;43:133–8.

76. Ferreira EA, Pacheco CC, Rodrigues JS, Pinto F, Lamosa P, Fuente D, et al. Heterologous Production of Glycine Betaine Using sp. PCC 6803-Based Chassis Lacking Native Compatible Solutes. Front Bioeng Biotechnol. 2021;9:821075.

77. Polerecky L, Masuda T, Eichner M, Rabouille S, Vancová M, Kienhuis MVM, et al. Temporal Patterns and Intra- and Inter-Cellular Variability in Carbon and Nitrogen Assimilation by the Unicellular Cyanobacterium sp. ATCC 51142. Front Microbiol. 2021;12:620915.

78. Stöckel J, Elvitigala TR, Liberton M, Pakrasi HB. Carbon availability affects diurnally controlled processes and cell morphology of Cyanothece 51142. PLoS One. 2013;8:e56887.

79. Pichaiyotinkul P, Ruankaew N, Incharoensakdi A, Monshupanee T. Enhanced polyglucan contents in divergent cyanobacteria under nutrient-deprived photoautotrophy: transcriptional and metabolic changes in response to increased glycogen accumulation in nitrogen-deprived Synechocystis sp. PCC 6803. World J Microbiol Biotechnol. 2022;39:27.

80. Santos-Merino M, Torrado A, Davis GA, Röttig A, Bibby TS, Kramer DM, et al. Improved photosynthetic capacity and photosystem I oxidation via heterologous metabolism engineering in cyanobacteria. Proc Natl Acad Sci U S A [Internet]. 2021;118. 10.1073/pnas.2021523118

81. Zavřel T, Szabó M, Tamburic B, Evenhuis C, Kuzhiumparambil U, Literáková P, et al. Effect of carbon limitation on photosynthetic electron transport in Nannochloropsis oculata. J Photochem Photobiol B. 2018;181:31–43.

82. Los DA, Mironov KS, Allakhverdiev SI. Regulatory role of membrane fluidity in gene expression and physiological functions. Photosynth Res. 2013;116:489–509.

83. Work VH, Radakovits R, Jinkerson RE, Meuser JE, Elliott LG, Vinyard DJ, et al. Increased lipid accumulation in the Chlamydomonas reinhardtii sta7-10 starchless isoamylase mutant and increased carbohydrate synthesis in complemented strains. Eukaryot Cell. 2010;9:1251–61.

84. Krishnan A, Kumaraswamy GK, Vinyard DJ, Gu H, Ananyev G, Posewitz MC, et al. Metabolic and photosynthetic consequences of blocking starch biosynthesis in the green alga Chlamydomonas reinhardtii sta6 mutant. Plant J. 2015;81:947–60.

85. Namakoshi K, Nakajima T, Yoshikawa K, Toya Y, Shimizu H. Combinatorial deletions of glgC and phaCE enhance ethanol production in Synechocystis sp. PCC 6803. J Biotechnol. 2016;239:13–9.

86. Bernát G, Zavřel T, Kotabová E, Kovács L, Steinbach G, Vörös L, et al. Photomorphogenesis in the Picocyanobacterium Includes Increased Phycobilisome Abundance Under Blue Light, Phycobilisome Decoupling Under Near Far-Red Light, and Wavelength-Specific Photoprotective Strategies. Front Plant Sci. 2021;12:612302.

87. Zavřel T, Segečová A, Kovács L, Lukeš M, Novák Z, Pohland A-C, et al. A Comprehensive Study of Light Quality Acclimation in Synechocystis Sp. PCC 6803. Plant Cell Physiol. 2024;65:1285–97.

88. van der Woude AD, Angermayr SA, Puthan Veetil V, Osnato A, Hellingwerf KJ. Carbon sink removal: Increased photosynthetic production of lactic acid by Synechocystis sp. PCC6803 in a glycogen storage mutant. J Biotechnol. 2014;184:100–2.

89. Li X, Shen CR, Liao JC. Isobutanol production as an alternative metabolic sink to rescue the growth deficiency of the glycogen mutant of Synechococcus elongatus PCC 7942. Photosynth Res. 2014;120:301–10.

90. Carrieri D, Broadbent C, Carruth D, Paddock T, Ungerer J, Maness P-C, et al. Enhancing photo-catalytic production of organic acids in the cyanobacterium Synechocystis sp. PCC 6803 ΔglgC, a strain incapable of glycogen storage. Microb Biotechnol. 2015;8:275–80.

91. Davies FK, Work VH, Beliaev AS, Posewitz MC. Engineering Limonene and Bisabolene Production in Wild Type and a Glycogen-Deficient Mutant of Synechococcus sp. PCC 7002. Front Bioeng Biotechnol. 2014;2:21.

92. Veetil VP, Angermayr SA, Hellingwerf KJ. Ethylene production with engineered Synechocystis sp PCC 6803 strains. Microb Cell Fact. 2017;16:34.

93. Tüllinghoff A, Van Looveren L, Toepel J, Bühler B. From Photons to Product - A Quantitative Study on Electron Fluxes in Synechocystis sp. PCC 6803 Applied for Oxygenase Catalysis. Physiol Plant. 2026;178:e71126.

