## Supplementary material for "Glycogen and sucrose-cycle deletions in cyanobacteria shift photosynthetic constraint and production potential"

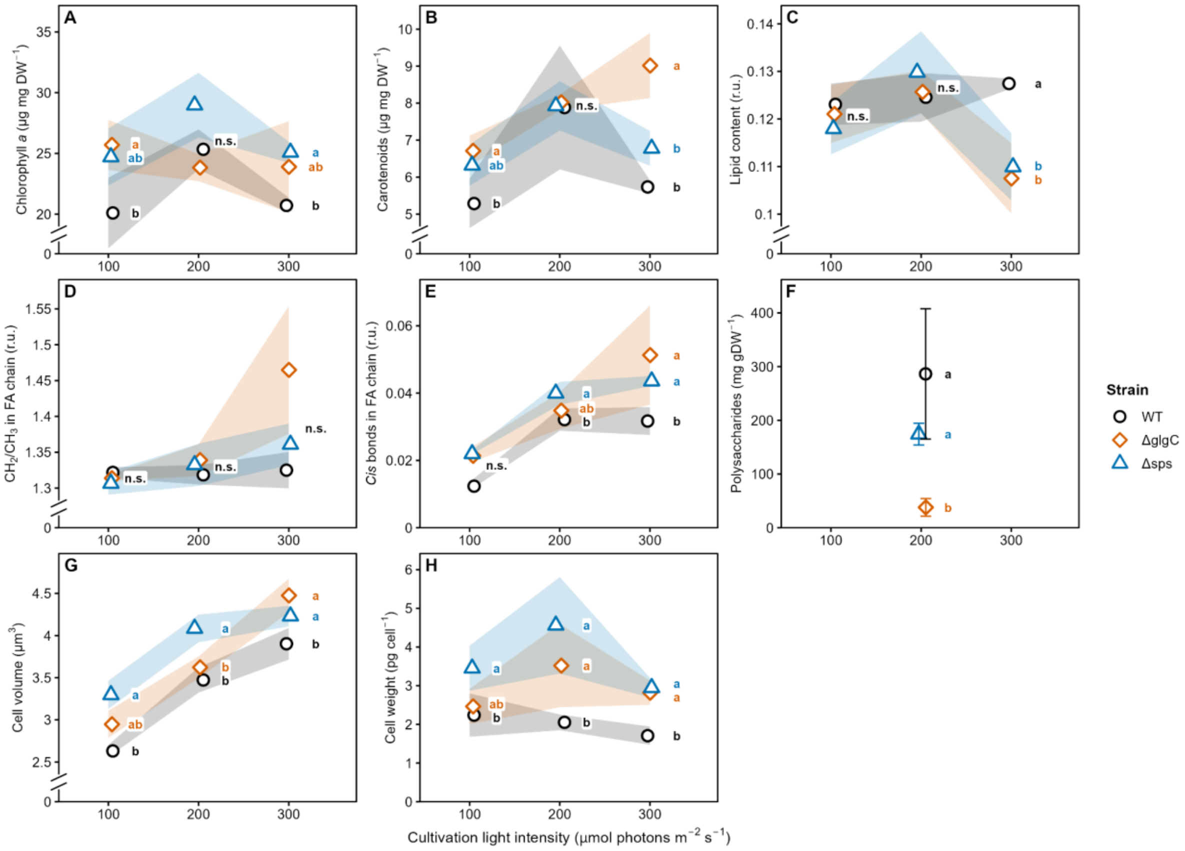



**Figure S1** Pigment content, macromolecular composition and cell parameters of the tested *Synechocystis* strains cultivated at 100–300 µmol photons $m^{-2}$ $s^{-1}$. **(A)** Chlorophyll *a* and **(B)** total carotenoid content per unit dry weight, determined spectrophotometrically. **(C–F)** Relative macromolecular composition determined by FTIR spectroscopy: **(C)** carbohydrate-to-protein ratio, from the band amplitudes at ~1152 $cm^{-1}$ and ~1652 $cm^{-1}$; **(D)** lipid content, from the band at ~1735 $cm^{-1}$ normalised to the protein band at ~1652 $cm^{-1}$; **(E)** ratio of the asymmetric $CH_2$ and $CH_3$ stretching amplitudes (~2925 and ~2960 $cm^{-1}$), used as a proxy for the relative fatty-acid chain length, with higher values corresponding to longer chains; **(F)** relative content of *cis* double bonds in the fatty-acid chains, estimated from the amplitude of the olefinic =C–H stretching band at approximately 3010 $cm^{-1}$. **(G)** Polysaccharide content, determined only for cultures grown at 200 µmol photons $m^{-2}$ $s^{-1}$; the method does not fully distinguish glycogen from other cellular polysaccharides. **(H)** Mean cell volume and **(I)** dry weight per cell. Symbols show averages; ribbons (A–F, H, I) and error bars (G) show the corresponding standard deviations. Letters indicate significant differences between strains within each light intensity ($p < 0.05$); n.s., no significant pairwise differences at the indicated light intensity; $n = 3–4$.

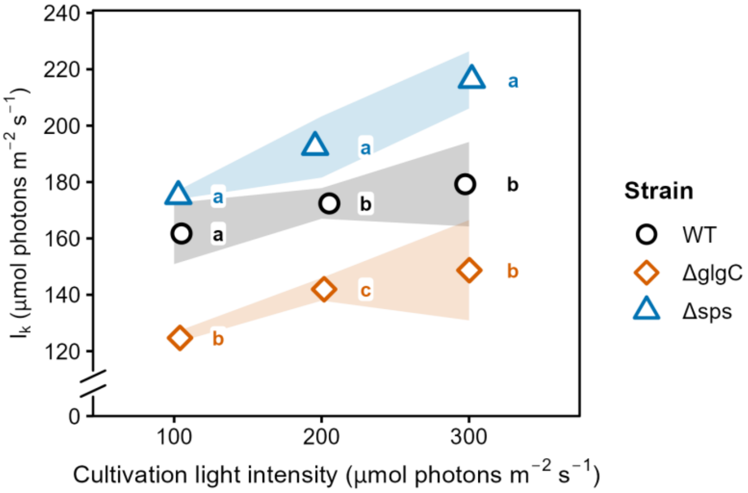


**Figure S2** Light-saturation index $I_k$ of the tested *Synechocystis* strains cultivated at 100–300 μmol photons $m^{-2}$ $s^{-1}$, derived from the rapid light curves and complementing Fig. 4. $I_k$ was obtained from the Platt fit [1] as $rETR_{max}/α$ and indicates the irradiance at which photosynthesis becomes light-saturated. Symbols show mean values and ribbons the corresponding standard deviations. n = 4.

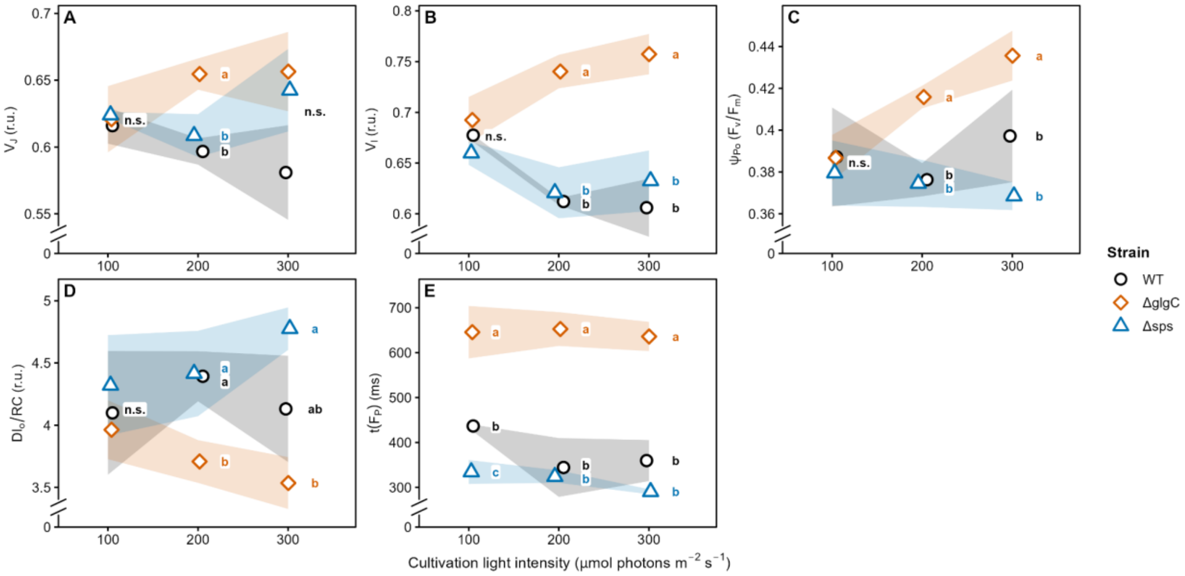



**Figure S3** Additional JIP-test parameters derived from the fast fluorescence-induction (OJIP) transients of the tested *Synechocystis* strains cultivated at 100–300 µmol photons $m^{-2}$ $s^{-1}$, complementing Fig. 5. **(A)** Relative variable fluorescence at the J step ($V_J$; Eq. 5), calculated from the fluorescence level at 2 ms, reporting the redox state of the plastoquinone pool, with higher values indicating a more reduced pool [2,3]. **(B)** Relative variable fluorescence at the I step ($V_I$; Eq. 6), calculated from the fluorescence level at 30 ms. **(C)** Maximum quantum yield of primary photochemistry ($\varphi P_0$; Eq. 8), formally equivalent to $F_V/F_M$ but derived here from the OJIP curves rather than from slow fluorescence induction protocol (Fig. 6). **(D)** Dissipated energy flux per active PSII reaction centre ($DI_0/RC$). Transients were measured after 15 min of dark acclimation. Symbols show mean values and ribbons the corresponding standard deviations; n = 4.

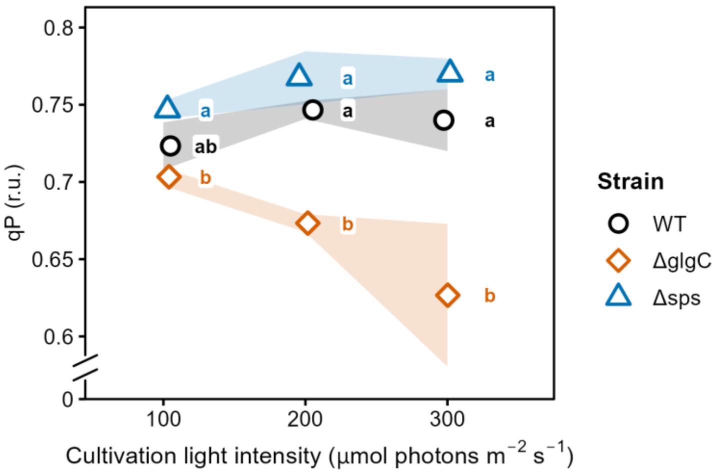



**Figure S4** Coefficient of photochemical quenching ($q_P$; Eq. 3) of the tested *Synechocystis* strains cultivated at 100–300 µmol photons $m^{-2}$ $s^{-1}$, complementing Fig. 6. The parameter $q_P$ reflects the fraction of open PSII reaction centres and was determined after full light acclimation, designated "Lss" by the AquaPen software. Symbols show mean values and ribbons the corresponding standard deviations. n = 4.

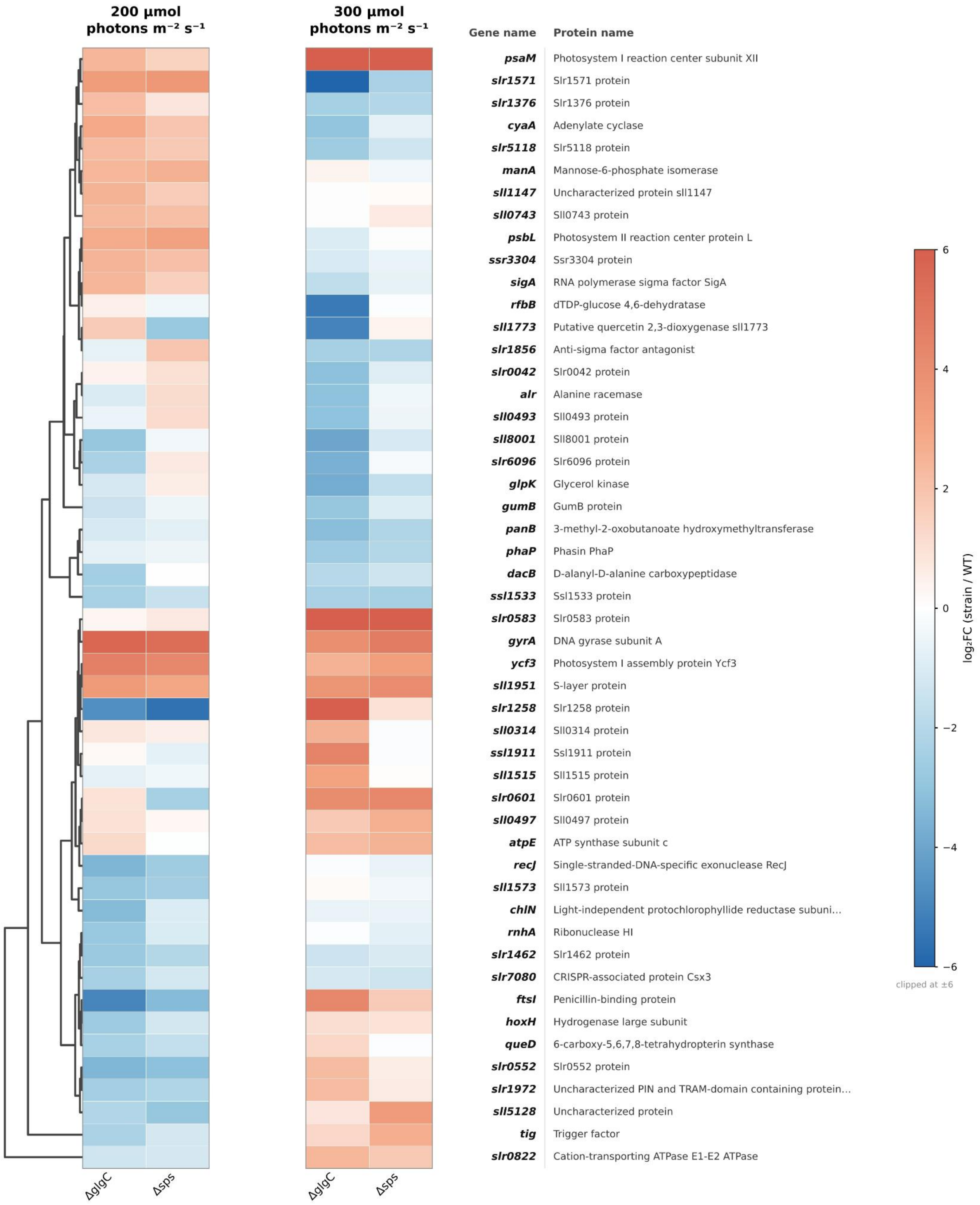



**Figure S5** Top 50 proteins showing the largest abundance change between WT and the *ΔglgC* and *Δsps* *Synechocystis* strains, cultivated at 200 and 300 μmol photons $m^{-2}$ $s^{-1}$. Colour encodes the $\log_2$ fold change of each strain against WT, calculated per biological replicate as $\log_2$(replicate intensity / mean WT intensity) and averaged over four biological replicates, with the two light conditions normalised independently. The scale is clipped at ±6. Rows were ordered by hierarchical clustering (dendrogram on the left) and are annotated with the gene name and the corresponding protein name. White cells indicate proteins that were either identical to WT, or were not quantified in the given strain and light condition. Only proteins with at least two unique peptides, or one unique peptide and at least 10 peptides measured, were considered. Assignment of proteins to functional categories are provided in Supplementary Table S1.

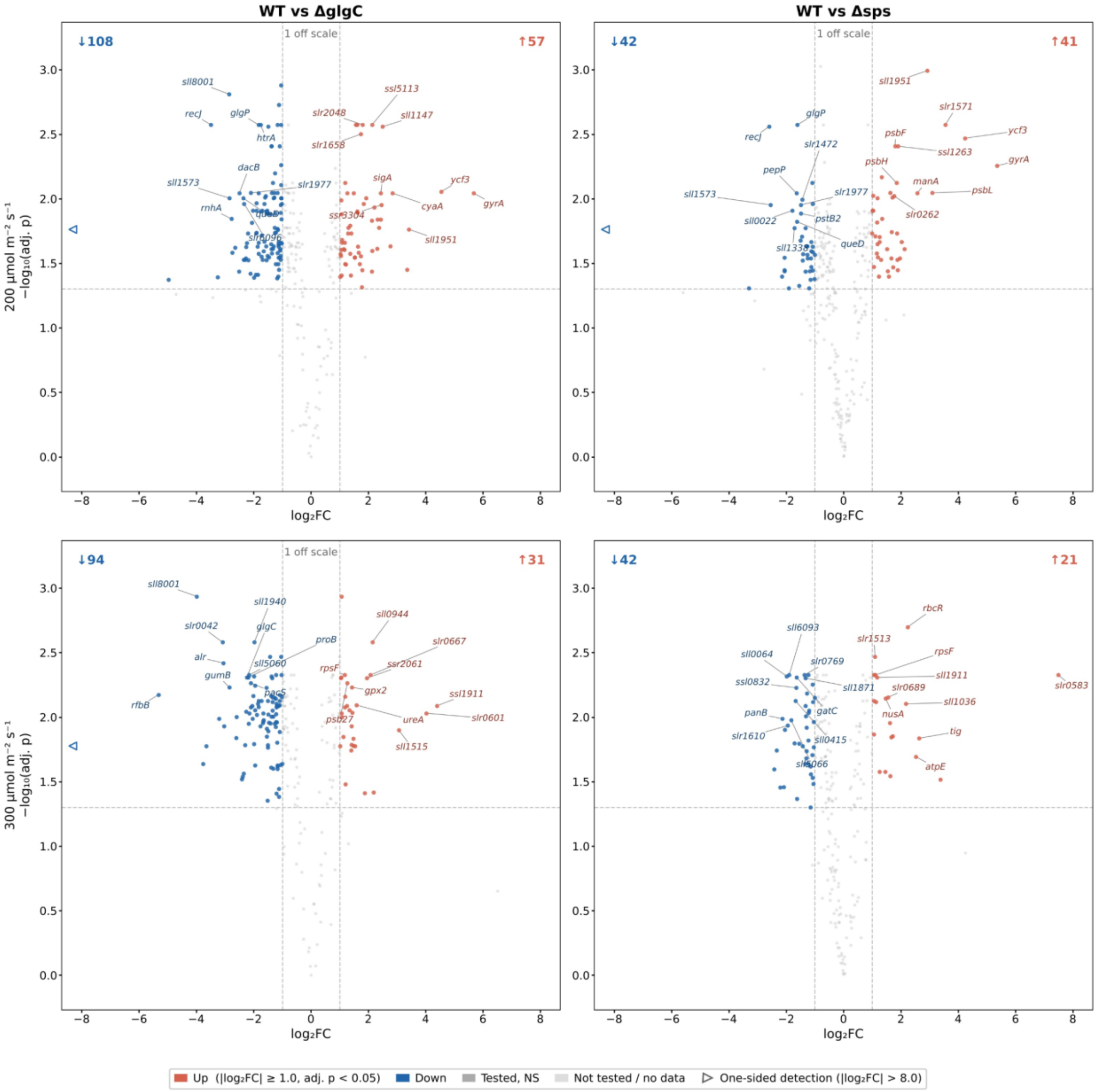


**Figure S6** Volcano plots of the complete proteomic dataset for *ΔglgC* (left) and *Δsps* (right) *Synechocystis* strains relative to WT at 200 (upper row) and 300 μmol photons $m^{-2}$ $s^{-1}$ (lower row). The x-axis shows the $\log_2$ fold change of a given strain against WT and the y-axis the $-\log_{10}$ of the Benjamini–Hochberg-adjusted p-value. Dashed lines mark the thresholds used throughout the study ($|\log_2 FC| \geq 1.0$ and adjusted $p < 0.05$). Proteins passing both thresholds are shown in red (increased abundance relative to WT) or blue (decreased abundance) and their numbers are given in the upper corners of each panel. Dark grey dots denote proteins that were tested but not significantly changed. Light grey dots denote proteins for which no test could be performed because they were quantified in only one of the two compared groups. Triangles at the left margin mark one-sided detections falling outside the plotted range ($|\log_2 FC| > 8.0$). The two light conditions were normalised independently, $n = 4$.

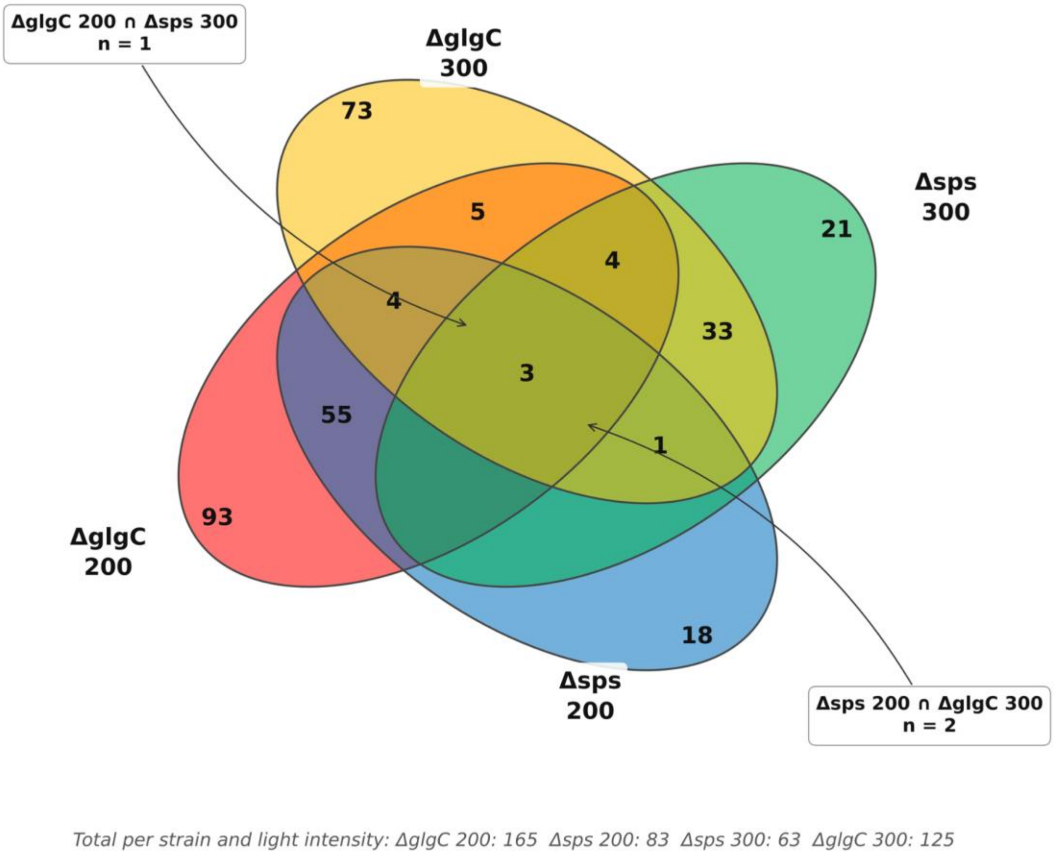



**Figure S7** Overlap of significantly changed proteins ($|\log_2 FC| \geq 1.0$, Benjamini–Hochberg-adjusted $p < 0.05$, relative to WT) between the *ΔglgC* and *Δsps Synechocystis* strains at 200 and 300 µmol photons $m^{-2}$ $s^{-1}$, shown as a four-set Venn diagram. Numbers indicate proteins shared exclusively by the indicated combinations of sets or unique to a single set; the two callouts mark the diagonal overlaps *ΔglgC* 200 ∩ *Δsps* 300 and *Δsps* 200 ∩ *ΔglgC* 300, which cannot be drawn as contiguous regions. Totals per strain and irradiance are given below the diagram.

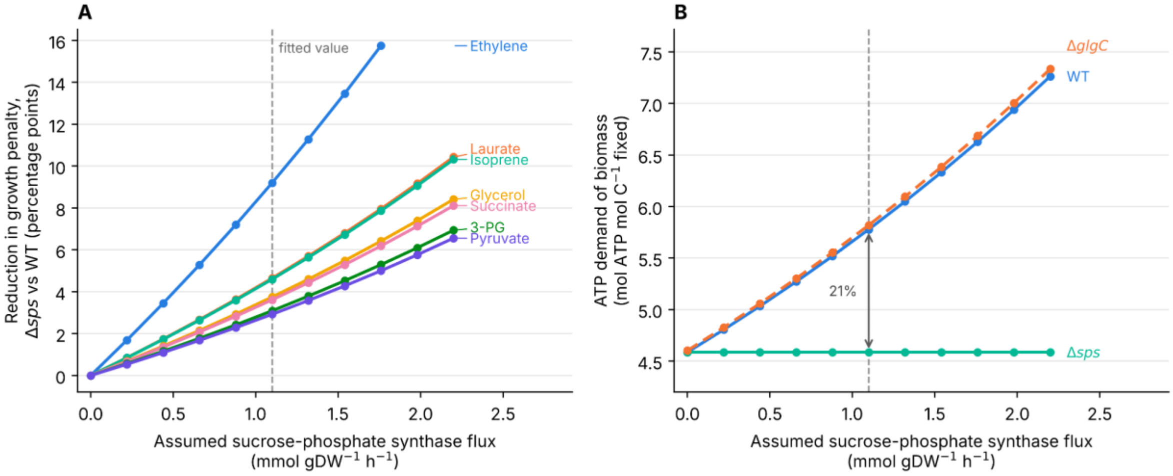


**Figure S8** Sensitivity of the strain comparison to the assumed sucrose-phosphate synthase flux. The flux assigned to WT and *ΔglgC* was varied from zero to twice the fitted value of 1.1 mmol $gDW^{-1}$ $h^{-1}$ (dashed line), with *Δsps* set to zero throughout, at the photon uptake corresponding to 200 μmol photons $m^{-2}$ $s^{-1}$. **(A)** Difference in growth penalty between WT and *Δsps*, in percentage points; higher values indicate a larger advantage for *Δsps*. All 29 products were simulated at every assumed flux; one representative product per branch node is shown for clarity. Of the 28 products that both backgrounds can form, the advantage of *Δsps* was positive at and above the fitted flux in all cases and increased monotonically with the assumed flux in 25; for ethanol, cyanophycin and 1,2-propanediol it was marginally negative (by less than 1.5 percentage points) below an assumed flux of 0.7 mmol $gDW^{-1}$ $h^{-1}$. Lines end where the imposed product flux ceased to be feasible in WT and *ΔglgC*. **(B)** ATP demand of biomass per mol C fixed. The advantage of *Δsps* vanishes only at zero assumed flux, where the WT and *Δsps* models become identical.

**Table S1** Assignment of proteins of the 25 predefined functional categories used in Fig. 7B for *Synechocystis* strains cultivated at 200 and 300 µmol photons $m^{-2}$ $s^{-1}$. Protein abundances were determined by label-free quantification; 444 of the 2 368 detected proteins were assigned to a functional category. The categories were selected a priori for their established relevance to the strains studied. The categories cover photosynthetic and respiratory electron transport, carbon fixation, central carbon metabolism, nitrogen assimilation, carbon storage sinks (glycogen, sucrose, polyhydroxybutyrate, cyanophycin, polyphosphate), inorganic nutrient and metal-ion transport, amino-acid transport and biosynthesis, two-component signalling, chlorophyll and tetrapyrrole biosynthesis, oxidative stress response, chaperones and proteases, proteosynthesis, DNA repair and replication, and purine and pyrimidine metabolism. $Log_2$ fold changes were computed for each biological replicate as $log_2$(replicate intensity / mean WT intensity), with the 200 and 300 µmol photons $m^{-2}$ $s^{-1}$ conditions normalised independently; proteins with a missing value in a given replicate were excluded from the corresponding median rather than imputed. Category-level values (Fig. 7B) were summarised per replicate as the median $log_2$ fold change across all proteins assigned to that category, yielding four biological replicates per strain and category. WT-noise values were obtained by applying the identical calculation to each individual WT replicate against the mean WT intensity. Only proteins with at least two unique peptides, or one unique peptide and at least 10 peptides measured, are included. n.d., not detected. The mass spectrometry proteomics data are available via the ProteomeXchange Consortium and the PRIDE partner repository under the dataset identifier PXD076169.

| Gene | Accession | Protein name | $Log_2FC$ at 200 µE $m^{-2}$ $s^{-1}$ | | $Log_2FC$ at 300 µE $m^{-2}$ $s^{-1}$ | | Scale |
|---|---|---|---|---|---|---|---|
| | | | ***Δsps*** | ***ΔglgC*** | ***Δsps*** | ***ΔglgC*** | **$Log_2FC$** |
| **Phycobilisomes (PBS) (n=15)** | | | | | | | **≥ +1.15** |
| *cpcF* | P72652 | Phycocyanin alpha phycocyanobilin lyase CpcF | -0.88 | -1.76 | -0.33 | -0.33 | |
| *cpcA* | Q54715 | C-phycocyanin alpha subunit | 0.05 | -0.11 | 0.03 | 0.08 | |
| *apcB* | Q01952 | Allophycocyanin beta chain | 0.21 | 0.31 | 0.37 | 0.02 | |
| *cpcD* | P73202 | Phycobilisome 8.9 kDa linker polypeptide, phycocyanin-associated, rod | 0.40 | 0.58 | -0.02 | 0.63 | |
| *apcA* | Q01951 | Allophycocyanin alpha chain | -0.02 | 0.55 | 0.58 | 0.74 | |
| *apcC* | Q01950 | Phycobilisome 7.8 kDa linker polypeptide, allophycocyanin-associated, core | -0.26 | -0.24 | 0.16 | -0.10 | |
| *cpcC1* | P73203 | Phycobilisome 32.1 kDa linker polypeptide, phycocyanin-associated, rod 1 | -0.43 | -0.83 | -0.17 | 0.08 | |
| *cpcG* | P73093 | Phycobilisome rod-core linker polypeptide CpcG | -0.03 | -0.37 | 0.11 | -0.08 | |
| *apcE* | Q55544 | Phycobiliprotein ApcE | -0.02 | -0.36 | 0.07 | -0.08 | |
| *pcyA* | Q55891 | Phycocyanobilin:ferredoxin oxidoreductase | -0.27 | -0.34 | -0.13 | 0.31 | |
| *apcF* | P74551 | Allophycocyanin subunit beta-18 | 0.30 | 0.50 | 0.23 | 0.62 | |
| *cpcE* | P73638 | Phycocyanobilin lyase subunit alpha | -0.18 | -0.34 | 0.00 | -0.38 | |
| *cpcB* | Q54714 | C-phycocyanin beta subunit | -0.19 | -0.13 | 0.00 | 0.43 | |
| *cpcC2* | P73204 | Phycobilisome 32.1 kDa linker polypeptide, phycocyanin-associated, rod 2 | -0.09 | -0.56 | -0.30 | -0.37 | |
| *apcD* | P72870 | Allophycocyanin subunit alpha-B | 0.12 | -0.17 | 0.01 | 0.15 | |
| **Photosynthetic electron transport (PSET) (n=58)** | | | | | | | |
| *psbF* | P09191 | Cytochrome b559 subunit beta | 1.80 | 1.52 | 0.17 | -0.07 | |
| *psbE* | P09190 | Cytochrome b559 subunit alpha | -7.88 | -7.58 | 0.12 | -0.81 | |
| *psaK1* | P72712 | Photosystem I reaction center subunit PsaK 1 | -2.70 | -4.73 | -6.04 | -0.70 | |
| *petF* | P27320 | Ferredoxin-1 | 0.07 | -0.81 | 5.15 | 4.92 | 0 ► |
| *atpA* | P27179 | ATP synthase subunit alpha | -0.47 | -0.24 | -4.25 | -4.73 | |
| *ycf3* | P74063 | Photosystem I assembly protein Ycf3 | 4.23 | 4.55 | 3.22 | 2.54 | |
| *psbL* | Q55354 | Photosystem II reaction center protein L | 3.10 | 2.76 | 0.04 | -0.97 | |
| *atpE* | P27182 | ATP synthase subunit c | -0.03 | 1.22 | 2.52 | 2.19 | |
| *ssl2559* | P73171 | Ferredoxin | -2.17 | -2.29 | -0.04 | 0.77 | |
| *btpA* | P72966 | Photosystem I biogenesis protein BtpA | -1.90 | -1.76 | 0.53 | 0.51 | |
| *slr2059* | P73811 | Ferredoxin | -1.22 | -0.62 | 1.85 | 2.27 | |
| *psbH* | P14835 | Photosystem II reaction center protein H | 1.85 | 1.89 | 0.62 | 0.67 | |
| *psb34* | P74067 | Photosystem II assembly protein Psb34 | 0.42 | 0.16 | -0.36 | -1.26 | |
| *psaK2* | P74564 | Photosystem I reaction center subunit PsaK 2 | 1.75 | 1.43 | 1.07 | 0.29 | |
| *ycf48* | P73069 | Photosystem II assembly lipoprotein Ycf48 | 0.06 | 0.35 | 1.15 | 0.48 | |
| *sll0662* | Q55980 | Ferredoxin | 0.52 | 1.15 | -0.24 | 1.85 | |
| *psaB* | P29255 | Photosystem I P700 chlorophyll a apoprotein A2 | 0.35 | -0.37 | -0.03 | -0.14 | |
| *petJ* | P46445 | Cytochrome c6 | 1.19 | 2.01 | 0.55 | -0.03 | |
| *petF* | P74449 | Ferredoxin | 1.17 | 0.61 | 0.45 | 0.80 | |
| *petD* | P27589 | Cytochrome b6-f complex subunit 4 | 1.16 | 0.55 | 0.54 | -0.92 | |
| *ycf4* | P72705 | Photosystem I assembly protein Ycf4 | 0.27 | -0.01 | 1.14 | 0.30 | |
| *psaA* | P29254 | Photosystem I P700 chlorophyll a apoprotein A1 | 1.12 | 0.88 | 0.27 | -0.37 | |
| *petB* | Q57038 | Cytochrome b6 | 0.30 | -0.03 | 0.06 | -0.36 | |
| *atpB* | P27178 | ATP synthase subunit a | -0.50 | -2.26 | -0.99 | -0.17 | |
| *slr1739* | P73731 | Photosystem II reaction center Psb28 protein | 0.69 | 1.37 | 0.27 | 0.77 | **≤ -1.15** |
| *psbY* | P73676 | Photosystem II reaction center protein Y | | | -0.86 | 3.33 | |
| *psbD* | P09192 | Photosystem II D2 protein | -0.03 | -0.68 | -0.12 | -0.05 | |
| *cpcL* | P74625 | Photosystem I-associated linker protein CpcL | -0.17 | -0.27 | -0.29 | -0.70 | |
| *petC1* | P26290 | Cytochrome b6-f complex iron-sulfur subunit 1 | 0.54 | 0.76 | 0.81 | 0.66 | |
| *petA* | P26287 | Cytochrome f | 0.26 | 0.31 | 0.78 | 0.34 | |
| *petF* | P73388 | Ferredoxin | 0.62 | 0.31 | -0.45 | -0.90 | |
| *psb27* | P74367 | Photosystem II lipoprotein Psb27 | 0.40 | 0.90 | 0.73 | 1.27 | |
| *psbA2* | P16033 | Photosystem II protein D1 2 | 0.10 | -0.39 | 0.12 | -0.23 | |
| *psbV* | Q55013 | Photosystem II extrinsic protein V | 0.70 | 0.62 | -0.11 | 0.99 | |
| *petF* | P74159 | Ferredoxin | 0.57 | 0.46 | -0.27 | 0.64 | |
| *atpF2* | P27183 | ATP synthase subunit b' | 0.68 | 0.83 | -0.04 | -0.06 | |
| *psaL* | P37277 | Photosystem I reaction center subunit XI | 0.10 | -0.31 | 0.24 | 0.77 | |
| *psbU* | Q55332 | Photosystem II extrinsic protein U | 0.32 | 0.39 | -0.62 | -0.88 | |
| *atpC* | P26533 | ATP synthase epsilon chain | -0.34 | -0.63 | 0.65 | 0.73 | |
| *atpF* | P27181 | ATP synthase subunit b | 0.65 | 1.17 | 0.57 | 0.76 | |
| *psaF* | P29256 | Photosystem I reaction center subunit III | 0.19 | -0.08 | 0.24 | 0.10 | |
| *slr1205* | P73355 | Ferredoxin component | 0.37 | 0.12 | -0.14 | 0.18 | |
| *petP* | P72798 | Cytochrome b6-f regulatory subunit PetP | 0.50 | 0.99 | 0.61 | 0.75 | |
| *atpH* | P27180 | ATP synthase subunit delta | -0.17 | -0.72 | 0.06 | -0.55 | |
| *slr0148* | P74447 | Ferredoxin | -0.44 | 0.25 | -0.40 | 0.67 | |
| *psaC* | P32422 | Photosystem I iron-sulfur center | 0.32 | 0.57 | 0.52 | 1.41 | |
| *petH* | Q55318 | Ferredoxin--NADP reductase | 0.01 | -0.43 | 0.04 | -0.06 | |
| *psaD* | P19569 | Photosystem I reaction center subunit II | 0.25 | -0.57 | -0.06 | -0.21 | |
| *psaM* | P72986 | Photosystem I reaction center subunit XII | 0.48 | 1.43 | | | |
| *psbB* | P05429 | Photosystem II CP47 reaction center protein | -0.12 | -0.29 | -0.12 | -0.22 | |
| *ycf39* | P74429 | Photosystem II assembly factor Ycf39 | 0.12 | -0.10 | 0.17 | 0.24 | |
| *atpG* | P17253 | ATP synthase gamma chain | -0.28 | -0.62 | 0.24 | -0.35 | |
| *psbC* | P09193 | Photosystem II CP43 reaction center protein | 0.05 | 0.13 | 0.37 | 0.07 | |
| *atpD* | P26527 | ATP synthase subunit beta | 0.32 | 0.00 | -0.36 | 0.45 | |
| *psb28* | Q55356 | Photosystem II reaction center Psb28 protein | 0.18 | 0.32 | 0.08 | 0.38 | |
| *petE* | P21697 | Plastocyanin | -0.32 | 0.00 | 0.22 | 0.92 | |
| *psbO* | P10549 | Photosystem II extrinsic protein O | 0.06 | 0.03 | 0.09 | 0.28 | |
| *psaE* | P12975 | Photosystem I reaction center subunit IV | -0.12 | -0.46 | -0.03 | 0.48 | |
| **Respiratory electron transport (RET) (n=24)** | | | | | | | |
| *ctaD* | P73907 | cytochrome-c oxidase | -1.34 | -0.70 | -0.41 | -1.01 | |
| *sdhB* | P73723 | Fumarate reductase iron-sulfur subunit | -2.98 | -1.66 | -1.48 | 1.07 | |
| *cydA* | P73159 | Cytochrome oxidase d subunit I | -2.68 | -2.22 | -1.57 | 0.03 | |
| *ndhJ* | P19125 | NAD(P)H-quinone oxidoreductase subunit J | -1.28 | -1.21 | -0.15 | 0.73 | |
| *ndhD2* | P72823 | NAD(P)H-quinone oxidoreductase chain 4-2 | 0.77 | 0.90 | 1.40 | 0.43 | |
| *ndhF* | Q55465 | NADH dehydrogenase subunit 5 | 2.17 | 1.81 | 0.52 | -0.88 | |
| *ndhB* | P72714 | NAD(P)H-quinone oxidoreductase subunit 2 | 1.61 | 1.32 | 0.99 | -0.30 | |
| *ndhD* | Q55464 | NADH dehydrogenase subunit 4 | 0.75 | -0.52 | -0.64 | 0.03 | |
| *ctaD* | Q06473 | Cytochrome c oxidase subunit 1 | 0.01 | -0.63 | -0.07 | -0.74 | |
| *ndhO* | P74771 | NAD(P)H-quinone oxidoreductase subunit O | -1.00 | 0.15 | 0.07 | -1.41 | |
| *ndhA* | P26522 | NAD(P)H-quinone oxidoreductase subunit 1 | 0.56 | -1.10 | -0.55 | 0.16 | |
| *ndh* | P74614 | NADH dehydrogenase | -0.33 | -0.94 | -0.11 | -1.39 | |
| *ndhH* | P27724 | NAD(P)H-quinone oxidoreductase subunit H | -0.92 | -1.31 | -0.13 | 2.09 | |
| *ndhG* | P26523 | NAD(P)H-quinone oxidoreductase chain 6 | -0.85 | -0.10 | 0.86 | 0.61 | |
| *ndh* | P73739 | NADH:ubiquinone reductase (non-electrogenic) | 0.49 | -0.30 | -0.87 | -0.55 | |
| *ctaC* | Q06474 | Cytochrome c oxidase subunit 2 | 0.86 | 1.07 | 0.28 | 0.97 | |
| *frdA* | P73479 | Succinate dehydrogenase flavoprotein subunit | -0.75 | -0.72 | 0.44 | 0.21 | |
| *ndhD1* | P32421 | NAD(P)H-quinone oxidoreductase chain 4-1 | 0.57 | 0.76 | -0.23 | -0.45 | |
| *ndhI* | P26525 | NAD(P)H-quinone oxidoreductase subunit I | 0.01 | -0.61 | 0.12 | -0.28 | |
| *ndhF* | Q55429 | NAD(P)H-quinone oxidoreductase chain 5 | -0.09 | -0.29 | -0.57 | -1.13 | |
| *ndhN* | P74069 | NAD(P)H-quinone oxidoreductase subunit N | 0.02 | -0.21 | 0.02 | -0.52 | |
| *ndhK1* | P19050 | NAD(P)H-quinone oxidoreductase subunit K 1 | -0.32 | -0.41 | 0.38 | 0.08 | |
| *ctaC* | P74044 | Cytochrome c oxidase subunit 2 | -0.06 | -0.12 | -0.44 | 0.04 | |
| *ndhM* | P74338 | NAD(P)H-quinone oxidoreductase subunit M | -0.28 | 0.05 | -0.10 | 0.45 | |
| **Two-Component Signaling (n=15)** | | | | | | | |
| *slr1042* | P73006 | CheY subfamily response regulator | 0.15 | -1.06 | -0.62 | -0.26 | |
| *slr2104* | P73932 | Circadian input-output histidine kinase CikA | 1.15 | -0.21 | -1.50 | 0.04 | |
| *sll0038* | Q55448 | PatA subfamily response regulator | -0.34 | -0.88 | -0.01 | -0.48 | |
| *ETR1* | P73363 | Histidine kinase | -2.06 | -1.86 | 1.06 | 0.09 | |
| *sll0474* | Q55838 | Histidine kinase (Hik28) | 1.58 | 1.62 | -0.03 | -0.59 | |
| *sll1003* | P73025 | Histidine kinase | -1.58 | -2.26 | 0.15 | 0.62 | |
| *slr0210* | Q55783 | Histidine kinase | 1.16 | 0.68 | -1.33 | -1.62 | |
| *sll1871* | P74137 | Circadian input-output histidine kinase CikA | 0.60 | -0.37 | -1.33 | -1.49 | |
| *sll5060* | Q6ZES0 | Circadian input-output histidine kinase CikA | 1.33 | 0.96 | -0.74 | -2.16 | |
| *slr1983* | P74139 | Histidine kinase | -0.65 | -1.85 | 0.01 | -0.43 | |
| *sll1590* | P73865 | Histidine kinase | 0.09 | -0.61 | 0.00 | -0.68 | |
| *sll1330* | P74541 | OmpR subfamily response regulator | 0.85 | 0.14 | 0.13 | 0.63 | |
| *slr0947* | P74314 | Probable transcriptional regulator Ycf27 | 0.19 | -1.27 | -0.58 | -0.61 | |
| *sphX* | Q55200 | Protein SphX | -0.73 | -0.67 | -0.13 | -0.36 | |
| *pilJ* | P73173 | PilJ protein | 0.11 | 0.44 | -0.42 | -0.92 | |

| Gene | Accession | Protein name | $Log_2FC$ at 200 $\mu E\ m^{-2}\ s^{-1}$ | | $Log_2FC$ at 300 $\mu E\ m^{-2}\ s^{-1}$ | |
| --- | --- | --- | --- | --- | --- | --- |
| | | | ***Δsps*** | ***ΔglgC*** | ***Δsps*** | ***ΔglgC*** |
| **Calvin–Benson–Bassham cycle (CBB) (n=20)** | | | | | | |
| *rpiA* | Q55766 | Ribose-5-phosphate isomerase A | 11.01 | -0.48 | 0.11 | -0.08 |
| *gap2* | P80505 | Glyceraldehyde-3-phosphate dehydrogenase 2 | -0.22 | -0.33 | -4.49 | -4.42 |
| *cbbL* | P54205 | Ribulose bisphosphate carboxylase large chain | -0.17 | -0.76 | -0.04 | -0.51 |
| *ccmL* | P72759 | Carboxysome shell vertex protein CcmL | -0.76 | -0.93 | -0.11 | -0.51 |
| *ccmN* | P72757 | Carboxysome assembly protein CcmN | 0.23 | -1.52 | 0.01 | -0.89 |
| *rbcX* | Q55670 | RuBisCO chaperone RbcX | 0.15 | 0.33 | 0.85 | -0.36 |
| *rbcR* | P73862 | Rubisco operon transcriptional regulator | -1.60 | -0.52 | 2.23 | 0.98 |
| *ccaA* | Q54735 | Carbonic anhydrase | -1.41 | -1.79 | -0.07 | 0.47 |
| *ccmO* | Q55121 | Carboxysome assembly protein CcmO | -0.47 | -0.18 | 0.18 | 0.36 |
| *ccmP* | Q55550 | Carboxysome shell protein CcmP | 0.39 | -0.17 | -0.13 | -0.75 |
| *fbp* | P74324 | Fructose-1,6-bisphosphatase class 1 | -0.72 | 0.49 | 0.12 | 0.13 |
| *gap1* | P49433 | Glyceraldehyde-3-phosphate dehydrogenase 1 | -0.53 | -1.17 | -0.52 | -1.21 |
| *ccmK4* | P73407 | Carboxysome shell protein CcmK4 | -0.24 | -0.34 | -0.58 | -0.70 |
| *icfA* | Q55136 | carbonic anhydrase | -0.40 | -1.11 | 0.03 | -0.32 |
| *ccmK1* | P72760 | Carboxysome shell protein CcmK1 | -0.15 | -0.88 | 0.02 | 0.03 |
| *ccmM* | P72758 | Carboxysome assembly protein CcmM | -0.03 | -0.54 | 0.37 | -0.39 |
| *tpiA* | Q59994 | Triosephosphate isomerase | -0.57 | -1.02 | -0.43 | 0.38 |
| *pgk* | P74421 | Phosphoglycerate kinase | -0.51 | -0.50 | -0.43 | 0.18 |
| *ccmA* | P72864 | Carboxysome formation protein | -0.58 | -0.58 | 0.09 | 0.04 |
| *ccmM* | P72758-2 | Isoform CcmM52 of Carboxysome assembly protein CcmM | -0.18 | -0.68 | 0.34 | -0.35 |
| *ccmK2* | P72761 | Carboxysome shell protein CcmK2 | -0.38 | -0.84 | -0.01 | -0.09 |
| *raf1* | Q55875 | RuBisCO accumulation factor 1 | 0.49 | -0.13 | 0.02 | -0.17 |
| *tktA* | P73282 | Transketolase | -0.49 | -0.80 | 0.05 | 0.37 |
| *cbbS* | P54206 | Ribulose bisphosphate carboxylase small subunit | -0.03 | -0.23 | 0.38 | 0.80 |
| *rbcR* | P73123 | Probable RuBisCO transcriptional regulator | -0.05 | 1.08 | 0.33 | -0.09 |
| *fbaA* | Q55664 | Fructose-bisphosphate aldolase class 2 | 0.13 | 0.16 | -0.42 | 0.56 |
| *prk* | P37101 | Phosphoribulokinase | -0.36 | -1.00 | -0.07 | -0.13 |
| *ccmK3* | P73406 | Carboxysome shell protein CcmK3 | -0.11 | -0.66 | -0.30 | -0.08 |
| *fda* | P74309 | Fructose-bisphosphate aldolase class 1 | 0.04 | 0.83 | 0.07 | -0.27 |
| **Oxidative stress response (n=21)** | | | | | | |
| *msrA2* | P72800 | Peptide methionine sulfoxide reductase MsrA 2 | 0.27 | 1.14 | -0.03 | 0.17 |
| *sll0755* | Q55624 | Putative peroxiredoxin sll0755 | 0.53 | -0.56 | 1.62 | 0.00 |
| *isiB* | P27319 | Flavodoxin | -1.42 | -1.06 | -1.21 | -0.78 |
| *slr0233* | P52232 | Thioredoxin-like protein slr0233 | 1.37 | -0.03 | 0.83 | -0.64 |
| *gst* | Q55139 | Glutathione S-transferase | 0.18 | 0.21 | 0.83 | -1.12 |
| *gpx1* | P74250 | Hydroperoxy fatty acid reductase gpx1 | -0.50 | -1.37 | -0.60 | 1.10 |
| *ftrC* | Q55389 | Ferredoxin-thioredoxin reductase, catalytic chain | 0.34 | 0.37 | 1.10 | 1.58 |
| *bcp* | P72719 | thioredoxin-dependent peroxiredoxin | 0.84 | -0.44 | 0.30 | 0.30 |
| *msrA1* | P72622 | Peptide methionine sulfoxide reductase MsrA 1 | -0.47 | -0.90 | 0.43 | 0.59 |
| *sll1680* | P72779 | peptide-methionine (R)-S-oxide reductase | -0.07 | -0.06 | 0.01 | -0.09 |
| *slr1139* | P73263 | Thioredoxin-like protein slr1139 | 0.81 | 0.88 | 0.22 | 1.19 |
| *gshB* | P73493 | Glutathione synthetase | -0.26 | -1.41 | -0.69 | -0.84 |
| *slr1963* | P74102 | Orange carotenoid-binding protein | -0.69 | -0.31 | -0.35 | -0.64 |
| *ftrV* | Q55781 | Ferredoxin-thioredoxin reductase, variable chain | -0.65 | -0.62 | 0.10 | -0.03 |
| *sll1621* | P73728 | Peroxiredoxin sll1621 | -0.42 | -0.41 | 0.55 | 0.72 |
| *sodB* | P77968 | Superoxide dismutase [Fe] | -0.17 | -0.59 | -0.03 | 0.49 |
| *gpx2* | P73824 | Hydroperoxy fatty acid reductase Gpx2 | -0.35 | -0.06 | 0.39 | 1.43 |
| *trxA* | P52231 | Thioredoxin | 0.52 | 0.61 | 0.40 | 0.98 |
| *katG* | P73911 | Catalase-peroxidase | 0.39 | 0.10 | -0.50 | -1.70 |
| *gst1* | P74665 | Glutathione S-transferase | -0.31 | -1.14 | -0.18 | -0.32 |
| *bcp* | P72697 | thioredoxin-dependent peroxiredoxin | 0.33 | -0.21 | -0.27 | 0.82 |
| **Chaperones and proteases (n=26)** | | | | | | |
| *tig* | Q55511 | Trigger factor | -1.14 | -2.29 | 2.64 | 1.31 |
| *hsp17* | P72977 | 16.6 kDa small heat shock protein, molecular chaperon | 0.72 | 2.09 | 0.03 | 0.96 |
| *clpS* | P73634 | ATP-dependent Clp protease adapter protein ClpS | -1.79 | -1.97 | -1.54 | -0.40 |
| *groES* | Q05971 | Co-chaperonin GroES | -0.32 | 0.05 | -0.17 | 0.81 |
| *groEL2* | P22034 | Chaperonin GroEL 2 | -0.47 | -0.72 | -0.17 | -0.52 |
| *groEL1* | Q05972 | Chaperonin GroEL 1 | -0.63 | -0.66 | -0.38 | -0.61 |
| *dnaK3* | P73098 | Chaperone protein dnaK3 | 0.77 | 1.27 | 0.90 | 0.11 |
| *dnaJ2* | P73097 | Chaperone protein DnaJ 2 | -1.26 | -1.16 | 0.07 | 0.38 |
| *clpR* | P74466 | Putative ATP-dependent Clp protease proteolytic subunit-like | -0.92 | 0.30 | 0.62 | -0.18 |
| *clpB2* | P74361 | Chaperone protein ClpB 2 | -1.20 | 0.16 | 0.73 | 0.87 |
| *clpP2* | Q59993 | ATP-dependent Clp protease proteolytic subunit 2 | -1.12 | -0.70 | 0.48 | 1.12 |
| *clpC* | Q55662 | ATP-dependent Clp protease regulatory subunit | 1.04 | 0.62 | 0.39 | -0.42 |
| *clpP3* | P74467 | Probable ATP-dependent Clp protease proteolytic subunit 3 | 0.22 | 0.22 | 0.35 | 0.40 |
| *ftsH2* | Q55700 | ATP-dependent zinc metalloprotease FtsH 2 | 0.85 | 0.73 | -0.25 | -0.31 |
| *ftsH1* | P73179 | ATP-dependent zinc metalloprotease FtsH 1 | 0.02 | -0.47 | -0.79 | -0.17 |
| *htpG* | P74702 | Heat shock protein | -0.73 | 0.45 | 0.49 | -0.13 |
| *dnaK2* | P22358 | Chaperone protein DnaK2 | 0.42 | 0.57 | -0.40 | 0.08 |
| *hslO* | P73910 | 33 kDa chaperonin | 0.44 | 0.99 | 0.67 | 1.32 |
| *clpB1* | P74459 | Chaperone protein ClpB 1 | 0.09 | 0.27 | -0.35 | -0.52 |
| *ftsH4* | P73437 | ATP-dependent zinc metalloprotease FtsH 4 | 0.12 | -0.27 | -0.08 | -0.19 |
| *clpX* | Q55510 | ATP-dependent Clp protease ATP-binding subunit ClpX | 0.02 | -0.43 | 0.19 | -0.31 |
| *clpP1* | P54416 | ATP-dependent Clp protease proteolytic subunit 1 | 0.00 | -0.21 | 0.28 | 0.25 |
| *dnaJ1* | Q55505 | Chaperone protein DnaJ 1 | 0.03 | 0.13 | 0.23 | -0.19 |
| *dnaK1* | Q55154 | Chaperone protein dnaK1 | -0.15 | -0.51 | 0.35 | 0.64 |
| *ftsH3* | P72991 | ATP-dependent zinc metalloprotease FtsH 3 | 0.04 | 0.26 | -0.01 | 0.00 |
| *grpE* | Q59978 | Protein GrpE | -0.02 | -0.35 | -0.24 | -0.11 |
| **Fatty acid synthesis (n=11)** | | | | | | |
| *acpP* | P20804 | Acyl carrier protein | -0.78 | -0.57 | 3.05 | 1.88 |
| *fabF* | P73283 | 3-oxoacyl-[acyl-carrier-protein] synthase 2 | 1.87 | 2.21 | -0.54 | -1.55 |
| *fabD* | P73242 | Malonyl CoA-acyl carrier protein transacylase | 0.84 | 1.45 | 0.47 | 0.62 |
| *fabZ* | P73848 | 3-hydroxyacyl-[acyl-carrier-protein] dehydratase FabZ | 1.35 | 1.51 | -0.62 | -1.13 |
| *accA* | P74638 | Acetyl-coenzyme A carboxylase carboxyl transferase subunit alpha | 0.19 | -0.53 | -0.33 | -0.68 |
| *fabI* | P73016 | Enoyl-[acyl-carrier-protein] reductase [NADH] FabI | 0.39 | -0.11 | 0.13 | 0.10 |
| *accC* | Q55160 | Biotin carboxylase | -1.02 | -2.12 | 0.58 | 0.14 |
| *fabH* | P73951 | Beta-ketoacyl-[acyl-carrier-protein] synthase III | -0.21 | 0.40 | -0.13 | -0.72 |
| *accB* | Q55120 | Biotin carboxyl carrier protein of acetyl-CoA carboxylase | 0.35 | -0.32 | -0.76 | -0.83 |
| *fabG* | P73574 | 3-oxoacyl-[acyl-carrier-protein] reductase | -0.62 | -1.37 | -0.53 | -0.37 |
| *accD* | Q57417 | Acetyl-coenzyme A carboxylase carboxyl transferase subunit beta | -0.47 | -1.17 | 0.57 | 0.03 |
| **Glycogen metabolism (n=11)** | | | | | | |
| *malQ* | P72785 | 4-alpha-glucanotransferase | 0.37 | -0.24 | -0.75 | -0.83 |
| *glgX* | P73608 | Glycogen operon protein GlgX | 1.73 | 1.78 | 0.38 | -0.79 |
| *glgP* | P73546 | Alpha-1,4 glucan phosphorylase | -1.61 | -1.83 | -0.58 | -0.16 |
| *stpA* | Q55034 | Glucosylglycerol-phosphate phosphatase | -1.30 | -2.94 | -1.08 | 1.85 |
| *glgA2* | P72623 | Probable glycogen synthase 2 | -1.08 | -1.62 | -0.25 | -0.28 |
| *glgB* | P52981 | 1,4-alpha-glucan branching enzyme GlgB | -0.68 | -2.19 | -0.31 | -2.06 |
| *glgX* | P72691 | Glycogen operon protein GlgX | 0.04 | -0.88 | -0.38 | -0.81 |
| *glgA1* | P74521 | Glycogen synthase 1 | 0.10 | -0.34 | -0.53 | -0.05 |
| *glgC* | P52415 | Glucose-1-phosphate adenylyltransferase | 0.17 | 0.31 | -0.26 | -2.24 |
| *glgP* | P73511 | Glycogen phosphorylase | 0.27 | -0.11 | -0.06 | -0.53 |
| *ggpS* | P74258 | Glucosylglycerol-phosphate synthase | -0.32 | -0.35 | -0.10 | -0.11 |
| **DNA Repair & Replication (n=11)** | | | | | | |
| *gyrA* | Q55738 | DNA gyrase subunit A | 5.36 | 5.68 | 4.75 | 3.91 |
| *ruvA* | P73554 | Holliday junction branch migration complex subunit RuvA | 1.06 | -0.46 | -1.84 | 0.07 |
| *recJ* | P73518 | Single-stranded DNA-specific exonuclease RecJ | -2.60 | -3.49 | -0.55 | 0.30 |
| *mutT* | P72658 | 8-oxo-dGTP diphosphatase | -0.53 | -2.46 | 0.57 | 3.82 |
| *recA* | P74737 | Protein RecA | -1.17 | 0.34 | 0.57 | 0.17 |
| *sll1366* | P74552 | Helicase of the SNF2/RAD54 family | -0.59 | -1.68 | 0.07 | -0.10 |
| *rnhA* | Q55801 | Ribonuclease HI | -1.01 | -2.77 | -0.76 | -0.09 |
| *nrdA* | P74240 | Ribonucleoside-diphosphate reductase subunit alpha | -0.15 | -0.32 | 0.47 | 0.28 |
| *hup* | P73418 | DNA-binding protein HU | 0.79 | 0.71 | 0.32 | -0.10 |
| *uvrA* | P73412 | UvrABC system protein A | -0.59 | -0.52 | -0.26 | -0.36 |
| *uvrC* | P73580 | UvrABC system protein C | 0.36 | 0.13 | -0.72 | -2.05 |

| Gene | Accession | Protein name | $Log_2FC$ at 200 $\mu E\ m^{-2}\ s^{-1}$ | | $Log_2FC$ at 300 $\mu E\ m^{-2}\ s^{-1}$ | |
|---|---|---|---|---|---|---|
| | | | ***Δsps*** | ***ΔglgC*** | ***Δsps*** | ***ΔglgC*** |
| **Sucrose metabolism (n=2)** | | | | | | |
| *slr0953* | P74325 | sucrose-phosphate phosphatase | -0.05 | -1.47 | 1.26 | 1.46 |
| *sps* | Q55440 | sucrose-phosphate synthase | | | | |
| **Polyhydroxybutyrate (PHB) (n=5)** | | | | | | |
| *phaP* | P73545 | Phasin PhaP | -0.47 | -0.68 | -2.04 | -2.61 |
| *phaA* | P73825 | Acetyl-CoA acetyltransferase | -0.96 | 0.99 | 1.92 | 0.01 |
| *phaE* | P73389 | Poly(3-hydroxyalkanoate) polymerase subunit PhaE | -0.07 | -1.06 | -0.56 | -2.00 |
| *phaC* | P73390 | Poly(3-hydroxyalkanoate) polymerase subunit PhaC | 0.58 | 0.65 | 0.08 | 0.20 |
| *phaB* | P73826 | Acetoacetyl-CoA reductase | 0.05 | 0.34 | 0.41 | -0.69 |
| **Glycolysis (n=15)** | | | | | | |
| *pfkA2* | Q55988 | ATP-dependent 6-phosphofructokinase 2 | -1.20 | -0.67 | -17.50 | -17.64 |
| *cscK* | P73521 | Fructokinase | 0.53 | 0.07 | 0.52 | 0.24 |
| *gpmB* | P72649 | Phosphoglycerate mutase | -1.28 | -0.40 | 0.53 | 0.55 |
| *gnd* | P52208 | 6-phosphogluconate dehydrogenase, decarboxylating | -0.27 | -0.95 | -1.07 | -1.10 |
| *pdhA* | P74490 | Pyruvate dehydrogenase E1 component subunit alpha | -0.07 | -1.18 | -0.56 | -0.64 |
| *glk* | Q55855 | Glucokinase | -0.96 | -2.07 | -0.39 | -0.17 |
| *sll0395* | Q55734 | phosphoglycerate mutase (2,3-diphosphoglycerate-dependent) | -0.32 | -0.76 | -0.01 | 0.32 |
| *pdhB* | P73405 | Pyruvate dehydrogenase E1 beta subunit | -0.92 | -0.47 | 0.67 | 0.51 |
| *pyk1* | Q55863 | Pyruvate kinase 1 | 0.45 | 0.16 | -0.29 | -0.49 |
| *pgm* | P74643 | Phosphoglucomutase | 0.62 | 0.68 | 0.13 | 0.25 |
| *pyk2* | P73534 | Pyruvate kinase 2 | -0.43 | -0.68 | -0.14 | 0.32 |
| *pfkA1* | P72830 | ATP-dependent 6-phosphofructokinase 1 | -0.04 | -0.15 | 0.19 | 0.13 |
| *pgi* | P52983 | Glucose-6-phosphate isomerase | -0.25 | -0.03 | -0.13 | 0.05 |
| *eno* | P77972 | Enolase | -0.02 | -0.32 | 0.02 | -0.23 |
| *gpmI* | P74507 | 2,3-bisphosphoglycerate-independent phosphoglycerate mutase | -0.11 | -0.12 | -0.01 | -0.09 |
| **TCA cycle (n=10)** | | | | | | |
| *sucC* | P72927 | Succinate–CoA ligase | 0.26 | 0.37 | 0.46 | 0.13 |
| *sucD* | P74286 | Succinyl-CoA synthetase | | | | |
| *fumC* | Q55674 | Fumarate hydratase class II | -0.18 | -0.37 | -0.96 | -0.79 |
| *icd* | P80046 | Isocitrate dehydrogenase [NADP] | -0.95 | -1.33 | -0.39 | 0.71 |
| *odhB* | P74510 | Dihydrolipoamide acetyltransferase component of pyruvate dehydrogenase | -0.89 | -0.66 | 0.69 | 0.36 |
| *gltA* | Q59977 | Citrate synthase | -0.17 | -1.06 | -0.20 | -0.52 |
| *mdh* | Q55383 | Malate dehydrogenase | -0.38 | -1.00 | 0.28 | 2.65 |
| *ppc* | P74299 | Phosphoenolpyruvate carboxylase | 0.35 | 0.52 | 0.41 | 0.60 |
| *me* | P72661 | Malic enzyme | 0.47 | 0.09 | 0.01 | 0.12 |
| *acnB* | P74582 | Aconitate hydratase B | -0.19 | 0.06 | 0.56 | -0.04 |
| **Pentose phosphate pathway (PPP) (n=8)** | | | | | | |
| *rpiA* | Q55766 | Ribose-5-phosphate isomerase A | 11.01 | -0.48 | 0.11 | -0.08 |
| *pgl* | P74618 | 6-phosphogluconolactonase | -1.08 | -1.70 | -0.58 | 0.03 |
| *gnd* | P52208 | 6-phosphogluconate dehydrogenase, decarboxylating | -0.27 | -0.95 | -1.07 | -1.10 |
| *tal* | P72797 | Transaldolase | 0.21 | 0.10 | -0.04 | -0.15 |
| *slr2094* | P73922 | D-fructose 1,6-bisphosphatase class 2/sedoheptulose 1,7-bisphosphatase | -0.46 | 0.64 | 0.43 | 0.19 |
| *zwf* | P73411 | Glucose-6-phosphate 1-dehydrogenase | -0.51 | -1.14 | -0.27 | -0.87 |
| *tktA* | P73282 | Transketolase | -0.49 | -0.80 | 0.05 | 0.37 |
| *rpe* | P74061 | Ribulose-phosphate 3-epimerase | -0.05 | -0.33 | -0.15 | 0.18 |
| **Nitrogen metabolism (n=16)** | | | | | | |
| *sll1017* | P72935 | Putative ammonium transporter sll1017 | | | | |
| *nrtB* | P73451 | Nitrate import permease protein NrtB | 0.16 | -0.87 | -0.53 | -0.44 |
| *narB* | P73448 | Nitrate reductase | -0.82 | -1.13 | 0.18 | -0.19 |
| *nrtD* | P73265 | Nitrate import ATP-binding protein NrtD | -1.06 | -1.98 | -1.42 | 0.99 |
| *nrtD* | P73449 | Nitrate transport protein NrtD | 0.30 | -0.09 | 0.93 | 0.38 |
| *glnN* | P77970 | Glutamate--ammonia ligase | -0.46 | -0.77 | 0.24 | -0.13 |
| *sll0108* | P54147 | Putative ammonium transporter sll0108 | -0.03 | 0.45 | 0.79 | -0.89 |
| *nrtC* | P73450 | Nitrate import ATP-binding protein NrtC | -0.40 | -0.93 | -0.25 | -0.86 |
| *nirA* | Q55366 | Ferredoxin--nitrite reductase | 0.10 | -0.25 | 0.12 | -0.46 |
| *gltB* | P55037 | Ferredoxin-dependent glutamate synthase 1 | -0.19 | 0.24 | 0.69 | -0.25 |
| *gltS* | P55038 | Ferredoxin-dependent glutamate synthase 2 | -0.21 | -0.61 | -0.39 | -0.32 |
| *gltD* | P72762 | NADH-glutamate synthase small subunit | -0.14 | -0.30 | 0.18 | -0.25 |
| *glnB* | Q55247 | Nitrogen regulatory protein P-II | 0.15 | 0.06 | -0.59 | 0.29 |
| *gdhA* | P54386 | NADP-specific glutamate dehydrogenase | -0.62 | -1.13 | 0.15 | 1.80 |
| *glnA* | P77961 | Glutamine synthetase | -0.39 | -0.82 | 0.15 | 0.30 |
| *nrtA* | P73452 | Nitrate/nitrite binding protein NrtA | 0.01 | -0.50 | 0.17 | -0.18 |
| **Cyanophycin (n=2)** | | | | | | |
| *cphB* | P73832 | Cyanophycinase | 0.01 | -0.78 | -0.66 | -0.60 |
| *cphA* | P73833 | Cyanophycin synthetase | -0.39 | -0.57 | -0.16 | -0.04 |
| **Polyphosphate (n=2)** | | | | | | |
| *ppk* | Q55898 | Polyphosphate kinase | | | | |
| *ppx* | P74663 | Exopolyphosphatase | -1.57 | 0.22 | 1.11 | 1.36 |
| **Phosphate Transport (n=6)** | | | | | | |
| *pstC* | P73786 | Phosphate transport system permease protein | -3.67 | -0.90 | -1.18 | -2.11 |
| *pstB2* | Q55195 | Phosphate import ATP-binding protein PstB 2 | -1.48 | -1.55 | 0.07 | -0.06 |
| *pstB1* | Q55196 | Phosphate import ATP-binding protein PstB 1 | 0.30 | -1.03 | -1.00 | -0.17 |
| *pstS* | P73785 | Phosphate-binding protein | -0.52 | 0.11 | 0.26 | -0.23 |
| *pstS* | Q55199 | Phosphate-binding protein | -0.63 | -0.49 | -0.43 | 1.73 |
| *pstC* | Q55198 | Phosphate transport system permease protein | | | -0.29 | -0.11 |
| **Iron & Cation Transport (n=10)** | | | | | | |
| *ziaA* | Q59998 | Zinc-transporting ATPase | | | | |
| *slr0794* | Q55935 | Cation or drug efflux system protein | -0.50 | 0.13 | -1.32 | 0.59 |
| *slr0454* | P74693 | Cation or drug efflux system protein | -1.42 | -1.29 | 0.67 | -1.49 |
| *futA2* | Q55835 | Iron uptake protein A2 | 0.19 | -0.13 | -0.62 | -1.34 |
| *kdpB* | P73867 | Potassium-transporting ATPase ATP-binding subunit | 0.80 | 0.57 | -0.63 | -1.83 |
| *pacS* | P73241 | Probable copper-transporting ATPase PacS | 0.42 | 0.13 | -0.79 | -2.09 |
| *kdpA* | P73866 | Potassium-transporting ATPase potassium-binding subunit | -0.08 | -0.19 | -0.77 | -0.19 |
| *futA1* | P72827 | Iron uptake protein A1 | -0.23 | 0.09 | -0.13 | -0.08 |
| *slr2131* | P73998 | Cation or drug efflux system protein | 0.16 | 0.35 | 0.43 | 0.45 |
| *slr0369* | Q55584 | Cation or drug efflux system protein | -0.12 | -0.76 | -0.07 | -0.39 |
| **Amino Acid Transport (n=4)** | | | | | | |
| *livF* | P73650 | High-affinity branched-chain amino acid transport ATP-binding protein BraG | 0.64 | 1.12 | 1.00 | -0.28 |
| *glnH* | P74223 | Glutamine-binding protein | 0.31 | -1.14 | -1.71 | -2.10 |
| *livG* | Q55614 | High-affinity branched-chain amino acid transport ATP-binding protein | 1.33 | 1.64 | 0.15 | 0.38 |
| *braG* | Q55753 | High-affinity branched-chain amino acid transport ATP-binding protein | -1.10 | -1.25 | 0.30 | -0.77 |
| **Amino Acid Biosynthesis (n=10)** | | | | | | |
| *trpE2* | P74130 | Anthranilate synthase component I-like protein | -1.53 | -0.78 | 2.05 | 0.31 |
| *ilvH* | Q55141 | Acetolactate synthase small subunit | -0.29 | -1.91 | 0.23 | 0.15 |
| *thrC* | P73711 | Threonine synthase | -0.52 | -0.37 | -0.93 | -0.65 |
| *ilvB* | P73918 | Acetolactate synthase | 0.74 | 1.30 | 0.13 | -1.20 |
| *aroC* | P23353 | Chorismate synthase | 0.85 | 1.19 | 0.22 | -0.52 |
| *trpE* | P20170 | Anthranilate synthase component 1 | -0.72 | -1.06 | -0.02 | -0.15 |
| *argC* | P54899 | N-acetyl-gamma-glutamyl-phosphate reductase | -0.03 | -0.66 | -0.66 | -0.48 |
| *trpA* | P77960 | Tryptophan synthase alpha chain | -0.46 | -0.85 | -0.55 | -0.23 |
| *thrC* | P74193 | Threonine synthase | -0.33 | -0.64 | 0.35 | 1.44 |
| *ilvC* | P29107 | Ketol-acid reductoisomerase (NADP+) | -0.12 | -0.32 | -0.08 | -0.04 |
| **Purine & Pyrimidine Metabolism (n=13)** | | | | | | |
| *purU* | Q55135 | Formyltetrahydrofolate deformylase | -4.72 | -4.18 | 6.26 | 6.94 |
| *pyrB* | P74163 | Aspartate carbamoyltransferase catalytic subunit | 1.77 | 1.51 | 0.76 | 0.58 |
| *pyrH* | P74457 | Uridylate kinase | -1.65 | -3.58 | 0.03 | 0.28 |
| *pyrR* | Q55758 | Bifunctional protein PyrR | 0.31 | -0.08 | -0.77 | -0.78 |
| *nrdA* | P74240 | Ribonucleoside-diphosphate reductase subunit alpha | -0.15 | -0.32 | 0.47 | 0.28 |
| *purA* | P73290 | Adenylosuccinate synthetase | 0.21 | -0.22 | 0.01 | 0.14 |
| *purQ* | P73290 | Phosphoribosylformylglycinamidine synthase subunit PurQ | 0.21 | -0.22 | 0.01 | 0.14 |
| *sll1459* | P73440 | Putative 5'-nucleotidase alr3139 | -0.54 | -1.19 | -0.51 | -1.59 |
| *slr0402* | P74432 | dITP/XTP pyrophosphatase | -0.67 | -0.97 | 0.34 | 0.34 |
| *pyrD* | P74782 | Dihydroorotate dehydrogenase (quinone) | -0.41 | -2.17 | 0.49 | -0.95 |
| *prs* | Q55848 | Ribose-phosphate pyrophosphokinase | -0.50 | -1.36 | -0.43 | 0.66 |
| *upp* | P72753 | Uracil phosphoribosyltransferase | -0.20 | -0.15 | -0.27 | -0.20 |
| *pyrC'* | P72934 | Probable dihydroorotase-like protein | | | | |

| Gene | Accession | Protein name | $Log_2FC$ at 200 $\mu E\ m^{-2}\ s^{-1}$ | | $Log_2FC$ at 300 $\mu E\ m^{-2}\ s^{-1}$ | |
| --- | --- | --- | --- | --- | --- | --- |
| | | | ***Δsps*** | ***ΔglgC*** | ***Δsps*** | ***ΔglgC*** |
| **Proteosynthesis (n=103)** | | | | | | |
| *infC* | P72874 | Translation initiation factor IF-3 | -0.47 | -0.59 | 11.14 | 0.29 |
| *rpsM* | P73299 | Small ribosomal subunit protein uS13 | 7.85 | -0.46 | 0.03 | -0.38 |
| *rpmH* | Q55004 | Large ribosomal subunit protein bL34 | 1.90 | 0.20 | 4.04 | 1.38 |
| *rpmJ* | P73300 | Large ribosomal subunit protein bL36 | -0.46 | -0.74 | 1.05 | 0.73 |
| *ileS* | P73505 | Isoleucine--tRNA ligase | -2.06 | -2.51 | 0.48 | -0.81 |
| *rpmI* | P48959 | Large ribosomal subunit protein bL35 | -2.27 | -2.17 | 0.57 | 5.50 |
| *rpsB* | P74071 | Small ribosomal subunit protein uS2 | -0.63 | -1.00 | 2.22 | 2.93 |
| *rimM* | P74035 | Ribosome maturation factor RimM | 0.80 | 0.37 | 0.80 | 0.51 |
| *rbfA* | Q55625 | Ribosome-binding factor A | 0.60 | 0.42 | 0.79 | 1.48 |
| *rpmF* | P73014 | Large ribosomal subunit protein bL32 | 0.48 | 1.15 | 1.67 | 1.18 |
| *tyrS* | P73141 | Tyrosine--tRNA ligase | -0.32 | -0.65 | -1.61 | -1.13 |
| *rplJ* | P23350 | Large ribosomal subunit protein uL10 | 0.31 | 0.00 | -0.31 | -0.51 |
| *rimP* | P72687 | Ribosome maturation factor RimP | -0.69 | 0.93 | 0.44 | 1.59 |
| *glyS* | Q55690 | Glycine--tRNA ligase beta subunit | 0.24 | -0.02 | -0.28 | -0.14 |
| *leuS* | P73274 | Leucine--tRNA ligase | 0.97 | 0.95 | -0.41 | -1.38 |
| *hflX* | P73965 | GTPase HflX | -0.76 | -1.71 | 0.05 | -0.32 |
| *rpsD* | P48939 | Small ribosomal subunit protein uS4 | 0.34 | -0.20 | -0.11 | -0.55 |
| *rpsL* | P74230 | Small ribosomal subunit protein uS12 | 0.85 | 0.37 | 0.26 | -0.12 |
| *rpmG* | P48958 | Large ribosomal subunit protein bL33 | -1.33 | -1.92 | 0.26 | 0.72 |
| *era* | Q55526 | GTPase Era | -0.63 | -0.23 | 0.38 | 0.68 |
| *argS* | Q55486 | Arginine--tRNA ligase | 1.26 | 1.29 | 0.47 | -1.00 |
| *rplV* | P73315 | Large ribosomal subunit protein uL22 | -0.05 | -0.53 | -0.06 | 0.07 |
| *der* | P74120 | GTPase Der | 0.33 | -0.47 | -0.48 | -0.52 |
| *lysS* | P73443 | Lysine--tRNA ligase | 0.42 | 0.01 | 0.04 | -0.57 |
| *rplS* | P36239 | Large ribosomal subunit protein bL19 | 0.20 | -0.21 | 0.02 | -0.17 |
| *rplU* | P74266 | Large ribosomal subunit protein bL21 | -1.12 | -1.05 | 0.15 | 0.70 |
| *rpsF* | P73636 | Small ribosomal subunit protein bS6 | -0.23 | 0.27 | 1.11 | 1.18 |
| *rpsS* | P73316 | Small ribosomal subunit protein uS19 | 0.22 | -0.32 | 0.29 | 0.10 |
| *rplF* | P73306 | Large ribosomal subunit protein uL6 | 1.06 | 1.05 | -0.18 | -0.81 |
| *rplT* | P48957 | Large ribosomal subunit protein bL20 | 0.95 | 0.69 | 0.22 | -0.41 |
| *rpsI* | P73293 | Small ribosomal subunit protein uS9 | 0.02 | -0.60 | -0.31 | -0.46 |
| *rplQ* | P73296 | Large ribosomal subunit protein bL17 | 0.17 | -0.28 | -0.22 | -0.10 |
| *smpB* | P74355 | SsrA-binding protein | 0.93 | 0.59 | | -0.20 |
| *rplE* | P73308 | Large ribosomal subunit protein uL5 | 0.02 | -0.67 | -0.32 | -0.42 |
| *rpsE* | P73304 | Small ribosomal subunit protein uS5 | 0.06 | -0.06 | 0.23 | 0.14 |
| *rpmC* | P73312 | Large ribosomal subunit protein uL29 | 0.89 | 0.78 | -0.06 | 0.37 |
| *rplY* | P73289 | Large ribosomal subunit protein bL25 | -0.81 | -1.28 | -0.25 | 0.75 |
| *rplB* | P73317 | Large ribosomal subunit protein uL2 | -0.04 | -0.59 | 0.04 | -0.58 |
| *rplK* | P36237 | Large ribosomal subunit protein uL11 | -0.59 | -1.83 | -0.88 | -0.24 |
| *rplM* | P73294 | Large ribosomal subunit protein uL13 | -0.12 | -1.17 | -0.15 | -0.01 |
| *metG* | Q55729 | Methionine--tRNA ligase | -0.78 | -1.12 | 0.35 | 1.70 |
| *rpsP* | P74410 | Small ribosomal subunit protein bS16 | 0.42 | -0.14 | 0.13 | 0.00 |
| *rpmE* | P73292 | Large ribosomal subunit protein bL31 | 0.60 | 0.55 | 0.84 | 1.07 |
| *rpsN* | P48944 | Small ribosomal subunit protein uS14 | -0.29 | -0.53 | 0.47 | 0.11 |
| *rpsU* | P48949 | Small ribosomal subunit protein bS21 | 0.01 | -0.37 | 0.79 | 0.72 |
| *rsfS* | P73658 | Ribosomal silencing factor RsfS | -0.79 | 0.96 | 0.47 | -0.31 |
| *asnS* | P52276 | Asparagine--tRNA ligase | -0.40 | -0.40 | 0.05 | -0.37 |
| *rpsC* | P73314 | Small ribosomal subunit protein uS3 | -0.47 | -0.45 | 0.45 | 0.33 |
| *rps1b* | P74142 | Small ribosomal subunit protein bS1B | 0.74 | 0.85 | 0.33 | 0.54 |
| *prfB* | P74476 | Peptide chain release factor 2 | 0.74 | 1.04 | 0.11 | 0.35 |
| *rpmB* | P72851 | Large ribosomal subunit protein bL28 | -0.06 | -0.12 | 0.46 | 0.26 |
| *rplW* | P73318 | Large ribosomal subunit protein uL23 | 0.05 | -0.43 | -0.35 | -0.32 |
| *rpsK* | P73298 | Small ribosomal subunit protein uS11 | 0.18 | -0.14 | 0.05 | -0.19 |
| *rps1A* | P73530 | Small ribosomal subunit protein bS1A | 0.73 | 0.79 | 0.48 | 1.34 |
| *rplR* | P73305 | Large ribosomal subunit protein uL18 | 0.40 | -0.14 | -0.04 | -0.65 |
| *trpS* | P73655 | Tryptophan--tRNA ligase | -0.44 | -0.80 | -0.70 | -1.15 |
| *slr0923* | Q55385 | Probable small ribosomal subunit protein cS23 | 0.68 | 0.72 | -0.65 | -1.15 |
| *rplX* | P73309 | Large ribosomal subunit protein uL24 | -0.04 | -0.11 | -0.32 | -0.37 |
| *rpsJ* | P74226 | Small ribosomal subunit protein uS10 | -0.17 | -0.47 | 0.21 | 0.03 |
| *def* | P73441 | Peptide deformylase | 0.11 | 0.44 | -0.02 | 0.81 |
| *rplL* | P23349 | Large ribosomal subunit protein bL12 | 0.50 | 0.62 | -0.30 | -0.78 |
| *rplP* | P73313 | Large ribosomal subunit protein uL16 | -0.61 | -0.92 | 0.39 | 0.10 |
| *rplC* | P73320 | Large ribosomal subunit protein uL3 | -0.24 | -0.53 | 0.19 | -0.05 |
| *rpsO* | P72866 | Small ribosomal subunit protein uS15 | 0.04 | -0.26 | 0.10 | 0.05 |
| *thrS* | Q55806 | Threonine--tRNA ligase | 0.51 | 0.40 | -0.43 | -0.01 |
| *alaS* | P74423 | Alanine--tRNA ligase | -0.22 | -0.23 | 0.41 | 1.99 |
| *frr* | P74456 | Ribosome-recycling factor | 0.39 | 0.99 | 0.59 | 1.21 |
| *rpsH* | P73307 | Small ribosomal subunit protein uS8 | -0.03 | -0.23 | 0.44 | 0.56 |
| *rpsQ* | P73311 | Small ribosomal subunit protein uS17 | 0.03 | -0.06 | -0.29 | -0.26 |
| *ychF* | P73886 | Ribosome-binding ATPase YchF | 0.28 | -0.29 | 0.21 | 0.41 |
| *rpsG* | P74229 | Small ribosomal subunit protein uS7 | -0.23 | -0.54 | 0.12 | -0.25 |
| *pheS* | Q55187 | Phenylalanine--tRNA ligase alpha subunit | -0.56 | -0.07 | 0.42 | 0.07 |
| *prfC* | P73473 | Peptide chain release factor 3 | 0.56 | 0.27 | 0.37 | 1.80 |
| *obg* | P72931 | GTPase Obg | 0.54 | 0.26 | -0.42 | -0.67 |
| *prfA* | P74707 | Peptide chain release factor 1 | -0.18 | 0.20 | -0.03 | 1.31 |
| *rpmA* | P74267 | Large ribosomal subunit protein bL27 | -0.30 | -0.35 | 0.42 | 0.38 |
| *lepA* | P74751 | Elongation factor 4 | -0.18 | -0.13 | -0.53 | -0.75 |
| *rplO* | P73303 | Large ribosomal subunit protein uL15 | -0.38 | -0.47 | -0.13 | -0.27 |
| *glyQ* | Q55716 | Glycine--tRNA ligase alpha subunit | -0.51 | -1.05 | -0.26 | -0.13 |
| *fusA* | P28371 | Elongation factor G 1 | -0.08 | -0.15 | -0.05 | 0.37 |
| *bipA* | P72749 | Large ribosomal subunit assembly factor BipA | -0.38 | -0.46 | -0.27 | 0.04 |
| *gltX* | Q55778 | Glutamate--tRNA ligase | -0.28 | -0.57 | 0.12 | -0.11 |
| *cysS* | P74330 | Cysteine--tRNA ligase | 0.09 | 0.51 | -0.14 | -0.26 |
| *rpsT* | P73336 | Small ribosomal subunit protein bS20 | 0.44 | -0.31 | 0.16 | 0.89 |
| *rplD* | P73319 | Large ribosomal subunit protein uL4 | -0.25 | -0.53 | 0.39 | 0.41 |
| *rplA* | P36236 | Large ribosomal subunit protein uL1 | 0.21 | 0.65 | -0.16 | -0.43 |
| *rplN* | P73310 | Large ribosomal subunit protein uL14 | -0.42 | 0.20 | 0.01 | -0.20 |
| *infA* | P73301 | Translation initiation factor IF-1 | -0.30 | -0.75 | 0.35 | 1.16 |
| *rplI* | P42352 | Large ribosomal subunit protein bL9 | -0.15 | -0.83 | -0.29 | -0.34 |
| *hpf* | P74518 | Ribosome hibernation promotion factor | -0.33 | -1.38 | -0.09 | 0.14 |
| *efp* | Q55119 | Elongation factor P | 0.35 | 0.89 | 0.40 | 0.55 |
| *rpsR* | P48946 | Small ribosomal subunit protein bS18 | 0.05 | 1.02 | 0.18 | -0.04 |
| *infB* | P72689 | Translation initiation factor IF-2 | 0.24 | 0.30 | -0.04 | 0.05 |
| *rsgA* | P52640 | Small ribosomal subunit biogenesis GTPase RsgA | 0.07 | -0.37 | | |
| *tsf* | P74070 | Elongation factor Ts | 0.13 | 0.04 | 0.07 | -0.11 |
| *tuf* | P74227 | Elongation factor Tu | -0.32 | -0.64 | 0.11 | 0.22 |
| *proS* | P73942 | Proline--tRNA ligase | -0.13 | -1.31 | 0.32 | -0.01 |
| *aspS* | P73851 | Aspartate--tRNA(Asp/Asn) ligase | -0.35 | -0.67 | 0.11 | -0.58 |
| *fusB* | P74228 | Elongation factor G 2 | 0.34 | 0.53 | 0.02 | -0.30 |
| *valS* | Q55522 | Valine--tRNA ligase | | | | |
| *hisS* | Q55653 | Histidine--tRNA ligase | 0.26 | 0.01 | 0.05 | -0.86 |
| *pheT* | P74296 | Phenylalanine--tRNA ligase beta subunit | 0.03 | 0.46 | 0.31 | 0.12 |
| *serS* | P73201 | Serine--tRNA ligase | -0.07 | -0.01 | -0.06 | -0.29 |
| **Chlorophyll / Tetrapyrrole Biosynthesis (n=10)** | | | | | | |
| *chlL* | P28373 | Light-independent protochlorophyllide reductase subunit L | -2.42 | -3.01 | -0.38 | -5.14 |
| *chlN* | P28372 | Light-independent protochlorophyllide reductase subunit N | -0.97 | -3.26 | -0.56 | -0.55 |
| *cobA* | P73874 | Cob(I)alamin adenosyltransferase | 0.07 | -0.93 | -0.54 | -0.60 |
| *hemJ* | P72793 | Protoporphyrinogen IX oxidase | 0.42 | -0.02 | -0.32 | -0.91 |
| *por* | Q59987 | Light-dependent protochlorophyllide reductase (LPOR) | -0.29 | -0.59 | -0.07 | -0.15 |
| *hemF* | P72848 | Oxygen-dependent coproporphyrinogen-III oxidase | -0.01 | -0.68 | -0.59 | -1.07 |
| *hemE* | P54224 | Uroporphyrinogen decarboxylase | -0.26 | -1.04 | -0.17 | -0.09 |
| *acsF1* | P72584 | Magnesium-protoporphyrin IX monomethyl ester cyclase 1 | -0.54 | -0.61 | 0.16 | -0.25 |
| *chlB* | Q55607 | Light-independent protochlorophyllide reductase subunit B | -0.50 | -0.50 | -0.25 | -1.17 |
| *cobA* | Q55749 | Uroporphyrinogen-III C-methyltransferase | | | | |

**Table S2** Biosynthetic routes and host-independent costs of the 29 products and the 3-PG reference in the *Synechocystis* sp. PCC 6803 reconstruction iRH783 [4], without the ATP-dependent bicarbonate transporter BCT1. Routes start from glyceraldehyde-3-phosphate (G3P) and match the demand reactions used for the costs in Table 1, with enzymes in parentheses; products are grouped and ordered by branch node as in Table 1. Costs were obtained with a product demand reaction fixed at 1 mmol $gDW^{-1}$ $h^{-1}$ without biomass formation, minimising photon uptake, and are therefore independent of the strain background. The costs are given per mol product C ($H_2$: per mol $H_2$). The photon cost is a single value, since photon uptake is the minimised objective. NADPH formed by FNR is given as minimum-maximum across alternative optima (flux variability analysis at 100% of the photon optimum), because reduced ferredoxin can substitute for NADPH in several reactions. ATP, net and gross reductant, ATP : net reductant ration and the ferredoxin-supplied share are given in Table 1; costs of D-lactate, ethanol, laurate and 3-hydroxypropionate with BCT1 permitted are given in Supplementary Table S3. –, not applicable. Abbreviations: ACP, acyl carrier protein; ADP, adenosine diphosphate; DHAP, dihydroxyacetone phosphate; DMAPP, dimethylallyl diphosphate; EFE, ethylene-forming enzyme; F6P, fructose-6-phosphate; FNR, ferredoxin-$NADP^+$ reductase; FPP, farnesyl diphosphate; G1P, glucose-1-phosphate; GABA, γ-aminobutyric acid; gDW, gram dry weight; GG, glucosylglycerol; Glu, glutamate; GPP, geranyl diphosphate; 3-HP, 3-hydroxypropionate; L-Arg, L-arginine; L-Asp, L-aspartate; MEP, methylerythritol phosphate; OAA, oxaloacetate; PEP, phosphoenolpyruvate; 3-PG, 3-phosphoglycerate; Phe, phenylalanine; PHB, polyhydroxybutyrate; PSI, photosystem I; SSA, succinic semialdehyde; Tyr, tyrosine; UDP, uridine diphosphate; 2-OG, 2-oxoglutarate.

| | | | Cost of synthesis (host-independent) | |
| --- | --- | --- | --- | --- |
| **Product** | **Biosynthetic route from G3P (enzymes)** | **Product fate** | **Photon cost** (mol photons mol $C^{-1}$) | **NADPH via FNR (min–max)** (mol mol $C^{-1}$) |
| *No production (reference)* | – | – | – | – |
| *Reference metabolites (storage product and common precursor)* | | | | |
| Glycogen | G3P → F6P → G1P → ADP-glucose → glycogen (GlgC/GlgA) | Intracellular | 8.5 | 2.0–2.3 |
| 3-Phospho-D-glycerate (3-PG) | Calvin–Benson cycle intermediate; common precursor of all listed products | – | 7.4 | 1.7–2.0 |
| *Triose-phosphate-derived products* | | | | |
| Glycerol | G3P ⇌ DHAP → glycerol-3-P → glycerol (Gpd/Gpp) | Excreted | 9.3 | 2.0–2.3 |
| 1,2-Propanediol | G3P ⇌ DHAP → methylglyoxal → acetol → 1,2-propanediol | Excreted | 10.7 | 1.6–2.7 |
| *Hexose-phosphate-derived products* | | | | |
| Sucrose | G3P → F6P + UDP-glucose → sucrose-6-P → sucrose (SpsA/Spp) | Intracellular/excreted | 8.5 | 2.0–2.3 |
| Glucosylglycerol | G3P → … → ADP-glucose + glycerol-3-P → GG (GgpS/GgpP) | Intracellular/excreted | 8.8 | 2.1–2.3 |
| *Shikimate-derived products* | | | | |
| p-Coumaric acid | G3P + PEP → … → chorismate → Tyr → p-coumaric acid (TAL) | Excreted | 9.1 | 2.1–2.4 |
| 2-Phenylethanol | G3P + PEP → … → Phe → phenylpyruvate → 2-phenylethanol | Excreted | 10.5 | 2.5–2.7 |
| *Pyruvate-derived products* | | | | |
| Pyruvate | G3P → 3-PG → PEP → pyruvate | Intracellular/excreted | 7.0 | 1.7–1.8 |
| D-Lactate | G3P → 3-PG → PEP → pyruvate → D-lactate (LdhD) | Excreted | 8.1 | 1.8–2.0 |
| Ethanol | G3P → … → pyruvate → acetaldehyde → ethanol (PDC/ADH) | Excreted | 12.0 | 1.6–3.5 |
| Isobutanol | G3P → … → 2-ketoisovalerate → isobutyraldehyde → isobutanol | Excreted | 12.0 | 2.6–3.0 |
| 3-Methyl-1-butanol | G3P → … → 2-ketoisocaproate → 3-methyl-1-butanol (Kivd/Adh) | Excreted | 12.2 | 3.0–3.1 |
| *Acetyl-CoA-derived products* | | | | |
| Free fatty acid C12 (laurate) | G3P → pyruvate → acetyl-CoA (×6) → lauroyl-ACP (thioesterase) | Intracellular/excreted | 11.4 | 2.6–3.1 |
| Alkane C15 (pentadecane) | G3P → … → acyl-ACP → fatty aldehyde → alkane (AAR/ADO) | Intracellular | 12.9 | 2.8–3.7 |
| Fatty alcohol C16 (hexadecanol) | G3P → … → acyl-ACP → acyl-CoA → fatty alcohol (Far) | Intracellular | 12.0 | 2.6–3.4 |
| Polyhydroxybutyrate (PHB) | G3P → … → acetyl-CoA → (R)-3-hydroxybutyryl-CoA → PHB (PhaEC) | Intracellular | 9.1 | 2.3 |
| *Malonyl-CoA-derived products* | | | | |
| 3-Hydroxypropionate | G3P → … → acetyl-CoA → malonyl-CoA → 3-HP (Acc/MCR) | Excreted | 8.1 | 1.8–2.3 |
| *TCA-derived products* | | | | |
| Succinate | G3P → PEP → OAA → malate → fumarate → succinate | Intracellular/excreted | 8.6 | 1.8–2.5 |
| Citrate | G3P → PEP → OAA + acetyl-CoA → citrate | | 6.6 | 1.6–1.7 |
| 2-Oxoglutarate | G3P → PEP → OAA + acetyl-CoA → citrate → isocitrate → 2-OG | Intracellular/excreted | 7.4 | 1.6–2.0 |
| Fumarate | G3P → PEP → OAA → malate → fumarate | Intracellular/excreted | 6.2 | 1.6 |
| Malate | G3P → PEP → OAA → malate | Intracellular/excreted | 6.2 | 1.6 |
| *2-OG- and arginine-derived products* | | | | |
| Ethylene | G3P → … → 2-OG + L-Arg → $C_2H_4$ (EFE) | Volatile | 22.0 | 4.6–6.5 |
| Cyanophycin | G3P → … → L-Asp + L-Arg → multi-L-arginyl-poly-L-aspartate (CphA) | Intracellular | 14.8 | 0.2–1.8 |
| *Terpenoid (MEP pathway) products* | | | | |
| Isoprene | G3P + pyruvate → MEP → DMAPP → isoprene (isoprene synthase) | Volatile | 11.2 | 2.4–2.6 |
| Limonene | G3P + pyruvate → MEP → GPP → limonene (limonene synthase) | Volatile | 11.2 | 2.4–2.6 |
| Bisabolene (C15) | G3P + pyruvate → MEP → FPP → bisabolene (bisabolene synthase) | Intracellular/excreted | 11.2 | 2.4–2.6 |
| *Amino-acid-derived products* | | | | |
| GABA | G3P → … → 2-OG → Glu → GABA (GAD) | Intracellular/excreted | 13.0 | 1.8–2.5 |
| *Reductant sink (no carbon demand)* | | | | |
| $H_2$ | PSI → ferredoxin / NADPH → [NiFe]-hydrogenase → $H_2$ | Volatile | 4.0 | −0.3–1.0 |

**Table S3** Host-independent costs of the products whose photon-optimal solution changes when the ATP-dependent bicarbonate transporter BCT1 (BCT1_syn, encoded by cmpABCD) is permitted in addition to the sodium-dependent bicarbonate transporters. Costs were calculated as in Table 1 and Supplementary Table S2 (product demand reaction fixed at 1 mmol $gDW^{-1}$ $h^{-1}$, no biomass formation, photon uptake minimised) and are given per mol product C. Net reductant is given in NAD(P)H equivalents (2 electrons) from net $O_2$ release. All other products have identical solutions with and without BCT1. Abbreviations: gDW, gram dry weight.

| | Photon cost | | ATP | | Net reductant | | ATP : net reductant | |
| --- | --- | --- | --- | --- | --- | --- | --- | --- |
| **Product** | **Without BCT1** | **With BCT1** | **Without BCT1** | **With BCT1** | **Without BCT1** | **With BCT1** | **Without BCT1** | **With BCT1** |
| | (mol photons mol $C^{-1}$) | (mol photons mol $C^{-1}$) | (mol mol $C^{-1}$) | (mol mol $C^{-1}$) | (mol NAD(P)H-eq mol $C^{-1}$) | (mol NAD(P)H-eq mol $C^{-1}$) | (mol $mol^{-1}$) | (mol $mol^{-1}$) |
| D-Lactate | 8.1 | 8.0 | 2.3 | 2.6 | 2.0 | 2.0 | 1.17 | 1.29 |
| Ethanol | 12.0 | 12.0 | 3.0 | 2.8 | 3.0 | 3.0 | 1.00 | 0.92 |
| Free fatty acid C12 (laurate) | 11.4 | 11.3 | 3.4 | 3.5 | 2.8 | 2.8 | 1.21 | 1.24 |
| 3-Hydroxypropionate | 8.1 | 8.0 | 2.3 | 2.6 | 2.0 | 2.0 | 1.17 | 1.29 |

**Table S4** Growth-coupled flux balance simulations of product formation in *Synechocystis* sp. PCC 6803 WT, *ΔglgC* and *Δsps*, without the ATP-dependent bicarbonate transporter BCT1. Absorbed photon uptake was fixed at 26.070 and 24.452 mmol photons $gDW^{-1}$ $h^{-1}$, reproducing the measured *Δsps* growth rates at 200 and 100 µmol photons $m^{-2}$ $s^{-1}$; product formation was fixed at 1 mmol C $gDW^{-1}$ $h^{-1}$ ($H_2$: 1 mmol $gDW^{-1}$ $h^{-1}$) and growth was maximised (Section 2.7). **(A)** ATP and reductant demand of growth without production, per mol fixed C (ATP synthase flux, net $O_2$ release and FNR flux divided by net $CO_2$ uptake). **(B)** Growth penalty (% growth reduction relative to the same strain without production; *ΔglgC* was identical to WT within 0.02 percentage points and shares its column), *Δsps* advantage (WT minus *Δsps* growth penalty, percentage points), photon cost (difference in photon uptake required for the same growth with and without production), carbon partitioning (% of fixed C recovered in the product; Fig. 8C) and ATP per net reductant equivalent (1 NAD(P)H-eq = 2 electrons, from net $O_2$ release; Fig. 8A). Photon costs differ from the host-independent costs (Supplementary Table S2) where growth and product formation share precursors and cofactors. Products are ordered as in Table 1. Glycogen and glucosylglycerol cannot be produced in *ΔglgC*, and sucrose cannot be produced in *Δsps*; for glycogen and glucosylglycerol, the WT = *ΔglgC* columns give WT values. For ethylene, the imposed flux corresponds to approximately 500 µmol $gDW^{-1}$ $h^{-1}$, well above the 30–50 µmol $gDW^{-1}$ $h^{-1}$ measured in the companion study. –, not applicable or not producible in the strain; inf., infeasible at the imposed flux. Abbreviations: FNR, ferredoxin-$NADP^+$ reductase; gDW, gram dry weight; GG, glucosylglycerol; 3-PG, 3-phosphoglycerate.

**A. Growth without production (per mol fixed C)**

| | 200 µmol photons $m^{-2}$ $s^{-1}$ | | | | 100 µmol photons $m^{-2}$ $s^{-1}$ | | | |
|---|---|---|---|---|---|---|---|---|
| **Strain** | **ATP** (mol mol $C^{-1}$) | **Net reductant** (mol NAD(P)H-eq mol $C^{-1}$) | **ATP : net reductant** (mol $mol^{-1}$) | **NADPH via FNR (min–max)** (mol mol $C^{-1}$) | **ATP** (mol mol $C^{-1}$) | **Net reductant** (mol NAD(P)H-eq mol $C^{-1}$) | **ATP : net reductant** (mol $mol^{-1}$) | **NADPH via FNR (min–max)** (mol mol $C^{-1}$) |
| WT | 5.8 | 3.0 | 1.96 | 2.2–3.3 | 5.9 | 3.0 | 1.99 | 2.2–3.3 |
| ΔglgC | 5.8 | 3.0 | 1.91 | 2.2–3.2 | 5.9 | 3.0 | 1.94 | 2.2–3.3 |
| Δsps | 4.6 | 3.0 | 1.55 | 2.2–2.6 | 4.6 | 3.0 | 1.55 | 2.2–2.6 |

**B. Growth-coupled product formation**

| | Growth penalty | | | | | | Photon cost | | | | Carbon partitioning | | | | | | ATP : net reductant | | | | | |
|---|---|---|---|---|---|---|---|---|---|---|---|---|---|---|---|---|---|---|---|---|---|---|
| | 200 µmol photons $m^{-2}$ $s^{-1}$ | | | 100 µmol photons $m^{-2}$ $s^{-1}$ | | | 200 µmol photons $m^{-2}$ $s^{-1}$ | | 100 µmol photons $m^{-2}$ $s^{-1}$ | | 200 µmol photons $m^{-2}$ $s^{-1}$ | | | 100 µmol photons $m^{-2}$ $s^{-1}$ | | | 200 µmol photons $m^{-2}$ $s^{-1}$ | | | 100 µmol photons $m^{-2}$ $s^{-1}$ | | |
| **Product** | **WT = ΔglgC** (%) | **Δsps** (%) | **Δsps advantage** (pp; rel. to WT, ΔglgC) | **WT = ΔglgC** (%) | **Δsps** (%) | **Δsps advantage** (pp; rel. to WT, ΔglgC) | **WT = ΔglgC** (mol mol $C^{-1}$) | **Δsps** (mol mol $C^{-1}$) | **WT = ΔglgC** (mol mol $C^{-1}$) | **Δsps** (mol mol $C^{-1}$) | **WT** (% of fixed C) | **ΔglgC** (% of fixed C) | **Δsps** (% of fixed C) | **WT** (% of fixed C) | **ΔglgC** (% of fixed C) | **Δsps** (% of fixed C) | **WT** (mol $mol^{-1}$) | **ΔglgC** (mol $mol^{-1}$) | **Δsps** (mol $mol^{-1}$) | **WT** (mol $mol^{-1}$) | **ΔglgC** (mol $mol^{-1}$) | **Δsps** (mol $mol^{-1}$) |
| *No production (reference)* | – | – | – | – | – | – | – | – | – | – | – | – | – | – | – | – | 1.96 | 1.91 | 1.55 | 1.99 | 1.94 | 1.55 |
| *Reference metabolites (storage product and common precursor)* | | | | | | | | | | | | | | | | | | | | | | |
| Glycogen | 36.2 | 32.6 | 3.6 | 38.8 | 34.8 | 4.1 | 8.5 | 8.5 | 8.5 | 8.5 | 45.9 | – | 42.0 | 48.8 | – | 44.4 | 1.94 | – | 1.54 | 1.96 | – | 1.53 |
| 3-Phospho-D-glycerate (3-PG) | 31.2 | 28.1 | 3.1 | 33.5 | 30.0 | 3.5 | 7.4 | 7.4 | 7.4 | 7.4 | 44.1 | 44.6 | 40.5 | 46.7 | 47.2 | 42.7 | 1.97 | 1.94 | 1.56 | 2.00 | 1.97 | 1.56 |
| *Triose-phosphate-derived products* | | | | | | | | | | | | | | | | | | | | | | |
| Glycerol | 38.1 | 34.3 | 3.7 | 40.9 | 36.6 | 4.3 | 8.9 | 8.9 | 8.9 | 8.9 | 46.7 | 47.2 | 42.7 | 49.6 | 50.1 | 45.1 | 1.77 | 1.74 | 1.40 | 1.79 | 1.76 | 1.39 |
| 1,2-Propanediol | 39.9 | 36.8 | 3.2 | 42.9 | 39.7 | 3.2 | 9.4 | 9.6 | 9.4 | 9.7 | 47.4 | 48.0 | 43.6 | 50.5 | 51.0 | 46.3 | 1.62 | 1.59 | 1.30 | 1.62 | 1.60 | 1.30 |
| *Hexose-phosphate-derived products* | | | | | | | | | | | | | | | | | | | | | | |
| Sucrose | 35.3 | – | – | 38.0 | – | – | 8.3 | – | 8.3 | – | 45.6 | 46.1 | – | 48.4 | 48.9 | – | 1.90 | 1.87 | – | 1.93 | 1.90 | – |
| Glucosylglycerol | 37.3 | 33.7 | 3.7 | 40.1 | 35.9 | 4.2 | 8.8 | 8.8 | 8.8 | 8.8 | 46.4 | – | 42.4 | 49.3 | – | 44.8 | 1.90 | – | 1.51 | 1.93 | – | 1.50 |
| *Shikimate-derived products* | | | | | | | | | | | | | | | | | | | | | | |
| p-Coumaric acid | 38.6 | 34.8 | 3.8 | 41.4 | 37.1 | 4.3 | 9.1 | 9.1 | 9.1 | 9.1 | 46.9 | 47.4 | 42.8 | 49.8 | 50.4 | 45.3 | 1.95 | 1.92 | 1.54 | 1.97 | 1.95 | 1.54 |
| 2-Phenylethanol | 44.6 | 40.2 | 4.4 | 47.9 | 42.9 | 5.0 | 10.5 | 10.5 | 10.5 | 10.5 | 49.5 | 50.0 | 45.0 | 52.8 | 53.3 | 47.7 | 1.90 | 1.88 | 1.51 | 1.93 | 1.91 | 1.51 |
| *Pyruvate-derived products* | | | | | | | | | | | | | | | | | | | | | | |
| Pyruvate | 29.7 | 26.7 | 2.9 | 31.9 | 28.5 | 3.3 | 7.0 | 7.0 | 7.0 | 7.0 | 43.5 | 44.0 | 40.0 | 46.1 | 46.6 | 42.2 | 1.91 | 1.87 | 1.51 | 1.93 | 1.90 | 1.51 |
| D-Lactate | 33.2 | 29.9 | 3.3 | 35.7 | 31.9 | 3.7 | 7.8 | 7.8 | 7.8 | 7.8 | 44.8 | 45.3 | 41.1 | 47.5 | 48.0 | 43.4 | 1.81 | 1.78 | 1.43 | 1.82 | 1.79 | 1.42 |
| Ethanol | 44.3 | 42.2 | 2.1 | 47.6 | 45.5 | 2.1 | 10.4 | 11.0 | 10.4 | 11.1 | 49.3 | 49.8 | 45.8 | 52.6 | 53.1 | 48.9 | 1.56 | 1.54 | 1.30 | 1.56 | 1.54 | 1.30 |
| Isobutanol | 49.3 | 44.4 | 4.9 | 52.9 | 47.4 | 5.6 | 11.6 | 11.6 | 11.6 | 11.6 | 51.7 | 52.2 | 46.8 | 55.3 | 55.8 | 49.8 | 1.73 | 1.71 | 1.37 | 1.75 | 1.73 | 1.36 |
| 3-Methyl-1-butanol | 51.8 | 46.7 | 5.1 | 55.6 | 49.8 | 5.8 | 12.2 | 12.2 | 12.2 | 12.2 | 52.9 | 53.4 | 47.8 | 56.7 | 57.2 | 50.9 | 1.83 | 1.80 | 1.45 | 1.85 | 1.83 | 1.44 |
| *Acetyl-CoA-derived products* | | | | | | | | | | | | | | | | | | | | | | |
| Free fatty acid C12 (laurate) | 47.2 | 42.5 | 4.6 | 50.7 | 45.4 | 5.3 | 11.1 | 11.1 | 11.1 | 11.1 | 50.7 | 51.2 | 46.0 | 54.1 | 54.6 | 48.8 | 1.77 | 1.74 | 1.40 | 1.78 | 1.76 | 1.39 |
| Alkane C15 (pentadecane) | 52.7 | 47.5 | 5.2 | 56.6 | 50.7 | 6.0 | 12.4 | 12.4 | 12.4 | 12.4 | 53.4 | 53.9 | 48.2 | 57.3 | 57.8 | 51.4 | 1.75 | 1.73 | 1.37 | 1.76 | 1.74 | 1.36 |
| Fatty alcohol C16 (hexadecanol) | 49.3 | 44.4 | 4.9 | 52.9 | 47.4 | 5.6 | 11.6 | 11.6 | 11.6 | 11.6 | 51.7 | 52.2 | 46.8 | 55.3 | 55.8 | 49.8 | 1.73 | 1.71 | 1.37 | 1.75 | 1.73 | 1.36 |
| Polyhydroxybutyrate (PHB) | 38.8 | 35.0 | 3.8 | 41.7 | 37.3 | 4.4 | 9.1 | 9.1 | 9.1 | 9.1 | 47.0 | 47.5 | 42.9 | 50.0 | 50.5 | 45.4 | 1.86 | 1.83 | 1.47 | 1.88 | 1.85 | 1.47 |
| *Malonyl-CoA-derived products* | | | | | | | | | | | | | | | | | | | | | | |
| 3-Hydroxypropionate | 33.2 | 29.9 | 3.3 | 35.7 | 31.9 | 3.7 | 7.8 | 7.8 | 7.8 | 7.8 | 44.8 | 45.3 | 41.1 | 47.5 | 48.0 | 43.4 | 1.81 | 1.78 | 1.43 | 1.82 | 1.79 | 1.42 |
| *TCA-derived products* | | | | | | | | | | | | | | | | | | | | | | |
| Succinate | 36.2 | 32.6 | 3.6 | 38.9 | 34.8 | 4.1 | 8.5 | 8.5 | 8.5 | 8.5 | 46.0 | 46.4 | 42.0 | 48.8 | 49.3 | 44.4 | 2.11 | 2.08 | 1.68 | 2.16 | 2.13 | 1.69 |
| Citrate | 28.1 | 25.3 | 2.8 | 30.1 | 27.0 | 3.2 | 6.6 | 6.6 | 6.6 | 6.6 | 43.0 | 43.5 | 39.6 | 45.5 | 46.0 | 41.6 | 1.96 | 1.92 | 1.55 | 1.99 | 1.96 | 1.55 |
| 2-Oxoglutarate | 31.3 | 28.3 | 3.1 | 33.7 | 30.1 | 3.5 | 7.4 | 7.4 | 7.4 | 7.4 | 44.1 | 44.6 | 40.5 | 46.7 | 47.2 | 42.7 | 2.02 | 1.99 | 1.61 | 2.06 | 2.03 | 1.61 |
| Fumarate | 26.4 | 23.8 | 2.6 | 28.4 | 25.4 | 3.0 | 6.2 | 6.2 | 6.2 | 6.2 | 42.4 | 42.9 | 39.1 | 44.8 | 45.3 | 41.1 | 1.89 | 1.86 | 1.50 | 1.92 | 1.88 | 1.50 |
| Malate | 26.4 | 23.8 | 2.6 | 28.4 | 25.4 | 3.0 | 6.2 | 6.2 | 6.2 | 6.2 | 42.4 | 42.9 | 39.1 | 44.8 | 45.3 | 41.1 | 1.89 | 1.86 | 1.50 | 1.92 | 1.88 | 1.50 |
| *2-OG- and arginine-derived products* | | | | | | | | | | | | | | | | | | | | | | |
| Ethylene | 93.4 | 84.2 | 9.2 | inf. | 89.8 | – | 22.0 | 22.0 | inf. | 22.0 | 89.1 | 89.3 | 75.6 | inf. | inf. | 83.6 | 3.54 | 3.54 | 2.69 | inf. | inf. | 2.81 |
| Cyanophycin | 55.7 | 53.7 | 2.0 | 59.8 | 57.8 | 2.1 | 13.1 | 14.0 | 13.1 | 14.1 | 55.0 | 55.5 | 51.4 | 59.2 | 59.7 | 55.2 | 1.53 | 1.51 | 1.31 | 1.53 | 1.51 | 1.31 |
| *Terpenoid (MEP pathway) products* | | | | | | | | | | | | | | | | | | | | | | |
| Isoprene | 46.7 | 42.1 | 4.6 | 50.1 | 44.8 | 5.3 | 11.0 | 11.0 | 11.0 | 11.0 | 50.4 | 50.9 | 45.8 | 53.9 | 54.4 | 48.6 | 1.77 | 1.75 | 1.40 | 1.79 | 1.77 | 1.39 |
| Limonene | 46.7 | 42.1 | 4.6 | 50.1 | 44.8 | 5.3 | 11.0 | 11.0 | 11.0 | 11.0 | 50.4 | 50.9 | 45.8 | 53.9 | 54.4 | 48.6 | 1.77 | 1.75 | 1.40 | 1.79 | 1.77 | 1.39 |
| Bisabolene (C15) | 46.7 | 42.1 | 4.6 | 50.1 | 44.8 | 5.3 | 11.0 | 11.0 | 11.0 | 11.0 | 50.4 | 50.9 | 45.8 | 53.9 | 54.4 | 48.6 | 1.77 | 1.75 | 1.40 | 1.79 | 1.77 | 1.39 |
| *Amino-acid-derived products* | | | | | | | | | | | | | | | | | | | | | | |
| GABA | 52.9 | 47.7 | 5.2 | 56.8 | 50.9 | 6.0 | 12.4 | 12.4 | 12.4 | 12.4 | 53.5 | 54.0 | 48.3 | 57.4 | 57.9 | 51.5 | 1.71 | 1.69 | 1.35 | 1.72 | 1.70 | 1.34 |
| *Reductant sink (no carbon demand)* | | | | | | | | | | | | | | | | | | | | | | |
| $H_2$ | 10.6 | 9.6 | 1.0 | 11.4 | 10.5 | 0.9 | 2.5 | 2.5 | 2.5 | 2.6 | – | – | – | – | – | – | 1.66 | 1.63 | 1.31 | 1.67 | 1.63 | 1.30 |

### References


1. Platt T, Gallegos CL, Harrison WG. Photoinhibition of photosynthesis in natural assemblages of marine phytoplankton. 1980 [cited 2026 Oct 23];38. https://elischolar.library.yale.edu/journal_of_marine_research/1525. Accessed 23 Oct 2026

2. Tóth SZ, Schansker G, Strasser RJ. A non-invasive assay of the plastoquinone pool redox state based on the OJIP-transient. Photosynth Res. 2007;93:193–203.

3. Zavřel T, Pohland A-C, Pfennig T, Matuszyńska AB, Tóth SZ, Bernát G, et al. Estimating the redox state of the plastoquinone pool in algae and cyanobacteria via OJIP fluorescence: perspectives and limitations. Photosynth Res. 2026;164:6.

4. Höper R, Komkova D, Zavřel T, Steuer R. A quantitative description of light-limited cyanobacterial growth using flux balance analysis. PLoS Comput Biol. 2024;20:e1012280.
